# A fimbria-promoted enlarged vacuolar niche enhances intracellular replication and modulates cell egress of *Yersinia*

**DOI:** 10.64898/2026.12.08.771852

**Authors:** Lara Lüneberg, Clara Sophie Gerdes, Lilo Greune, Joyleen Maryann Fernandes, Lisa Büttner, Ann Kathrin Heroven, Christian Rüter, Paweena Wessel, Petra Dersch

**Author notes:** <u>Corresponding authors:</u> Paweena Wessel, Petra Dersch. Authors contributed equally (Lara Lüneberg, Clara Sophie Gerdes).

## Abstract

Although traditionally considered extracellular pathogens, human-pathogenic *Yersinia* spp. can adopt an intracellular lifestyle, but the underlying mechanisms and their contribution to pathogenesis remain poorly understood. Here, we show that *Yersinia* establishes enlarged, replication-permissive vacuoles in human epithelial cells and macrophages through Psa fimbriae (pH6 antigen) composed of the adhesin PsaA. When displayed on the bacterial surface or delivered via outer membrane vesicles, PsaA promotes vacuolar expansion by restricting ion exchange and increasing intravacuolar osmotic pressure. Beyond establishing this replicative niche, PsaA facilitates subsequent vacuolar escape and efficient cytosolic replication in macrophages. Transcriptional profiling revealed a metabolically active wild-type state characterized by enhanced phosphate/phosphonate uptake and lipid phosphate utilization, accompanied by a more inflammatory macrophage response, while Δ*psaA* bacteria, confined to tight-fitting vacuoles, were nutrient-deprived and stressed in macrophages, eliciting stronger interferon-associated antimicrobial responses. Psa fimbriae further enhance bacterial egress and transfer, as well as uptake by neighboring macrophages. Consistent with a role in dissemination, Δ*psaA* bacteria showed reduced colonization of deeper tissues in mice. Together, our findings identify Psa fimbriae as key determinants of intracellular vacuolar niche expansion, and reveal how fimbriae-dependent vacuolar remodeling links intracellular adaptation and replication to host cell egress and bacterial dissemination.

**Highlights:** • *Yersinia* replicates in enlarged Rab7/LAMP1-positive vacuoles in human cells, regardless of Ysc-T3SS/Yop expression.

• PsaA-containing fimbriae exposed on the bacterial surface or on secreted outer membrane vesicles trigger enlarged vacuole formation.

• Psa fimbriae promote vacuolar escape and bacterial replication in the cytosol of macrophages

• Psa fimbriae modulate cell egress, cell-associated bacterial spreading, and promote dissemination to deeper tissue sites *in vivo*.

## INTRODUCTION

Intracellular bacterial pathogens have evolved diverse strategies to invade host cells and establish specialized niches that support their survival and replication. Many reside within membrane-bound bacteria-containing vacuoles, which protect them from extracellular immune defenses and shield them from cytosolic immune surveillance.^1,2^ To survive and proliferate in this compartment, bacteria actively subvert host cell functions, often through secreted effector proteins.^3,4^ Although mechanisms differ considerably among pathogens, several common principles have emerged. Vacuolar pathogens have been shown to (i) modify vacuolar membrane trafficking and phagosome maturation, e.g., by preventing lysosomal fusion and membrane disruption, regulating vacuolar pH and lipid composition, and modulating nutrient/ion transport, (ii) trigger vacuolar escape into the host cell cytoplasm by damaging the vacuolar membrane, and (iii) hijack host exocytotic pathways to promote dissemination and cell-to-cell spread.^1,2,5–8^

Human pathogenic *Yersinia* species, including the enteric pathogens *Y. pseudotuberculosis* and *Y. enterocolitica* and the plague agent *Y. pestis*, have long been regarded as predominantly extracellular bacteria because they were frequently detected in extracellular microcolonies in infection-associated damaged tissues, e.g., granulomatous lesions.^9,10^ At this stage, the bacteria resist phagocytosis by neutrophils, preventing their elimination after internalization. This occurs mostly through the Ysc-type III secretion system (Ysc-T3SS)-mediated injection of antiphagocytic *Yersinia* outer proteins (Yops).^11^ However, studies over the past two decades also support a facultative intracellular lifestyle in both phagocytic and non-phagocytic cells, suggesting important roles in early infection, intracellular persistence, and modulation of host cell functions.^12,13^ Enteric yersiniae initially cross the intestinal layer predominantly within membrane-bound vacuoles via M cells overlaying the ileal lymphoid tissues (Peyer’s patches).^14–16^ Moreover, all three pathogenic yersiniae can survive and proliferate within macrophages.^17^ Evidence for intracellular *Yersinia* has been obtained from animal models, particularly during the early stages of infection. Intact *Y. pestis* bacteria were detected in phagosomes in alveolar macrophages of infected rhesus monkeys, and *Y. enterocolitica* and *Y. pseudotuberculosis* were found in monocytes and macrophages within Peyer’s patches of rabbits during the first 12 hours of infection.^18–20^ Consistent with this, *in vitro* studies have shown that all three *Yersinia* spp. persist and proliferate within macrophage phagosomes, referred to as *Yersinia*-containing vacuoles (YCV), with *Y. pestis* and *Y. pseudotuberculosis* occupying LC3-positive, non-acidified compartments.^12^

Initial interactions with host cells, which precede the intracellular lifestyle, are mediated by multiple surface adhesins, including fimbrial and non-fimbrial structures, that contribute to host cell and tissue tropism ^21^. These adhesins promote intimate bacterial attachment and can trigger host responses that facilitate internalization into bacteria-containing vacuoles/phagosomes. The major non-fimbrial adhesins of enteric *Yersinia* are invasin, YadA, and Ail.^21–24^ They promote host cell attachment and entry at distinct stages of infection.^25^ Invasin is the primary invasion factor during the early phase of infection; it binds directly to β_1_ integrins on intestinal M cells, promoting translocation across Peyer’s patches.^26^ YadA and Ail exhibit lower intrinsic invasiveness but contribute to adhesion and internalization through interactions with extracellular matrix proteins, including fibronectin and collagen, which bridge bacteria to β_1_ integrins. They support host cell entry, tissue colonization, and dissemination, particularly when invasin expression is reduced.^27–31^

Pathogenic *Yersinia* also produce homopolymeric FGL (long F1-G1 loop) fimbriae composed of the structural subunit PsaA.^32–34^ PsaA promotes cell adhesion to epithelial cells, macrophages, and human fibroblasts,^35–37^ binds lung surfactant,^35^ and interacts with lipid rafts.^38^ Two major host receptors have been identified for *Y. pestis* PsaA, which is identical in sequence to PsaA of *Y. pseudotuberculosis*: (i) β1-3- and β1-4-linked galactose residues in glycosphingolipids, and (ii) phosphatidylcholine (PC) in phospholipids.^35,37,39^ The closely related enteropathogen *Y. enterocolitica* also produces PsaA-related Myf fimbriae, which share approximately 44% sequence identity but lack PC-binding activity,^40,41^ potentially reflecting differences in host cell tropism.

Whether fimbrial adhesins, considered primarily initial loose-attachment factors, actively contribute to the biogenesis of bacteria-containing vacuoles and the establishment of intracellular replicative niches remained unknown. Here, we identify Psa fimbriae as a key virulence determinant that enables pathogenic *Yersinia* to establish a productive intracellular lifestyle. Psa fimbriae promote the formation of spacious, replication-permissive vacuoles, facilitate vacuolar escape and cytosolic replication, and are associated with distinct bacterial metabolic adaptations and adjusted host cell responses. Moreover, Psa fimbriae modulate bacterial egress and cell-to-cell spread, potentially contributing to systemic dissemination, consistent with the reduced colonization of deeper organs by a *psaA* mutant. Together, these findings reveal a previously unknown role for a bacterial fimbrial structure in forming an intracellular vacuolar niche linked to bacterial egress and transfer.

## RESULTS

### *Yersinia* and its outer membrane vesicles trigger formation of large intracellular vacuoles

Although previous studies consistently reported that *Yersinia* resides in vacuolar compartments in epithelial cells and macrophages, survival and replication efficiency in this intracellular niche varied considerably among *Yersinia* strains and is often enhanced when the Ysc-T3SS/Yop system is absent or repressed.^13,17,42^ These findings suggest that bacterial virulence factor expression and the mode of host cell entry appear to influence the intracellular fate of *Yersinia*.

To characterize the initial host-cell interactions underlying the intracellular lifestyle of *Y. pseudotuberculosis*, we infected human epithelial cells (HEp-2) and human macrophages (THP-1) with GFP-expressing wild-type (WT) bacteria grown under conditions known to promote the expression of distinct *Yersinia* adhesion and invasion factors.^30,36,43–45^ To simulate a natural, motility-driven infection, we did not centrifuge the bacteria onto the cells to synchronize the infection, (i) to avoid damaging fragile surface factors important for host cell contacts such as fimbriae and flagella,^37,46,47^ and (ii) to prevent artificial induction of the Ysc-T3SS/Yop system by immediate, intimate cell contact following centrifugation.^48,49^ Bacteria pre-grown at 25°C and shifted to 37°C upon infection were most efficiently internalized by both cell types and localized within membrane-bound compartments (YCVs), which progressively increased in number and size over time (Figures 1A, and S1A,B). Notably, large YCVs were also observed following infection with *Y. enterocolitica* O:8 and O:3 strains, although to a lesser extent (Figure S2A), suggesting that this phenotype is conserved among evolutionarily divergent enteric *Yersinia* spp.

**Figure 1:**
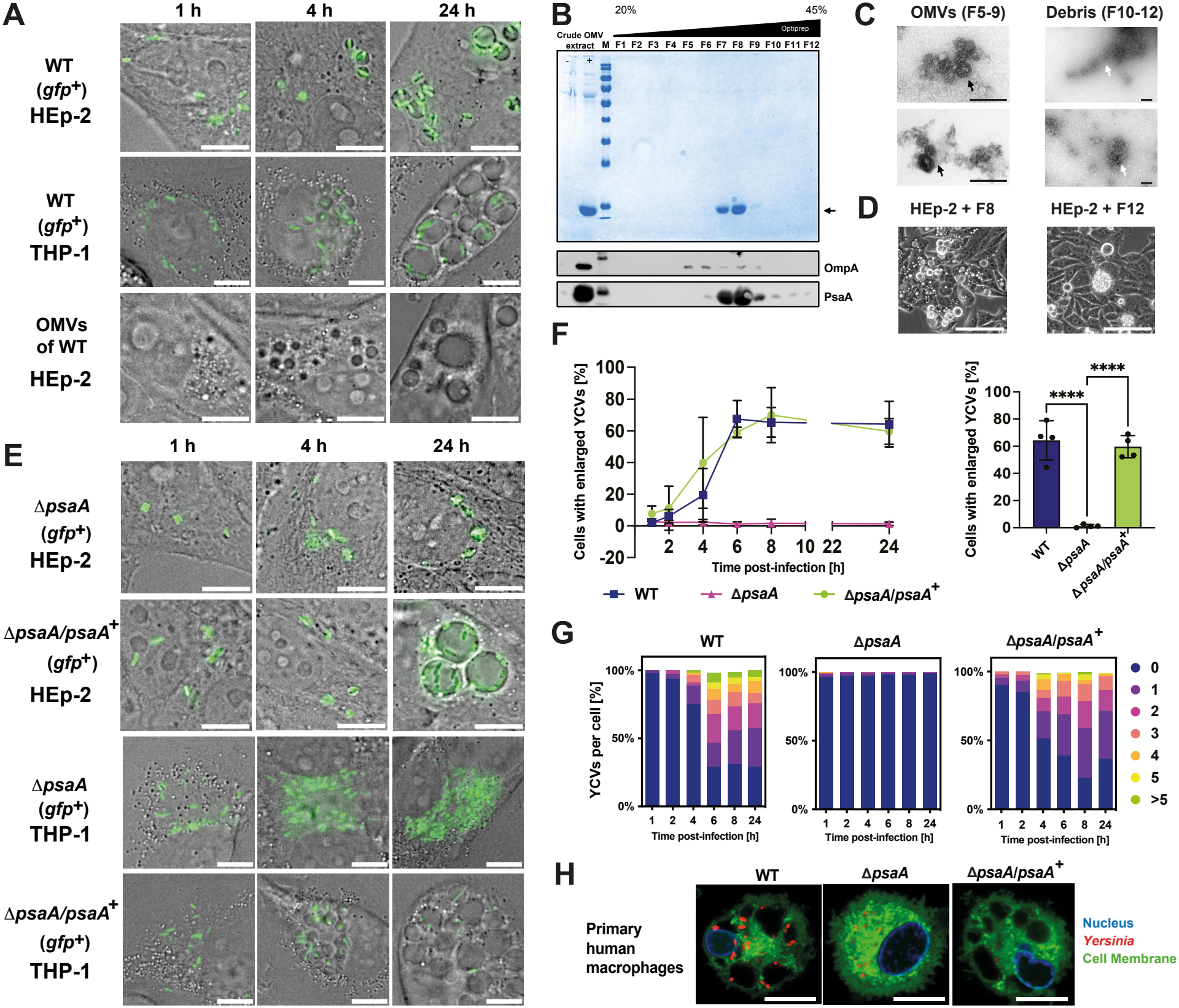
Psa fimbriae-expressing *Yersinia* and PsaA*-*enriched OMVs induce enlarged membrane-bound vacuoles in human epithelial cells and macrophages. (A) Representative epifluorescence images of human epithelial cells (HEp-2) and human macrophages (THP-1) infected with GFP-expressing *Y. pseudotuberculosis* WT or exposed to OMVs of WT from 3 independent experiments. Scale bar: 10 µm. See also Figure S1. (B) Identification of the Psa pilus subunit PsaA as a major component of isolated WT-OMVs (detected by OmpA) in OptiPrep density gradient fractions. The black arrow indicates a 15 kDa protein enriched in WT-OMVs. (C) Representative electron microscopy images of OptiPrep density gradient fractions, showing OMVs (black arrows) and fibrillar aggregates (white arrows). Scale bar: 100 nm. (D) Cytoplasmic vacuolization triggered by PsaA-containing OMVs from WT in fraction 8 (F8) but not from the aggregates in fraction 12 (F12) in human epithelial cells (HEp-2) at 24 h p.i. Scale bar: 100 µm. (E) Representative epifluorescence images of human epithelial cells (HEp-2) and human macrophages (THP-1) infected with GFP-expressing *Y. pseudotuberculosis* Δ*psaA* or Δ*psaA/psaA^+^* from 3 independent experiments. Scale bar: 10 µm. See also Figure S1. (F) Percentage of cells harboring enlarged YCVs in human epithelial cells (HEp-2) infected with WT, Δ*psaA,* or Δ*psaA/psaA^+^* for 24 h. Mean ± SD is shown for 4 biological replicates, with *p*-values determined by One-way ANOVA with Tukey´s multiple comparisons test, p < 0.0001 (****). The percentage of cells with enlarged YCVs at 24 h p.i. is given on the right. (G) Percentage of human epithelial cells (HEp-2) with indicated numbers of enlarged YCVs (0 to >5) at different time points infected with WT, Δ*psaA,* or Δ*psaA/psaA^+^* over 24 h. (H) Primary human macrophages were infected with mCherry-expressing WT, Δ*psaA,* or complemented Δ*psaA/psaA*^+^ bacteria; representative microscopy images were selected from 3 independent biological experiments at 24 h p.i. Nuclei were stained with DAPI (blue), and cell membranes were labeled with CellMask (green). Scale bar: 20 µm. See also Figure S1.

We next investigated whether YCV enlargement depended on *Yersinia* virulence factors known to influence *Yersinia* uptake into host cells.^22,50^ The formation of large YCVs remained unchanged in human epithelial cells infected with mutant strains lacking components (Δ*yopE*, Δ*yopH,* Δ*yscS*), or the entire Ysc-T3SS/Yop virulence machinery (ΔpYV), the CNF_Y_ toxin (Δ*cnfY*), or the adhesins YadA and Ail (Δ*yadA*, Δ*ail*) (Figure S2B,C). Infection with a strain deficient in the primary invasion factor InvA (Δ*invA*) reduced the number of enlarged YCVs formed. However, the Δ*invA* bacteria that successfully entered host cells still induced vacuole enlargement (Figure S2B,C), suggesting that another bacterial component must drive vacuole enlargement and the associated intracellular lifestyle.

Because multiple surface-associated and secreted virulence factors are packaged in outer membrane vesicles (OMVs) of Gram-negative bacteria, including human pathogenic *Yersiniae*,^51–54^ we hypothesized that invading bacteria might simultaneously release OMVs to deliver bacterial components to host cells and promote vacuole biogenesis, even without direct bacterial-host cell contact.^55^ To test this possibility, we isolated naturally released OMVs from WT bacteria and added them to human epithelial cells and macrophages. Notably, purified OMVs alone induced the formation of large membrane-bound vacuoles in both cell types (Figures 1A, S1C, and S3A).

### Identification of Psa fimbriae as the *Yersinia* factor triggering vacuole niche expansion

To identify the factor in the bacterial cell envelope required for vacuole enlargement, we purified *Yersinia* OMVs by density-gradient centrifugation (Figure 1B). Electron microscopy revealed characteristic OMV-like spherical vesicles in fractions 5–9, whereas fractions 10–12 contained only cellular debris (Figure 1C). OMV-containing fractions were further confirmed by immunoblotting for OmpA, a major outer membrane protein (Figure 1B). We tested all fractions for their ability to induce vacuole formation, but only fractions containing the strongly enriched 15 kDa protein induced the vacuolization phenotype (Figure 1D). Mass spectrometry identified this protein as PsaA, a 15 kDa adhesin that constitutes the homopolymeric Psa fimbriae, also known as the pH6 antigen^36,56,57^ (Figure S3B). To assess its contribution to vacuole expansion, we generated a *Y. pseudotuberculosis* Δ*psaA* mutant and a complemented strain (Δ*psaA*/*psaA^+^*). A 15 kDa protein corresponding to PsaA was strongly enriched exclusively in OMVs derived from *psaA*-expressing strains but not from Δ*psaA* bacteria (Figure 1B, and S3C). Consistently, only OMVs from *psaA*-positive strains induced robust vacuolization. Vacuole number and size increased in a time- and concentration-dependent manner, closely resembling the enlargement of YCVs during bacterial infection (Figure S3D, S3E).

In line with these findings, WT and Δ*psaA*/*psaA^+^* bacteria induced the formation of large vacuoles in human epithelial cells and macrophages, whereas the Δ*psaA* mutants did not (Figures 1A, 1E, 1F, and S1A, S1B). Time-course analysis with WT-infected HEp-2 cells revealed multiple small vacuoles within 2 h post-infection (p.i.), initially containing single bacteria. These vacuoles progressively enlarged over the following 24 h, accumulating multiple bacteria without compromising cell morphology or attachment of host cells. Within the first 6 h p.i., the proportion of cells with enlarged vacuoles and the number of vacuoles per cell increased continuously, reaching 60-70% of cells with enlarged vacuoles (Figure 1F). Most cells contained 1-3 enlarged YCVs, although some contained more than five (Figure 1G). A similar phenotype was observed in THP-1 cells, where progressively enlarging vacuoles often occupied almost the entire host-cell cytoplasm (Figures 1A and S1B). In contrast, enlarged YCVs were not detected in Δ*psaA*-infected cells (Figures 1E-G, and S1A, S1B). The Δ*psaA* bacteria remained as single bacteria within tight-fitting vacuoles distributed throughout the host cell cytoplasm. Psa fimbriae-dependent formation of enlarged YCVs was also observed in primary human macrophages isolated from peripheral blood (Figures 1H, and S1D), indicating that this phenotype extends beyond the cell lines examined. However, substantial donor-to-donor variability in YCV numbers and size limited the use of this model for subsequent studies.

In parallel, we monitored Psa fimbriae expression during YCV enlargement using a P*_psaA_-egfp* transcriptional reporter and found *psaA* promoter activation in bacteria within enlarging vacuoles (Figure S1E), supporting a role for Psa fimbriae in remodeling YCV biogenesis.

Cytoplasmic vacuoles can arise from several intracellular compartments, e.g., macropinosomes, endosomal-lysosomal compartments, and the endoplasmic reticulum (ER).^58,59^ To determine the origin of the vacuoles and investigate the mechanism underlying Psa fimbriae-induced YCV expansion, we first performed ultrastructural analysis by thin-section transmission electron microscopy (TEM). Epithelial cells and macrophages infected with the Δ*psaA* mutant contained almost exclusively tight-fitting vacuoles enclosing single bacteria, with double-membrane structures only occasionally observed around the vacuolar membrane at early time points (Figures 2A, and S4A). In contrast, infection with Psa fimbriae-expressing bacteria resulted in the formation of large, single-membrane YCVs in both cell types (Figures 2A, and S4A). This indicated an endo-lysosomal origin of the enlarged Psa fimbriae-triggered YCVs, in which early bacterial phagosomes fuse with endosomes and lysosomes to form single-membrane phagolysosomes.^58,60,61^ In addition to the enlarged vacuoles, we frequently observed intravacuolar membrane structures, tubular membrane invaginations, structures resembling exosomes, and some signs of membrane damage (Figure S4A,B). Notably, intravacuolar bacteria remained closely associated with the vacuolar membrane, with fimbria-like structures, potentially corresponding to Psa fimbriae, connecting the bacterial surface to the membrane (Figure S4B). Moreover, numerous secreted OMVs were observed near the vacuolar membrane (Figure S4C). Importantly, treatment with PsaA-containing OMVs alone also induced the formation of large, single-membrane vacuoles accompanied by similar ultrastructural alterations (Figure S4D). Consistent with this observation, exposure of THP-1 macrophages to DiO-labelled OMVs isolated from the WT strain induced multiple large, green fluorescent vacuoles (Figure S3F), indicating that internalized OMVs associate with the vacuolar membrane.

**Figure 2:**
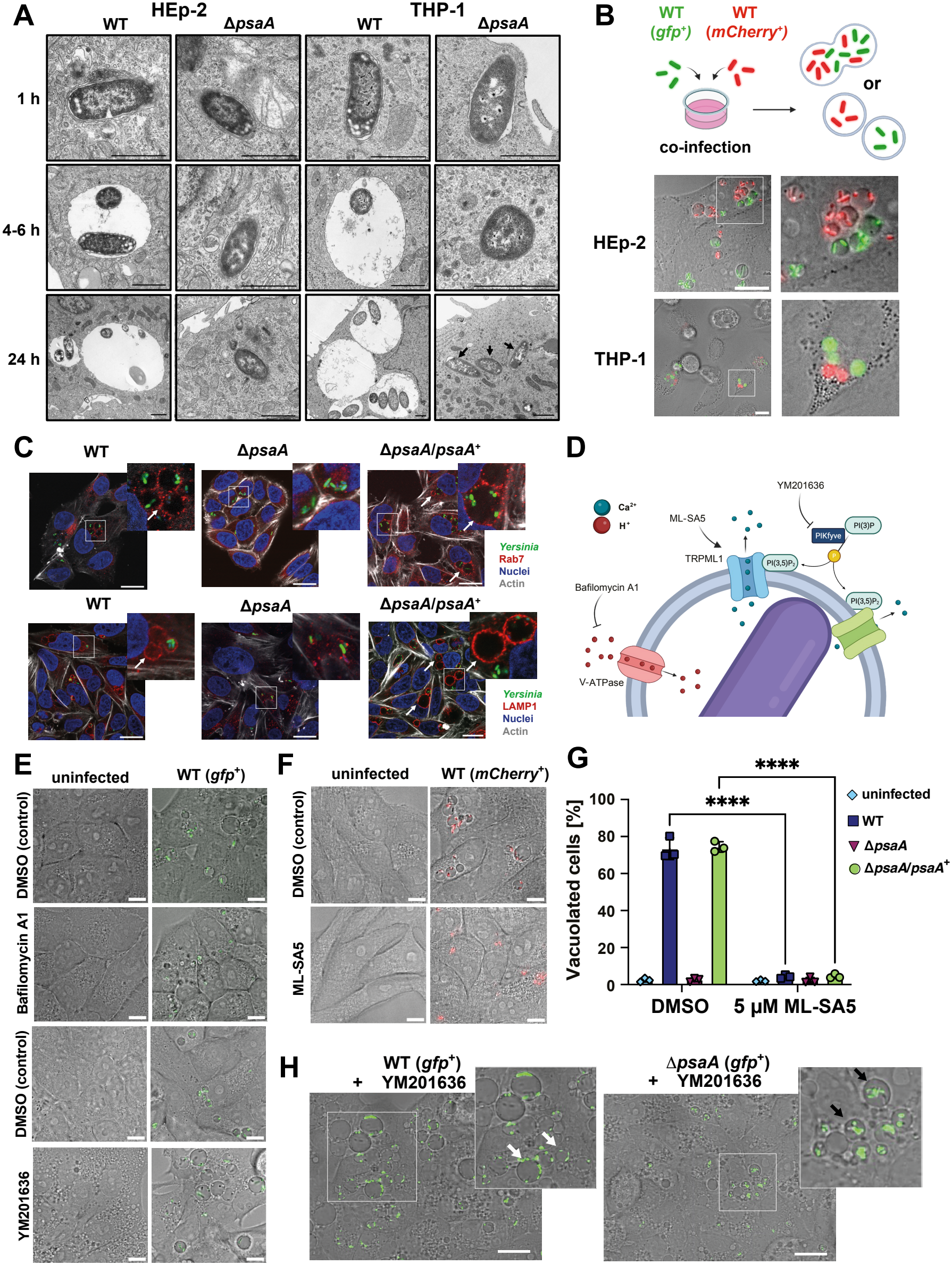
Psa fimbriae-driven formation of enlarged vacuoles is promoted by endolysosomal fusions and ion fluxes. (A) Representative electron microscopy images of human epithelial cells (HEp-2) and human macrophages (THP-1) infected with *Y. pseudotuberculosis* WT, which promotes the formation of single-membrane, enlarged YCVs, or with Δ*psaA,* which remain inside a tight-fitting vacuolar compartment. Black arrows indicate yersiniae. Scale bar: 1 µm. See also Figure S4. (B) Co-infection with GFP- and mCherry-expressing WT for 24 h results in mono-fluorescent vacuoles, and not in mixed-fluorescent vacuoles, indicating that vacuole enlargement is not the result of YCV fusions. The white square indicates the section shown in the enlarged image on the right. Scale bar: 20 µm. (C) Representative images of human epithelial cells (HEp-2) infected with WT, Δ*psaA,* or complemented Δ*psaA/psaA^+^* strain for 24 h from three biological replicates, showing association of Rab7 (red, upper panel) and LAMP1 (red, lower panel) with enlarged YCVs; nuclei (DAPI; blue), actin (TRITC-phalloidin; grey). The white square indicates the section shown in the enlarged image on the right; white arrows indicate association of Rab7 or LAMP1 with the YCV membrane. Scale bar: 20 µm. See also Figures S5 and S6. (D) Illustration of the v-ATPase, the Ca^2+^ channel TRPML-1, and the PIKfyve kinase with its role in PI(3,5)P_2_ formation in the YCV membrane and their activators and inhibitors. (E) Representative images of human epithelial cells (HEp-2) infected with WT (*gfp*^+^) for 24 h in the presence of DMSO (control) or the v-ATPase inhibitor Bafilomycin A1 (upper panel) or the PIKfyve inhibitor YM201636 (lower panel) from 3 independent replicates. Scale bar: 10 µm. See also Figure S7B. (F) Representative images of human epithelial cells (HEp-2) infected with WT (*mCherry*^+^) for 24 h in the presence of DMSO (control) or the Ca^2+^ channel TRPML-1 activator ML-SA5 from 3 independent biological replicates. Scale bar: 10 µm. See also Figure S7D-F. (G) Percentage of vacuolated human epithelial cells (HEp-2) infected with WT (*mCherry*^+^) for 24 h in the presence of the Ca^2+^ channel TRPML-1 activator ML-SA5. Mean ± SD is shown for 3 biological replicates, with *p*-values determined by Two-way ANOVA with Tukey’s multiple comparisons test, p < 0.0001 (****). (H) Representative images of human epithelial cells (HEp-2) infected with WT (*gfp*^+^) and Δ*psaA* (*gfp*^+^) for 24 h in the presence of the PIKfyve inhibitor YM201636 from 3 biological replicates. The white square indicates the section shown in the enlarged image on the right. White arrows indicate vacuolar membrane-bound bacteria, and black arrows indicate freely moving Δ*psaA* bacteria. Scale bar: 20 µm. See also Videos S1A and S1B.

Together, these findings indicate that Psa fimbriae promote the formation of large, single-membrane YCVs with endo-lysosomal characteristics and suggest that, in addition to surface-associated Psa fimbriae, OMV-associated PsaA may interact with the vacuolar membrane and contribute to its expansion.

### Psa fimbriae promote vacuole enlargement through endolysosomal membrane acquisition and osmotic regulation

Psa fimbriae-induced vacuoles are substantially larger than conventional endosomal and lysosomal compartments, raising the question of how the additional membrane material required for their expansion is supplied. Enlarged YCVs frequently form in close proximity, separated only by their surrounding membranes (Figure 2A). This raised the possibility that vacuole enlargement occurs through fusion of bacteria-containing vacuoles, which could also explain the accumulation of multiple bacteria within individual vacuoles. However, co-infection of human HEp-2 epithelial cells and THP-1 macrophages with equal numbers of GFP- and mCherry-expressing *psaA*-positive bacteria did not result in mixed-fluorescence YCVs, even when adjacent vacuoles were in direct contact (Figure 2B). This argues against phagosome-phagosome fusion as a major mechanism driving YCV enlargement.

Alternatively, fusion of small intracellular vesicles, including endosomes and lysosomes, could provide the membrane material required for vacuole expansion. In parallel, proton pumps and ion channels may regulate luminal solute accumulation and osmotic pressure, thereby promoting water influx and vacuole swelling. In this case, the increased bacterial numbers within individual YCVs would primarily reflect intravacuolar replication. To investigate the involvement of endo-lysosomal membrane trafficking in enlarged YCV biogenesis, we examined the recruitment of the late endosomal and lysosomal markers Rab7 and LAMP1.^62–64^ Both proteins colocalized with the membranes of enlarging vacuoles promoted by the *psaA*-positive strains, with recruitment detectable as early as 2 h post-infection (Figures 2C, S5, and S6). In contrast, Rab7 was only occasionally and LAMP1 less clearly detectable on the tight-fitting vacuole membrane surrounding single *psaA*-deficient bacteria (Figures 2C, S5, and S6). These findings support a model in which Psa fimbriae promote YCV enlargement by rapidly recruiting and fusing endosomal and lysosomal compartments.

A central regulator of endo-lysosomal function and vacuole biogenesis is the vacuolar H⁺-ATPase (v-ATPase), which localizes to endosomal, lysosomal, and vacuolar membranes and maintains an acidic luminal environment through proton translocation (Figure 2D). Vacuole acidification can promote the accumulation of osmotically active solutes, e.g., membrane-permeant amino-containing weak bases. They become protonated within acidic compartments and are consequently trapped in the lumen, increasing osmotic pressure, water influx, and vacuole volume.^65^ In line with a contribution of osmotic forces to YCV enlargement, imposing hyperosmotic conditions by the addition of sucrose significantly reduced Psa fimbriae-mediated vacuole expansion (Figure S7A). Moreover, inhibition of v-ATPase activity with Bafilomycin A1 strongly reduced Psa fimbriae-promoted vacuole enlargement (Figure 2E, and S7B). Similarly, addition of Chloroquine (CQ), a lipophilic weak base that accumulates in acidic intracellular compartments and raises their luminal pH, reduced vacuolization induced by PsaA-containing OMVs (Figure S7C). Together, these results indicate that endolysosomal ion fluxes are important for Psa fimbriae-mediated vacuole enlargement.

Next, we investigated whether Psa fimbriae-induced changes in ion channel activity could increase osmotic pressure and thus the vacuole volume in YCVs. In particular, we focused on members of the transient receptor potential mucolipin (TRPML/MCOLN) channel family, which mediate Ca²⁺ release from late endosomes and lysosomes and thereby regulate endolysosomal membrane trafficking (Figure 2D).^66^ Treatment with ML-SA5, an agonist that promotes the open conformation of TRPML channels, particularly TRPML1, which is present in late endosomes and lysosomes,^67^ significantly reduced Psa fimbriae-mediated vacuole enlargement in HEp-2 cells in a concentration-dependent manner (Figures 2F, 2G, and S7D, S7E). Consistent with this observation, WT-OMV-triggered vacuolization was abolished in the presence of ML-SA5 (Figure S7F). These results suggest that TRPML channel activity counteracts Psa fimbriae-induced vacuole enlargement.

TRPML1 is directly activated by phosphatidylinositol 3,5-bisphosphate [PI(3,5)P_2_], which binds directly to the channel and promotes channel opening and Ca²⁺ release from late endosomes and lysosomes. PI(3,5)P₂ is generated from PI(3)P by the lipid kinase PIKfyve/Fab1 (Figure 2D).^68^ We therefore used the PIKfyve inhibitor YM201636 to investigate whether reducing PI(3,5)P₂-dependent TRPML1 activation would promote YCV enlargement. Inhibition of PIKfyve further increased the size of vacuoles containing *psa*A-positive *Yersinia* (Figure 2E). Notably, it also induced enlarged vacuoles around Δ*psaA* bacteria (Figure 2H), indicating that interference with PIKfyve-dependent endolysosomal regulation can partially bypass the requirement for Psa fimbriae in vacuole enlargement. Live-cell imaging further revealed a striking difference in the spatial organization and mobility of *psaA*-positive and Δ*psaA* bacteria within YCVs. The *psaA*-positive bacteria were associated with the vacuolar membrane and remained largely immobile in human epithelial cells, whereas Δ*psaA* bacteria were often distributed within the vacuolar lumen and moved freely within the vacuole (Figure 2H; Videos S1A, and S1B). This indicated that *Yersinia* association with the vacuolar membrane is mediated solely by PsaA.

### The presence of Psa fimbriae enhances bacterial replication in YCVs

As other intracellular pathogens (e.g., *Brucella, Coxiella*) establish spacious vacuolar compartments to support intracellular survival and proliferation,^69–73^ we investigated whether Psa fimbriae-mediated YCV enlargement also enhances intracellular survival and replication of *Yersinia*. To directly compare bacterial fitness within the same host cells, we co-infected HEp-2 epithelial cells with equal numbers of GFP- and mCherry-expressing WT and Δ*psaA* bacteria, including the reciprocal fluorescent protein-expressing combinations. At 1 h p.i., both strains were present within the cells at comparable numbers. However, by 24 h p.i., WT bacteria consistently outnumbered the Δ*psaA* mutant, irrespective of the expressed fluorescent proteins (61–66% versus 34–39%, respectively; Figure 3A). These data suggest that Psa fimbriae confer a competitive advantage during intracellular infection, likely by enhancing bacterial survival and/or increased proliferation within host cells.

**Figure 3:**
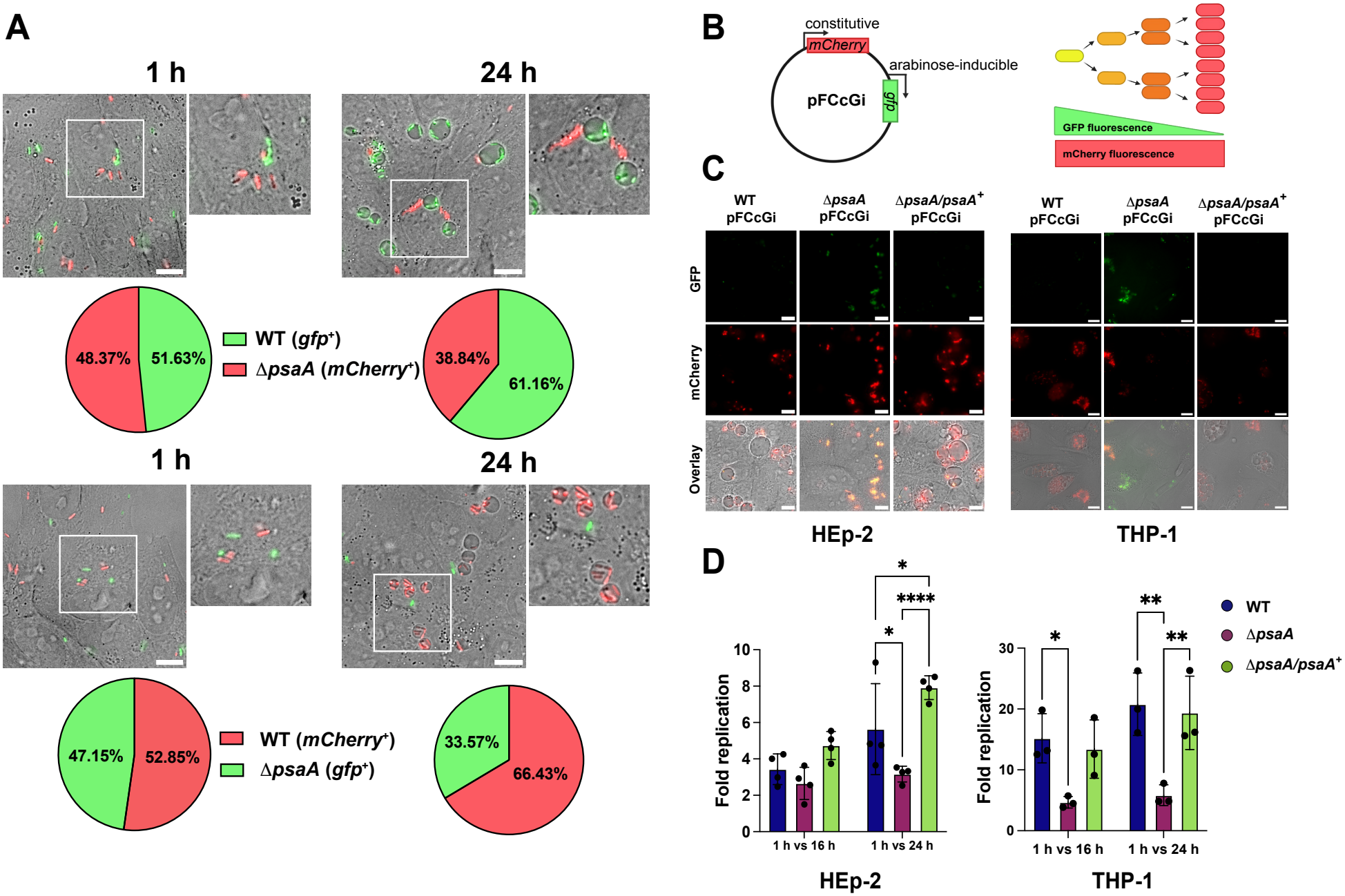
Psa fimbriae facilitate replication within enlarged YCVs. (A) Representative epifluorescence images of human epithelial cells (HEp-2) co-infected with an equal amount of WT (*gfp^+^*) and Δ*psaA* (*mCherry^+^*) (upper panel) or WT (*mCherry^+^*) and Δ*psaA* (*gfp^+^*) (lower panel) from 3 independent biological replicates. The mean percentage of individual strains after 1 h and 24 h p.i. is shown as pie charts. The white square indicates the section shown in the enlarged image on the right. Scale bar: 10 µm. (B) Schematic representation of the replication reporter plasmid pFCcGi harboring a constitutively expressed *mCherry* gene and a *gfp* gene under the control of an arabinose-inducible promoter (left panel), which allows detection of replicating bacteria by dilution of the GFP fluorescence (right panel). (C) Representative images of human epithelial cells (HEp-2) and human macrophages (THP-1) infected with WT, Δ*psaA*, or complemented Δ*psaA/psaA^+^* bacteria harboring pFCcGi 16 h p.i. from three biological replicates. Red bacteria indicate dilution of GFP fluorescence by replication, whereas green/yellow bacteria indicate no or slow replication. Scale bar: 10 µm (HEp-2), 20 µm (THP-1). (D) Changes in red and green fluorescence of WT, Δ*psaA*, or complemented Δ*psaA/psaA^+^* harboring pFCcGi between 1 and 16 h p.i., and 1 and 24 h p.i. in human epithelial cells (HEp-2) and human macrophages (THP-1) were quantified by flow cytometry. Mean ± SD is shown for at least 3 biological replicates, with *p*-values determined by Two-way ANOVA with Tukey’s multiple comparisons test, p < 0.05 (*), p < 0.01 (**), p < 0.0001 (****).

To assess intracellular replication specifically, we used the dual-fluorescence reporter plasmid pFCcGi, which enables monitoring of intracellular growth and bacterial division.^74^ The reporter constitutively expresses mCherry to identify bacteria and carries an arabinose-inducible P*_ara_*-controlled *gfp* gene, which acts as a division-sensitive dilution marker (Figure 3B). Bacteria were pre-induced with arabinose before infection, resulting in GFP accumulation. After infection without arabinose, the pre-existing GFP pool is continuously diluted with each bacterial division, whereas mCherry expression is maintained. Thus, actively replicating bacteria progressively lose GFP fluorescence, while slowly replicating or non-replicating bacteria retain their GFP signal. Reporter protein fluorescence was quantified by flow cytometry (Figure S8A). *In vitro* growth in cell culture medium resulted in comparable GFP expression in WT, Δ*psaA,* and Δ*psaA*/*psaA*⁺ bacteria, which remained unchanged during the start of the infection (Figure S8B-D). The GFP fluorescence declined more slowly, but similarly in all strains during the early stages of host-cell infection (<6 h p.i., Figure S8C-D). However, at later time points (≥16 h p.i.), both WT and Δ*psaA*/*psaA*⁺ displayed substantially greater GFP dilution than the Δ*psaA* mutant in both HEp-2 epithelial cells and THP-1 macrophages (Figure S8C, and S8D), as confirmed by fluorescence microscopy (Figure 3C). Quantification revealed a 6- to 8-fold increase in *psaA*-positive bacteria over 24 h in epithelial cells, corresponding to an estimated 2-3 replication cycles, compared with an approximately 3-fold increase (1-2 estimated cycles) for the Δ*psaA* mutant (Figure 3D). This difference was more pronounced in THP-1 macrophages, where *psaA*-positive bacteria increased about 20-fold (4-5 replication cycles), whereas the Δ*psaA* mutant showed only a 4- to 5-fold increase (approximately 2 estimated cycles) (Figure 3D).

In sum, this indicates that Psa fimbriae enhance intracellular replication, with a particularly pronounced effect in macrophages, suggesting that Psa fimbriae-mediated enlarged vacuole formation provides a more favorable environment for bacterial survival and proliferation in this type of host cell.

### Psa fimbriae-expressing bacteria promote vacuole escape in macrophages independently of the Ysc-T3SS/Yop machinery

Fluorescence microscopy of WT-infected THP-1 macrophages revealed substantial heterogeneity in the intracellular bacterial population at later infection stages (>12 h post-infection), in contrast to epithelial cells (Figure 4A). A subset of macrophages contained densely filled vacuoles, consistent with extensive intravacuolar replication, whereas others harbored large vacuoles containing fewer bacteria, potentially reflecting reduced replication or bacterial clearance. A third population contained numerous dispersed bacteria in the cytosol, which could be either within tight-fitting vacuoles or apparently free in the cytoplasm. Transmission electron microscopy further revealed vacuolar and cytosolic bacteria within the same macrophage (Figure 4B), suggesting that *Y. pseudotuberculosis* can escape from its vacuolar compartment. To monitor vacuolar escape, we used the dual-fluorescence reporter plasmid p4889, previously established for *Salmonella enterica* to distinguish vacuolar from cytosolic bacteria during intracellular infections (Figure 4C).^75^ Constitutive DsRed expression from the P*_EM7_* promoter visualizes the total bacterial population, whereas sfGFP expression from the P*_uhpT_* promoter is induced by host-derived glucose-6-phosphate (Glu-6-P) and thus specifically identifies bacteria exposed to the host-cell cytosol.

**Figure 4:**
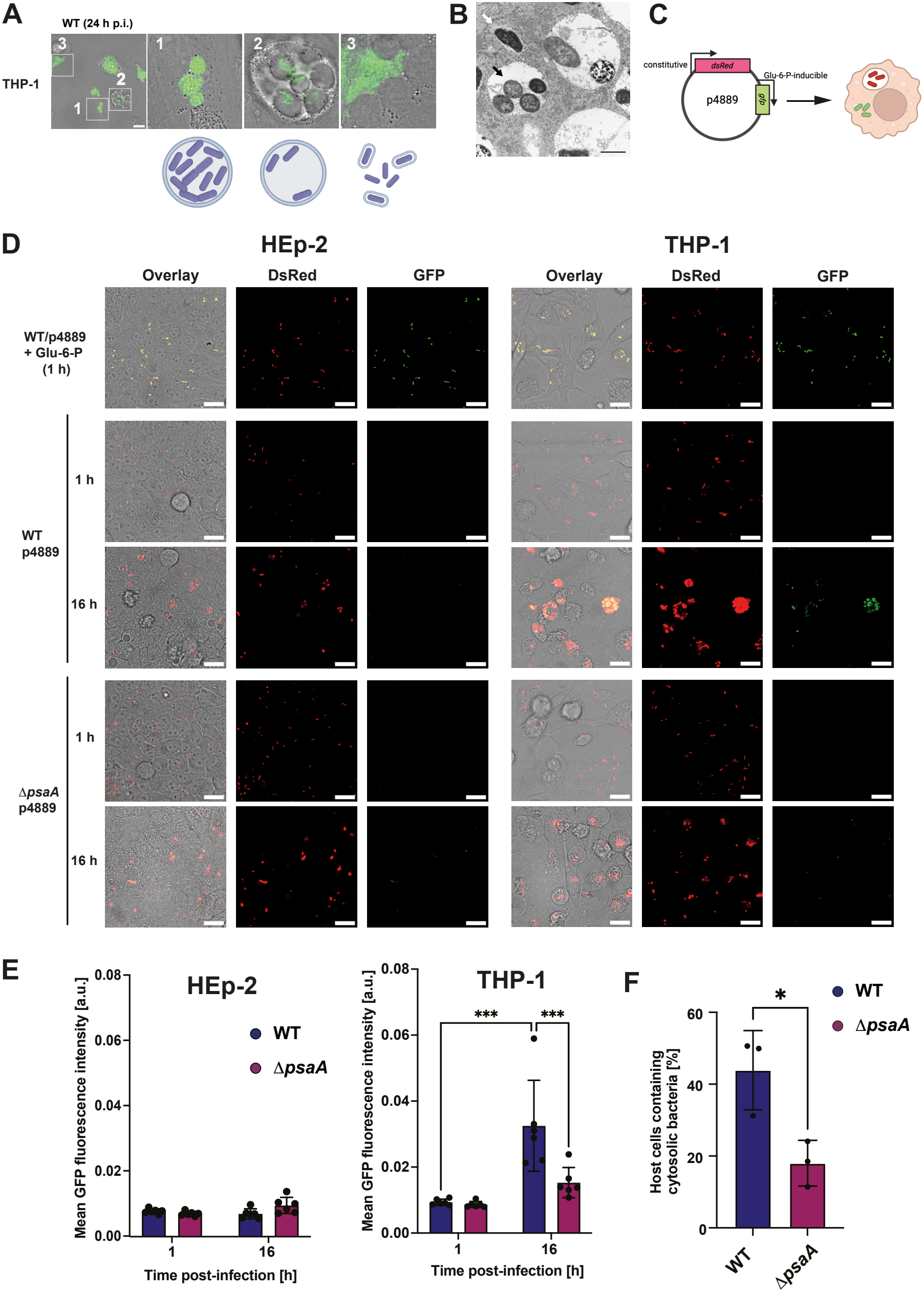
Psa fimbriae promote escape of enlarged YCVs in macrophages. (A) Representative images of human macrophages (THP-1) infected with WT (GFP^+^) for 24 h showing the heterogeneous intracellular lifestyle of *Y. pseudotuberculosis*. The white boxes indicate the enlarged view shown on the right. Scale bar: 20 µm. (B) Transmission electron microscopy of intracellular WT in THP-1-derived macrophages 24 h p.i.; black arrow: bacteria within enlarged vacuoles; white arrow: *Yersinia* free in the cytosol. Scale bar: 1 µm. (C) Schematic representation of the vacuole escape reporter plasmid p4889 with the constitutively expressed *dsRed* gene and the sf*gfp* gene under the control of glucose-6-phosphate (Glu-6-P) P*_uhp_* promoter (left panel), which allows detection of vacuolar bacteria (red) and cytosolic bacteria (green) (right panel). (D) Representative images of human epithelial cells (HEp-2) and human macrophages (THP-1) infected with WT or Δ*psaA* bacteria harboring p4889 after 1 h and 16 h p.i. from 3 independent experiments. Scale bar: 20 µm. (E) Changes in green fluorescence of WT and Δ*psaA*, harboring p4889, between 1 and 16 h p.i. in human epithelial cells (HEp-2) and human macrophages (THP-1) were quantified by image analysis using Cell Profiler^TM^. Mean ± SD is shown for 6 biological replicates, with *p*-values determined by Two-way ANOVA with Fisher’s LSD multiple-comparison test, p < 0.001 (***). (F) Fluorescence of human THP-1-derived macrophages containing sfGFP-positive intracellular, cytosolic WT and Δ*psaA* bacteria 16 h p.i. was quantified by flow cytometry. Mean ± SD is shown for 3 biological replicates, with *p*-values determined by Welch’s t-test; p < 0.05 (*).

Following infection with *psaA*-positive or Δ*psaA* strains carrying p4889, reporter expression was assessed by fluorescence microscopy and flow cytometry. As expected, numerous DsRed-positive/sfGFP-positive bacteria were detected during *in vitro* growth in the presence of 0.4% Glu-6-P, whereas only a few sfGFP-positive bacteria were observed in infected HEp-2 cells, irrespective of Psa fimbriae expression, indicating that most bacteria remained confined within vacuoles (Figure 4D). A strikingly different pattern emerged in THP-1 macrophages. Up to 6 h p.i., macrophages infected with *psaA*-positive strains contained DsRed-positive bacteria predominantly within large vacuoles. However, by 16 h, an increasing fraction of infected macrophages harbored large numbers of sfGFP-positive bacteria in the cytosol (Figure 4D).

In contrast, significantly fewer sfGFP-positive bacteria were detected in macrophages infected with Δ*psaA* bacteria, suggesting that Psa fimbriae facilitate vacuolar escape in these innate immune cells. Quantification of cytosolic sfGFP-positive bacteria using CellProfiler^TM^ (Figure 4E, and S9A) and flow cytometry (Figure 4F, and S9B) confirmed these findings and revealed that approximately 40% of infected macrophages contained cytosol-exposed bacteria at 16 h p.i.

For several intracellular pathogens, a T3SS has been shown to promote vacuolar escape by inducing membrane perforation and vacuolar rupture, either through its secretion needle apparatus or by injecting effectors that manipulate host membrane trafficking.^76–78^ Vacuolar escape can also be facilitated by bacterial toxins.^79^ However, confocal microscopy-based quantification with CellProfiler^TM^ analysis of intracellular sfGFP-positive bacteria revealed that neither deletion of the CNF_Y_ toxin gene (Δ*cnfY*), nor compromised Ysc-T3SS-mediated Yop effector delivery (Δ*yscS*, ΔpYV) detectably impaired vacuolar escape (Figures S9C, S9D). Moreover, a transcriptional *yopE-gfp* fusion was strongly expressed by *Yersinia* residing in large YCVs in HEp-2 cells (Figure S9E), indicating that the Ysc-T3SS/Yop machinery is expressed despite the absence of detectable vacuolar rupture, even at later infection stages. Notably, the *yopE-gfp* is also expressed in Δ*psaA* bacteria residing within tight-fitting vacuoles. Thus, Ysc-T3SS/Yop expression and effector delivery are not necessary or sufficient to drive vacuolar escape, suggesting that additional, yet unidentified, bacterial or host factors contribute to vacuolar membrane disruption. Remarkably, vacuolar and cytosolic bacteria were only rarely observed within the same macrophage (Figure 4B); instead, most infected cells harbored bacteria predominantly in one compartment or the other (Figure 4A). This distribution suggests that vacuolar escape is coordinated at the single-cell level and may depend on host-cell-intrinsic factors rather than solely on bacterial properties.

### Dual RNA-Seq analysis reveals enhanced intracellular fitness of Psa fimbriae-expressing bacteria within macrophages

To define the bacterial and host transcriptional programs associated with intracellular niche establishment and intracellular replication, we performed dual RNA-seq of infected macrophages at 4 and 16 h p.i., capturing early YCV biogenesis and later adaptation associated with rapid intracellular proliferation. Analysis of host and bacterial transcriptomes revealed distinct expression clusters (Figure S10A) and differential transcription profiles (Figures S10B, S10C; Datasets S1, and S2); however, the number of genes showing significant expression changes between WT and Δ*psaA* bacteria, as well as between macrophages infected with either bacterial strain following multiple-testing corrections, was relatively limited (Datasets S3, and S4). Exploratory analyses based on nominal p-values revealed broader transcriptional changes and provided additional support for the biological processes identified based on False Discovery Rate (FDR)*-*adjusted p-value analysis.

Overall, WT and Δ*psaA* bacteria exhibited more pronounced differences at 16 h p.i. than at 4 h p.i. consistent with their increasingly divergent intracellular lifestyles during later stages of the infection. WT bacteria showed higher expression of genes associated with translation, protein quality control, and biogenesis (Figure 5A; Dataset S3). In addition, WT bacteria displayed increased expression of nutrient acquisition systems, particularly the glycerol-3-phosphate transporter (*ugp operon*) and phosphate/phosphonate transporters (*pst* and *phn* operons), together with genes involved in central carbon and energy metabolism (e.g., *gnd, sdhB, acnB*) and lipid utilization and remodeling (e.g., *fadA, fadB*) (Figures 5B; Dataset S1). qRT-PCR of selected bacterial transcripts (e.g., *fadA, fabZ*) confirmed the differential expression (Figure 5C, and S10D). In contrast, Δ*psaA* bacteria showed increased expression of genes involved in alternative carbon source utilization and metabolism (e.g., *fucRD, uxaC*), metal uptake and homeostasis (e.g., *exbD*, *iscR, znuA, fhuAF, bfd*), and stress-response genes (e.g., *phoPQ* (confirmed by qRT-PCRs, Figures 5C, and S10D)*, cpxR, pspA, cspE*) (Figure 5B; Dataset S3).

**Figure 5:**
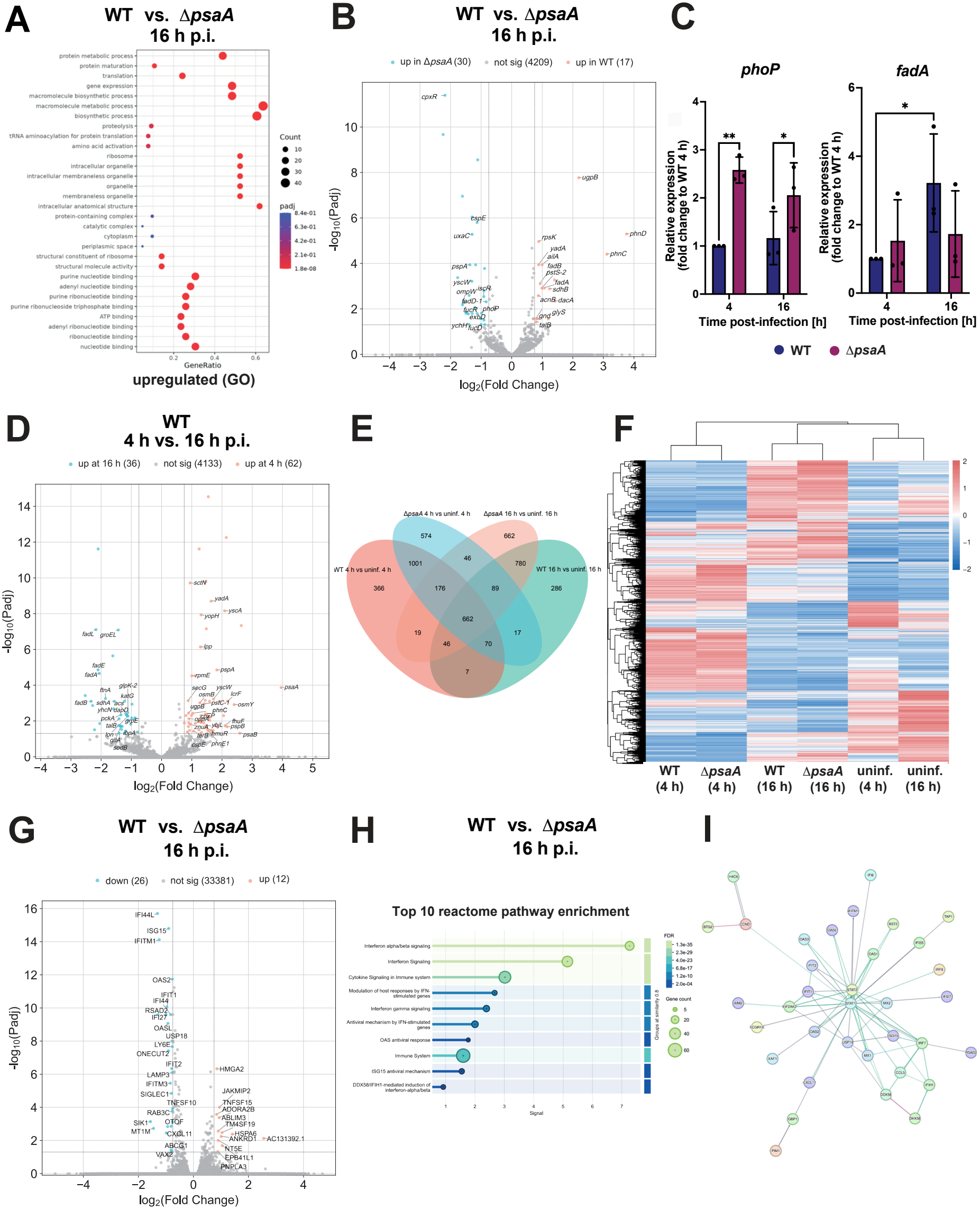
Psa fimbria-dependent reprogramming of bacterial and host transcriptional responses associated with enlarged YCV formation and bacterial egress into the host cytosol. (A) Gene ontology analysis of up-regulated pathways in WT versus Δ*psaA* within human macrophages (THP-1) at 16 h p.i. The y-axis shows enriched GO biological pathways, and the x-axis values are the gene ratios = number of significantly differentially expressed genes associated with each enriched GO term/total number of input DEGs. The color indicates the statistical significance (|*p* adj|), and the dot sizes indicate the number of identified DEGs in the pathway. See also Figure S10. (B) Volcano plot of differentially expressed bacterial genes in WT versus Δ*psaA* within human macrophages (THP-1) 16 h p.i. (dual RNA-seq, n=3 of pooled replicates). Genes with a cut-off of |log_2_FC|>0.75 and p_adj_<0.05 are colored. Genes related to lipid/carbon metabolism, stress response, and virulence are labeled. (C) Relative expression of *Yersinia* genes *phoP* and *fadA,* given as fold-change relative to the WT-infected human macrophages (THP-1) at 4 h p.i. determined by qRT-PCR. Mean ± SD for 3 biological replicates, with *p*-values determined by Two-way ANOVA with Fisher’s LSD multiple-comparison test, p < 0.05 (*), p < 0.01 (**). See also Figure S10E. (D) Volcano plot of differentially expressed bacterial genes in WT 4 h p.i. versus 16 h p.i. within human macrophages (THP-1) (dual RNA-seq, n=3 of pooled replicates). Genes with a cut-off of |log_2_FC|>0.75 and p_adj_<0.05 are colored. Genes related to lipid/carbon metabolism, stress response, and virulence are labeled. (E) Venn diagram illustrating the overlap of differentially expressed genes of the macrophage among the six indicated samples. Shared regions represent genes commonly regulated between samples, and non-overlapping genes indicate sample-specific differentially expressed genes. (F) Heat map showing the relative expression levels of significantly differentially expressed genes of human macrophages (THP-1) across the six indicated samples and their clustering. Gene expression values are represented by a color scale indicating relative expression levels for up- (red) and down- (blue)-regulated genes. (G) Volcano plot of differentially expressed genes of human macrophages (THP-1), infected with WT versus Δ*psaA* at 16 h p.i. (dual RNA-seq, n=3 of pooled replicates). Genes with a cut-off of |log_2_FC|>0.75 and p_adj_<0.05 are colored. Genes related to immune responses and membrane remodeling are labeled. (H) STRING Reactome pathway enrichment analysis of differentially expressed genes between WT and Δ*psaA* within human macrophages (THP-1) at 16 h p.i. The y-axis shows enriched pathways, and the x-axis (signal score) considers enrichment strength and statistical significance. The color scale of dots represents the significance of enrichment after correction for multiple testing (false discovery rate, FDR), and the dot size indicates the number of genes assigned to the respective pathways (I) STRING Network analysis of significantly differentially regulated genes between the WT and the Δ*psaA* mutant at 16 h p.i. is given.

Temporal analysis of WT bacteria further revealed coordinated upregulation of fatty acid uptake and lipid metabolism (e.g., *fadL, fadA, fadB, fadE*), together with *acs, glpK,* and *pckA*, indicating increased utilization of alternative, particularly lipid-derived, carbon sources and changes in TCA cycle and gluconeogenic metabolism (Figure 5D; Dataset S3). Conversely, expression of virulence-associated surface structures, including Psa fimbriae (*psaABC*), the adhesin Ail (*ail)*, and pYV-encoded Ysc-T3SS/Yop components (e.g., *yopH, yscA, sctN*), and the adhesin YadA (*yadA*) were downregulated at 16 h p.i.; for the pYV-encoded components, this likely reflects reduced expression of their major regulator LcrF (Figure 5D; Dataset S3). Δ*psaA* bacteria underwent substantially fewer temporal changes, indicating more limited metabolic adaptation and surface remodeling in response to vacuolar conditions and host immune pressure. Although pYV-associated virulence genes (*lcrF, yscA, yadA*) also decreased, this response was less pronounced in Δ*psaA* bacteria than in WT (Dataset S1).

Together, these data indicate that Psa fimbriae-triggered enlarged YCV formation supports reprogramming of intracellular *Yersinia* to a metabolically active, biosynthetically competent state that supports intracellular proliferation. In their absence, the bacteria remain comparatively metabolically restrained and rely more heavily on nutrient scavenging and broad stress-response pathways, suggesting a more limited adaptation to their intracellular environment.

### Psa fimbriae expression is associated with an attenuation of type I interferon-related responses in macrophages

Comparative transcriptomic analysis of uninfected, WT-, and Δ*psaA-*infected macrophages further revealed that infection itself was the primary driver of transcriptional changes, largely independent of the bacterial genotype or infection time (Figures 5E, 5F, and S10C). Both WT- and Δ*psaA*-infected macrophages exhibited increased expression of genes associated with inflammatory and microbial defense-related responses (e.g., IRF7/9, IFIT1/2/3, MX1/2, ISG15, OAS1/2/3, RSAD2, STAT1/4), NF-_K_B signaling and cytokine production (e.g., IL1A/B, IL6, IL18, IL12B, TNF, NFKB1/2, NFKBIA, RELB) (Dataset S2). These responses were accompanied by increased expression of chemokines (CCL2/3/4/5, CXCL8/10/11) and cell adhesion and migration molecules (e.g., VCAM1, ICAM1, ITGA1, ITGB8), while upregulation of HIF1A and SOD2 suggested metabolic and oxidative stress adaptation. Collectively, these profiles were consistent with an inflammatory, interferon-responsive macrophage state characterized by chemokine-mediated immune cell recruitment and concurrent upregulation of counter-regulatory mechanisms (e.g., SOCS1/3, TNFAIP3, CD40/44/80, and DSUP1/2/5/16) that may limit excessive inflammatory responses.

Despite these pronounced infection-induced changes, no significant differences were detected at 4 h p.i., and relatively few transcripts differed between WT- and Δ*psaA*-infected macrophages at 16 p.i. (Figure S10C, and Dataset S2). The differentially expressed genes primarily fell into the functional category of immune cell signaling. WT infection was associated with a significantly lower expression of type I interferon-responsive genes, including IFI44, IFI44L, IFI27, IFITM1, IFITM3, IFIT2, ISG15, OAS2, and CXCL11 (16 h p.i.) (Figure 5G; Dataset S4). Consistent with this distinction, STRING reactome pathway enrichment and network analysis of significantly differentially expressed genes identified an interferon-dominated interaction network with STAT1 and STAT2 as central nodes (Figure 5H, 5I).

### Psa fimbriae modulate egress of *Yersinia* from host cells, cell-associated bacterial transfer, and dissemination to deeper tissues

The observation that Psa fimbriae-expressing bacteria facilitate vacuolar escape, potentially through vacuolar membrane remodeling and disruption, prompted us to investigate whether Psa fimbriae also contribute to bacterial egress from host cells. We first obtained an indication that Psa fimbriae modulate this process from co-infection experiments with THP-1 macrophages using equal numbers of differently fluorescent WT and Δ*psaA* bacteria (Figure S11A). Although the proportion of WT bacteria initially increased during the first 6 h, the distribution shifted markedly at later time points, with Δ*psaA* bacteria accounting for 70-80% of the intracellular population at 16 and 24 h p.i. (Figure S11A). This shift was independently confirmed by quantification of intracellular CFUs at 2, 16, and 24 h following macrophage lysis and bacterial plating (Figure S11B).

The reduced recovery of intracellular WT bacteria at later time points could result from increased bacterial egress, enhanced host cell detachment, or loss of viability of the infected macrophages. To distinguish between these possibilities, we infected THP-1 macrophages with WT, Δ*psaA*, and Δ*psaA*/*psaA*^+^ bacteria, eliminated extracellular bacteria with gentamicin, and subsequently replaced the antibiotic-containing medium at 2, 16, and 24 h p.i. with medium containing a bacteriostatic concentration of doxycycline (Figure 6A). Quantification of accumulated non-growing bacteria in the supernatant showed that egress of Psa fimbriae-producing strains from adherent THP-1 macrophages was approximately 3-4-fold more efficient than egress of the Δ*psaA* mutant (Figure 6B). Cell viability measurements under these conditions further revealed that approximately 75–80% of macrophages still remained viable at 24 h p.i., irrespective of whether they had been infected with *psaA*-positive or -negative strains (Figure S11C).

**Figure 6:**
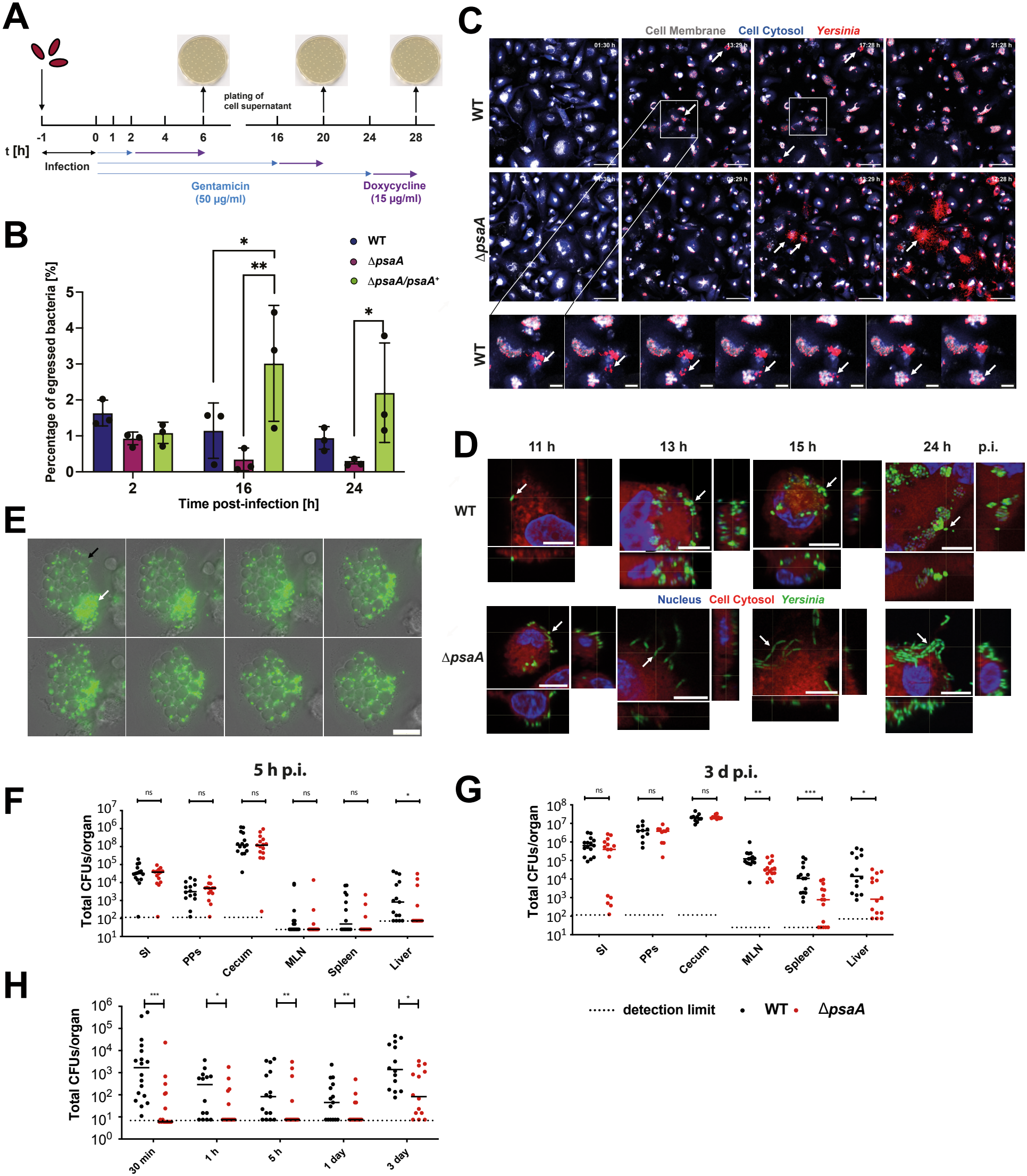
Psa fimbriae modulate egress of *Yersinia* from host cells. (A) Schematic representation of the experimental setup used for the analysis of egressed *Yersinia* at different time points of infection. (B) Percentage of egressed bacteria from human macrophages (THP-1) infected with WT, Δ*psaA*, or complemented Δ*psaA/psaA^+^* bacteria after the indicated time points p.i. Mean ± SD is shown for 3 biological replicates, with *p*-values determined by Two-way ANOVA with Tukey’s multiple comparisons test, p < 0.05 (*), p < 0.01 (**). (C) Upper panel: Representative sequences of images of the egress of WT (*DsRed*^+^) or Δ*psaA* (*DsRed*^+^) monitored from infected human macrophages (THP-1) by live-cell imaging starting 2 h p.i.; CellMask (plasma membrane, grey), CellTrace (cytosol, blue). The white frames highlight a macrophage ingesting another macrophage with surface-bound WT bacteria. Scale bar: 100 µm. See also Videos S2A, S2B. Lower panel: The image sequence illustrates a cell-to-cell spreading event of WT (*DsRed* ^+^) bacteria bound to the macrophage surface after cell egress. It shows an enlarged view of the 13.29 h p.i. time frame shown in the left white frame of the upper panel. Scale bar: 20 µm. See also Video S2A. (D) Representative images with orthogonal views of THP-1 macrophages infected with WT (*gfp*^+^) and Δ*psaA* (*gfp*^+^) bacteria (green) at indicated time points p.i.; DAPI (nucleus, blue), CellTrace (cytosol, red). The white arrows indicate egressed, extracellular bacteria. Scale bar: 20 µm. (E) The image sequence illustrates a THP-1 macrophage with intracellular WT (*gfp*^+^) bacteria within enlarged vacuoles (indicated by a black arrow) ingesting another detached macrophage filled with cytosolic WT bacteria (indicated by a white arrow) between 19-23 h p.i. Scale bar: 20 µm. See also Video S3. (F) Recovery of WT and Δ*psaA* bacteria from small intestine (SI), Peyer’s patches (PPs), cecum, mesenteric lymph nodes (MLNs), spleen, and liver of orally infected BALB/c mice after 5 h p.i. Means are shown for 3 biological replicates with *p*-values determined by the Mann-Whitney test; ns: not significant, p < 0.05 (*). (G) Recovery of WT and Δ*psaA* bacteria from small intestine (SI), Peyer’s patches (PPs), cecum, mesenteric lymph nodes (MLNs), spleen, and liver of orally infected BALB/c mice after 3 d p.i. Means are shown for 3 biological replicates, with *p*-values determined by the Mann-Whitney test; ns: not significant, p < 0.05 (*), p < 0.01 (**), p < 0.001 (***). (H) Recovery of WT and Δ*psaA* bacteria from the liver of orally infected BALB/c mice at the indicated time points p.i. The dots illustrate the number of bacteria of the WT (black) or the Δ*psaA* mutant (red) in one mouse. Means are shown for 3 biological replicates with *p*-values determined by the Mann-Whitney test; ns: not significant, p < 0.05 (*), p < 0.01 (**), p < 0.001 (***).

We next used live-cell imaging to monitor intracellular WT and Δ*psaA* bacteria throughout infection, starting immediately after gentamicin removal at 2 h p.i. Although some macrophages detached from the culture surface during the first hours after infection, regardless of Psa fimbriae presence, they remained intact, as their adherent counterparts, even with substantial numbers of intracellular bacteria (Figure 6C; Videos S2A-D). By approximately 8-10 h p.i. egressed bacteria became apparent while the host cell remained intact. Strikingly, WT bacteria remained associated with the host cell membrane in adherent bacterial aggregates (Figures 6C, 6D, S11D; Videos S2A, 2B). In contrast, egressed Δ*psaA* bacteria rapidly dispersed into the surrounding medium, where they continued to replicate (Figures 6C, 6D, S11D; Videos S2C-E). At later time points (> 20 h p.i.), cytolysis was also observed in both WT- and Δ*psaA*-infected macrophages, possibly due to membrane damage associated with increasing numbers of egressing bacteria and bacteria accumulating at the host cell surface. The egress behavior observed for WT bacteria did not change when the Ysc-T3SS/Yop machinery was compromised or absent (Δ*yscS*, ΔpYV) (Figure S11E). Together, these findings suggest that Psa fimbriae not only support bacterial egress but also facilitate *Yersinia* retention at host-cell surfaces following cell release independent of the Ysc-T3SS/Yop machinery.

Additionally, we frequently observed macrophages containing surface-adherent WT bacteria being engulfed by neighboring macrophages (Figure 6C, 6E; Videos S3A-C). This process was not detectable with Δ*psaA*-infected macrophages. Moreover, individual egressed, surface-adherent WT bacteria were often transferred and ingested by neighboring macrophages (Figure 6C; Videos S3C, S3D).

Collectively, these observations suggest that Psa fimbriae not only contribute to the establishment of an intracellular replicative niche and bacterial egress, but may also facilitate macrophage-mediated cell-to-cell transfer. Such a mechanism could promote bacterial dissemination, e.g., through the transport of infected macrophages. To investigate whether Psa fimbriae contribute to bacterial dissemination *in vivo*, we orally infected mice by bread-feeding^80^ with WT and Δ*psaA* bacteria to compare their ability to colonize gut-associated and deeper tissues. Since previous studies reported *Yersinia* in animal macrophages within 12 h of infection,^18–20^ we included an early time point (5 h p.i.) and a later time point (3 d p.i.). Analysis of bacterial loads in gut-associated tissues (small intestine (SI), Peyer’s patches (PP), cecum) and organs (spleen, liver) revealed that Δ*psaA* bacteria were impaired in secondary organ colonization, whereas colonization of intestinal tissues was comparable to WT (Figure 6F-H). Time-course analysis further showed a reduced recovery of Δ*psaA* bacteria, particularly from the liver, evident as early as 30 min p.i. (Figure 6H). These findings support a role for Psa fimbriae in promoting bacterial dissemination from intestinal tissues to deeper tissue sites, potentially through its effects on intracellular survival and macrophage-associated bacterial transfer.

## Discussion

*Yersinia* spp., originally considered predominantly extracellular pathogens, can survive and replicate within membrane-bound YCVs.^81–83^ However, the mechanisms underlying intracellular niche formation and bacterial adaptation to this lifestyle remain poorly understood. Here, we identify Psa fimbriae as a key determinant of the biogenesis of enlarged YCVs, intracellular replication, vacuolar escape, and spreading (Figure 7). We show that Psa fimbriae promote tight attachment of the bacteria to the vacuolar membrane and document that PsaA-containing OMVs, secreted by bacteria within YCVs, independently induce vacuolization. This suggests that Psa fimbriae-mediated interactions with the vacuolar membrane directly contribute to YCV biogenesis, favoring intracellular replication and subsequent release. Together, this study uncovers a previously unknown function of bacterial fimbriae in intracellular niche formation and bacterial spreading.

**Figure 7:**
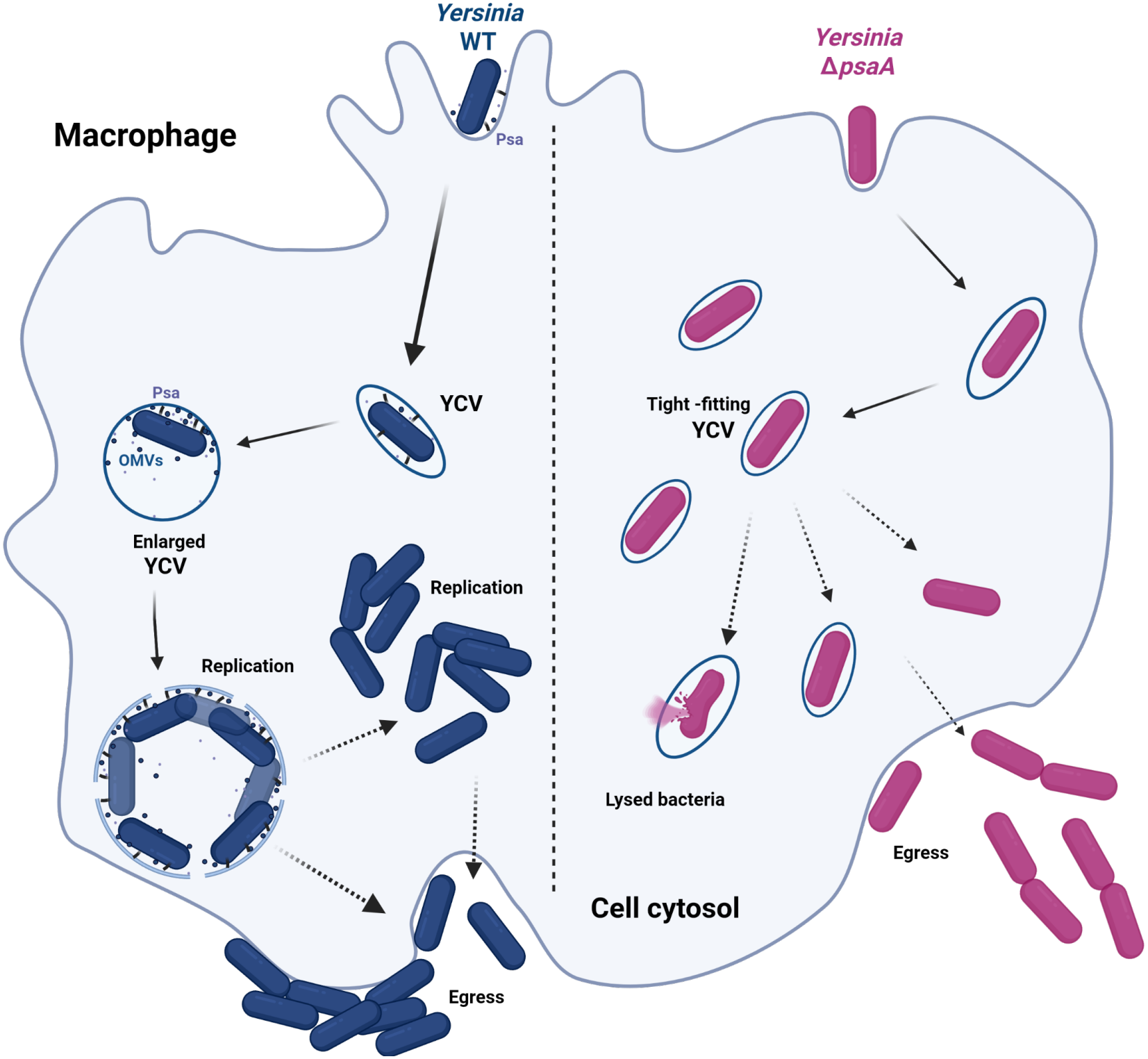
Psa fimbriae promote formation of replication-permissive enlarged YCVs, facilitate vacuolar escape, and modulate egress from macrophages. Schematic representation of the intracellular fate of WT and Δ*psaA* bacteria within human macrophages. Following internalization, both strains reside in tight-fitting vacuoles. Whereas the Δ*psaA* mutant remains confined to these vacuolar compartments, WT induces the formation of spacious vacuoles that support intracellular replication. Subsequently, a subset of WT bacteria escapes the vacuoles in a Psa fimbriae-dependent manner and replicates efficiently in the cytosol. WT bacteria then exit the host cell. They often remain host cell-associated in aggregates and are subsequently taken up by neighboring macrophages. Although the Δ*psaA* mutant also exits macrophages, it does so to a lesser extent and rapidly disperses into the culture medium, where it continues to replicate.

Psa/Myf fimbriae belong to the family of chaperone-usher fimbriae and form homopolymeric surface structures composed of the subunit PsaA.^84^ Consistent with their role as a classical fimbrial adhesin, Psa fimbriae mediate adhesion to epithelial cells, macrophages, and human fibroblasts.^35–37,40^ Host cell binding partners of Psa fimbriae include galactosyl residues in glycosphingolipids and phosphocholine groups in phospholipids, enabling high-avidity interactions with host cell membranes,^35,37,39^ whereas Myf, the homolog of *Y. enterocolitica*,^41,85^ similarly binds carbohydrates but cannot bind phosphatidylcholine.^40^ Psa fimbriae of *Y. pestis* were further found to prevent phagocytosis by macrophages.^86^ Despite these established adhesive properties, a contribution of Psa fimbriae to intracellular pathogenesis was unknown.

Here, we report for the first time a role of Psa fimbriae in driving the biogenesis of spacious, progressively expanding YCVs that favor intracellular bacterial replication. Accordingly, Δ*psaA* bacteria, which predominantly reside in tight-fitting vacuoles, show impaired survival and replication in epithelial cells and macrophages, accompanied by reduced metabolic activity and enhanced stress responses. Consistent with an intracellular function of Psa fimbriae, *Y. pestis* was previously found to express Psa fimbriae within murine macrophages in an acidification-dependent manner.^84^ Strikingly, spacious vacuoles harboring *Y. enterocolitica* and *Y. pestis* in phagocytic cells have been reported and proposed to facilitate bacterial evasion of host clearance,^87–89^ and *Y. pseudotuberculosis* was found in enlarged vacuoles in intestinal epithelial cells, which were expelled from the intestinal layer.^90^ However, the mechanism underlying YCV enlargement, their role in pathogenesis, and the bacterial factors driving this process remained unknown.

Previous studies, however, described the initial formation of YCVs by *Y. pestis* through recruitment of Rab1, Rab4a, and Rab11, which redirect endosomal recycling pathways and prevent phagolysosomal maturation,^91,92^ and the involvement of VAMP3 and VAMP7 in promoting autophagic membrane/LC3 recruitment.^93,94^ Our findings extend these observations by identifying Psa fimbriae as a bacterial surface determinant of vacuolar remodeling. The acquisition of Rab7 and LAMP1 suggests that Psa fimbriae-induced enlarged YCVs originate from the endosomal-lysosomal pathway. Observed persistence of fluorescence from GFP-expressing bacteria inside the large vacuoles indicates that these spacious compartments avoid or delay complete acidification and lysosomal degradation, similar to tight-fitting YCVs.^81,95–97^

Our pharmacological and osmotic perturbation experiments further implicate endolysosomal ion homeostasis in Psa fimbriae-dependent YCV expansion, rather than homotypic vacuolar fusion alone, as described for *Coxiella burnetii* and *Chlamydia trachomatis.*^98^ Inhibition of the v-ATPase, activation of the TRPML1 Ca²⁺ channel, and exposure to hyperosmotic conditions collectively suggest that altered intraluminal ion concentrations and osmotic pressure may drive vacuolar enlargement. Increased ion accumulation could promote water influx and membrane stretching, thereby facilitating YCV expansion. Notably, inhibition of the lipid kinase PIKfyve strongly enhanced this phenotype. PIKfyve generates PI(3,5)P_2_, a key regulator of endolysosomal membrane dynamics, ion homeostasis, and TRPML1-dependent lysosomal Ca²⁺ release.^99–102^ Together, these observations suggest that Psa fimbriae may perturb PI(3,5)P₂-dependent control of endolysosomal ion fluxes, thereby favoring osmotic swelling and vacuolar expansion.

Psa fimbriae could act as a membrane-tethering factor through multivalent interactions with glycosphingolipids and/or phosphatidylcholine, facilitating local membrane rearrangements, vesicle fusion, and vacuolar enlargement. Supporting this assumption, Psa fimbriae were shown to interact with liposomes and cell membranes.^38^ Alternatively, or in addition, they may modulate the activity of nearby ion channels or lipid kinases. The membrane invaginations, tubular extensions, and additional membrane layers observed in Psa fimbriae-induced enlarged YCVs are consistent with extensive membrane remodeling. Host lipid synthesis, lipid droplet-derived lipid pools, and interactions with the endoplasmic reticulum (ER) may provide additional sources of membrane material for vacuolar expansion.^103–105^

Several observations further point to a direct role for Psa fimbriae in YCV membrane remodeling: First, WT bacteria closely associate with the vacuolar membrane, an interaction lost upon *psaA* deletion. Second, PsaA-enriched OMVs are sufficient to induce host cell vacuolization upon uptake and, when fluorescently labeled, allow the visualization of induced vacuoles. OMVs are increasingly recognized as important mediators of bacterial-host communication, carrying virulence-associated factors on their surface and delivering bacterial components, including proteins, RNA, and lipids, into host cells.^55,106,107^ We observed numerous OMVs in close proximity to the vacuolar membrane, or within the adjacent cytoplasm during infection. Thus, PsaA-enriched OMVs may extend PsaA-mediated interactions with the vacuolar membrane well beyond sites of direct bacterial contact. In addition, they could deliver other factors that modulate host lipid metabolism and membrane trafficking, further contributing to YCV remodeling.^98,108^

Notably, a concomitant study also identified Psa fimbriae as the bacterial factor triggering vacuole enlargement using a different *Y. pseudotuberculosis* clinical isolate and a lung epithelial cell model (Barquero-Chavarria *et al.,* submitted to BioRxiv), consistent with our findings. The authors also show that PsaA localizes to the YCV membrane and promotes fusion of endosomal compartments to the YCV. Both our research and theirs support a role for Psa fimbriae in driving vacuole enlargement, potentially through endosomal fusion.

Beyond promoting vacuolar niche formation, Psa fimbriae were found to facilitate the subsequent escape of *Y. pseudotuberculosis* from vacuoles to access the cytosolic compartment of macrophages, where WT bacteria replicate efficiently, whereas the Δ*psaA* mutant remained in tight-fitting YCVs (Figure 7). As with enlarged YCV formation, cytosolic access occurs independently of the Ysc-T3SS translocon and Yop effectors, suggesting a previously unrecognized mechanism of vacuolar escape. Several components may support this process: sustained ion influx and osmotic pressure could increase mechanical stress on the extensively remodeled YCV membrane, while direct interactions of the contacting Psa fimbriae may further destabilize it. Bacterial phospholipases, such as outer membrane-associated PldA/PldB and YplA/YplB, which can be activated by outer membrane perturbations,^109–111^ may also contribute.

The coexistence of vacuolar and cytosolic bacterial populations indicates that *Y. pseudotuberculosis* can establish distinct intracellular lifestyles influenced by Psa fimbriae. Our work reveals three populations (Figure 7): (i) slowly replicating bacteria within enlarged YCVs, (ii) rapidly replicating bacteria in the cytosol, and (iii) non-replicating or persisting bacteria in tight-fitting vacuoles, potentially resembling dormant states described for other intracellular pathogens.^112–114^ Most studies report that *Yersinia* can survive and replicate in YCVs in macrophages^82,115–117^; however, cytosolic *Yersinia* have also been reported.^115,118^ Our findings extend these observations by identifying Psa fimbriae as a bacterial surface determinant that influences the adoption of distinct intracellular lifestyles.

Both vacuolar and cytosolic residence offer benefits but also impose constraints. Vacuolar localization may shield bacteria from cytosolic immune responses and autophagic clearance, but exposes them to nutrient limitation and potentially hostile endolysosomal conditions.^119^ Conversely, access to the cytosol provides a broader nutrient supply but increases exposure to cytosolic innate immune defenses. Thus, occupying both compartments may allow *Yersinia* to balance nutrient limitation, replication, and immune evasion. Consistent with increased intracellular replication, *Yersinia* in Psa fimbriae-promoted enlarged vacuoles displayed a transcriptional profile indicative of a growth-supportive state, with increased expression of genes involved in translation and biosynthetic processes compared to Δ*psaA* bacteria in tight-fitting vacuoles. Enhanced expression of genes for phosphate and phosphonate uptake systems, lipid phosphate utilization, and fatty acid uptake and degradation, along with central carbon metabolism, suggests that WT bacteria have an increased capacity to exploit host-derived lipids.

This may reflect increased access to host lipids, initially derived from vacuolar membranes during niche remodeling or other host sources such as lipid droplets. In this context, direct interactions of Psa fimbriae with the vacuolar membrane could not only facilitate access to host-derived lipids as metabolic substrates, but also compromise vacuolar membrane integrity, promoting membrane damage and subsequent bacterial escape into the cell cytosol. The Δ*psaA* transcriptional profile, however, indicated nutrient limitation and macrophage-associated stress, including enhanced scavenging of alternative carbon sources and metals, and induction of stress-response programs. This is consistent with previous studies identifying nutrient limitation and oxidative stress as major challenges during *Yersinia* infection of macrophages.^120,121^ The PhoPQ two-component system, which senses acidifying phagosomes and bacterial envelope alterations and controls nutrient transport and virulence-associated functions,^116,122–124^ seems relevant, as its expression was increased in intracellular Δ*psaA* bacteria compared with WT.

The corresponding host transcriptional profiles of WT- and Δ*psaA*-infected macrophages indicated an inflammatory and interferon-responsive macrophage state irrespective of Psa fimbriae. Nonetheless, subtle differences in immune cell signaling pathways were identified, predominantly a reduced expression of interferon-responsive genes in WT compared with Δ*psaA* infection, potentially through a shift in STAT1/STAT2-associated signaling. As interferon-induced effectors contribute to cell-autonomous antimicrobial defense,^125^ their reduced expression may favor intracellular bacterial survival. This may be supported by concurrent downregulation of surface-exposed virulence-associated factors (e.g., adhesins and Ysc-T3SS/Yop-associated genes) in WT bacteria, likely to reduce biosynthetic and energy costs and evade cytosolic immune responses.

Our findings further demonstrate that PsaA-expressing *Yersinia* exits host cells more efficiently than the Δ*psaA* mutant. Comparable host-cell viability during WT and Δ*psaA* infection argues against increased macrophage death as the explanation. This is consistent with a previous study reporting that biotype 1A *Y. enterocolitica,* initially located in spacious vacuoles, escapes from macrophages and epithelial cells without causing detectable cytolysis, suggesting escape occurs via a process resembling exocytosis.^88^ Importantly, bacterial fate following egress also differed: WT bacteria remained associated with host cell membranes in aggregates, whereas Δ*psaA* bacteria dispersed into the surrounding medium. We further observed that egressed, surface-associated WT bacteria, as well as macrophages harboring such bacteria, were ingested by neighboring macrophages. This suggests that Psa fimbriae-mediated cell-surface association facilitates bacterial transfer between macrophages and may support dissemination through infected host cells. Consistent with this possibility, our *in vivo* experiments revealed comparable intestinal colonization by WT and Δ*psaA* bacteria but reduced recovery of the mutant from deeper tissue sites, particularly the liver. These findings support a role for Psa fimbriae in dissemination beyond the intestinal compartment, potentially through macrophage-associated bacterial transport.

Together, our results support a model in which Psa fimbriae, beyond their established adhesive function, influence several interconnected steps of intracellular pathogenesis: formation of spacious, replication-permissive YCVs; adaptation to intracellular metabolic conditions; vacuolar escape and host-cell egress. Psa fimbriae on egressed, host cell surface-associated bacteria may also facilitate macrophage-mediated cell-to-cell transfer and dissemination to deeper tissues. This raises the possibility that Psa/Myf fimbriae, found in all human pathogen *Yersinia* species, have evolved from a classical adhesin towards a vacuole membrane-associated factor, shaping the YCV towards an intracellular niche, facilitating persistence, proliferation and spreading during the early stages of the infection, before infection-triggered neutrophil recruitment affords an extracellular antiphagocytic defense strategy mediated by the Ysc-T3SS-Yop machinery.

## RESOURCE AVAILABILITY

### Lead contact

Requests for further information and resources should be directed to and will be fulfilled by the lead contact, Petra Dersch

## Material availability

*Yersinia pseudotuberculosis* wild-type strain YPIII and its derivatives generated in this study are not openly available due to their biosafety requirements and are available from the lead contact upon request. All other materials generated in this study will be shared by the lead contact upon request.

## ACKNOWLEDGMENTS

This research was supported by the University of Münster and the Helmholtz Center for Infection Research, Braunschweig, Germany. This work was also funded by a grant from the Innovative Medical Research, University of Münster, Medical Faculty (IMF Project CH122311) awarded to P.W., and a grant from the German Research Foundation (DFG) in SFB1450 project C07 and SFB1583 (project B03) awarded to P.D.

The authors acknowledge the Genomics Facility of the University of Münster for RNA quality analysis. We are indebted to Michael Hensel (University of Osnabrück) for the gift of p4889. We further thank Katharina Herbst, Franziska Schuster, Rebecca Steinmann, and Marcel Volk for providing plasmids pFS35, pKH40, pRS30, and pMV36 used in this study.

## AUTHORS CONTRIBUTIONS

Conceptualization, P.W. and P.D.; methodology, P.W., C.R., and P.D.; investigations, experiments, data acquisition and analysis, L.L., C.G., P.W., J.F, L.G., AK.H., L.B., and P.D; writing-original draft; P.D.; editing, J.F., L.G., C.R., L.L., C.G., P.W. and P.D.; funding acquisition, P.W. and P.D., supervision, P.W., C.R. and P.D.

## ADDITIONAL RESOURCES

No additional resources.

## DECLARATION OF GENERATIVE AI AND AI-ASSISTED TECHNOLOGIES IN THE WRITING PROCESS

The authors declare that ChatGPT (OpenAI, San Francisco, USA) and Grammarly (Grammarly Inc., San Francisco, USA) were used for language editing to improve text clarity and readability and correct typographical errors. After using these tools, the authors reviewed and edited the content and take full responsibility for the final version.

## RESOURCES AND METHODS

Resources and detailed methods are provided in the Supplemental Information and include the following:

- KEY RESOURCE TABLE
- EXPERIMENTAL MODELS AND STUDY PARTICIPANT DETAILS

- Microbe strains and culture conditions
- Eukaryotic cells and culture conditions
- Animal Models
- METHOD DETAILS

- Strain and plasmid construction
- Host cell infections, intracellular replication, vacuolar escape and cell egress of *Y. pseudotuberculosis*
- OMV preparation, fractionation and proteomic analysis
- Cell extract preparation, gel electrophoresis, and western blotting
- Bright-field, fluorescence, confocal and electron microscopy, live-cell imaging
- RNA preparation, dual RNA sequencing (RNA-seq), qRT-PCR
- Mouse infections
- QUANTIFICATION AND STATISTICAL ANALYSIS
- ADDITIONAL RESOURCES

## SUPPLEMENTAL INFORMATION

Supplemental information is added to the manuscript (Figures S1-11)

### Datasets

#### Dataset S1

Global gene expression changes (DESeq analysis) of the WT and Δ*psaA* bacteria within human macrophages (THP-1) at 4 h and 16 h p.i. Expression changes between WT and Δ*psaA* and expression changes of WT or Δ*psaA* bacteria over time are given as individual sheets; all ORFs are listed.

#### Dataset S2

Global gene expression changes of uninfected THP-1 macrophages and THP-1 macrophages infected with WT and Δ*psaA* mutant strains at 4 h and 16 h p.i. Expression changes between WT- and Δ*psaA*-infected macrophages at 4 h and 16 h p.i., as well as expression changes of WT- and Δ*psaA*-infected macrophages over time, are given as individual sheets; all ORFs are listed.

#### Dataset S3

Global gene expression changes in WT and Δ*psaA* bacteria within human macrophages (THP-1) at 4 h and 16 h p.i., with p-value < 0.5, sorted by log2FC are listed. All genes with P_adj_ < 0.05 and log_2_FC > 0+/- 0.75 are highlighted in dark blue, and those with P-value < 0.05 and log_2_FC > 0.75 are highlighted in light blue.

#### Dataset S4

Global gene expression changes in uninfected and in WT- and Δ*psaA* mutant-infected human macrophages (THP-1) at 4 h and 16 h p.i., with p-value < 0.05, and log_2_FC > +/- 0.75 sorted by log2FC are listed. All human genes with P_adj_<0.05 and log_2_FC > 0.75 are highlighted in dark blue, and those with P-value < 0.05 and log_2_FC > 0.75 are highlighted in light blue.

#### Videos

##### Video S1A

Live-cell imaging of human epithelial cells (HEp-2) infected with WT (*gfp*^+^) for 24 h in the presence of the PIKfyve inhibitor YM201636. Scale bar: 20 µm.

##### Video S1B

Live-cell imaging of human epithelial cells (HEp-2) infected with Δ*psaA* (*gfp*^+^) for 24 h in the presence of the PIKfyve inhibitor YM201636. Scale bar: 20 µm.

##### Video S2A

Live-cell imaging of human macrophages (THP-1) infected with WT (*DsRed*^+^) reveals egress of bacteria that remain associated with the macrophage surface. CellMask (grey), CellTrace (blue), Scale bar: 20 µm.

##### Video S2B

Live-cell imaging of human macrophages (THP-1) infected with WT (*DsRed*^+^) reveals egress of bacteria that remain associated with the macrophage surface. CellMask (grey), CellTrace (blue), Scale bar: 20 µm.

##### Video S2C

Live-cell imaging of human macrophages (THP-1) infected with Δ*psaA* (*DsRed*^+^) reveals egress of bacteria that disperse into the medium. CellMask (grey), CellTrace (blue), Scale bar: 20 µm.

##### Video S2D

Live-cell imaging of human macrophages (THP-1) infected with Δ*psaA* (*DsRed*^+^) reveals egress of bacteria that disperse into the medium. CellMask (grey), CellTrace (blue), Scale bar: 20 µm.

##### Video S2E

Live-cell imaging of human macrophages (THP-1) infected with Δ*psaA* (*DsRed*^+^) reveals egress of bacteria that disperse into the medium. CellMask (grey), CellTrace (blue), Scale bar: 20 µm.

##### Video S3A

Live-cell imaging of human macrophages (THP-1) infected with WT (*gfp*^+^) captures the uptake of an infected detached macrophage filled with cytosolic bacteria by a neighboring macrophage harboring WT bacteria within enlarged vacuoles. Scale bar: 20 µm.

##### Video S3B

Live-cell imaging of human macrophages (THP-1) infected with WT (*mCherry*^+^) captures the uptake of an infected macrophage with surface-associated, egressed bacteria by a neighboring macrophage. Scale bar: 20 µm. CellMask (grey), CellTrace (blue), Scale bar: 20 µm.

##### Video S3C

Live-cell imaging of human macrophages (THP-1) infected with WT (*DsRed*^+^) reveals cell-to-cell spread of bacteria, with egressed bacteria remaining associated with the macrophage surface before transferring to a neighboring macrophage. Subsequently, the macrophage with surface-bound bacteria is ingested by a neighboring macrophage.CellMask (grey), CellTrace (blue), Scale bar: 20 µm.

##### Video S3D

Live-cell imaging of human macrophages (THP-1) infected with WT (*DsRed*^+^) reveals transfer of bacteria that egressed and remained associated with the macrophage surface to a neighboring macrophage. CellMask (grey), CellTrace (blue), Scale bar: 20 µm.

## STAR*METHODS

### KEY RESOURCES TABLE

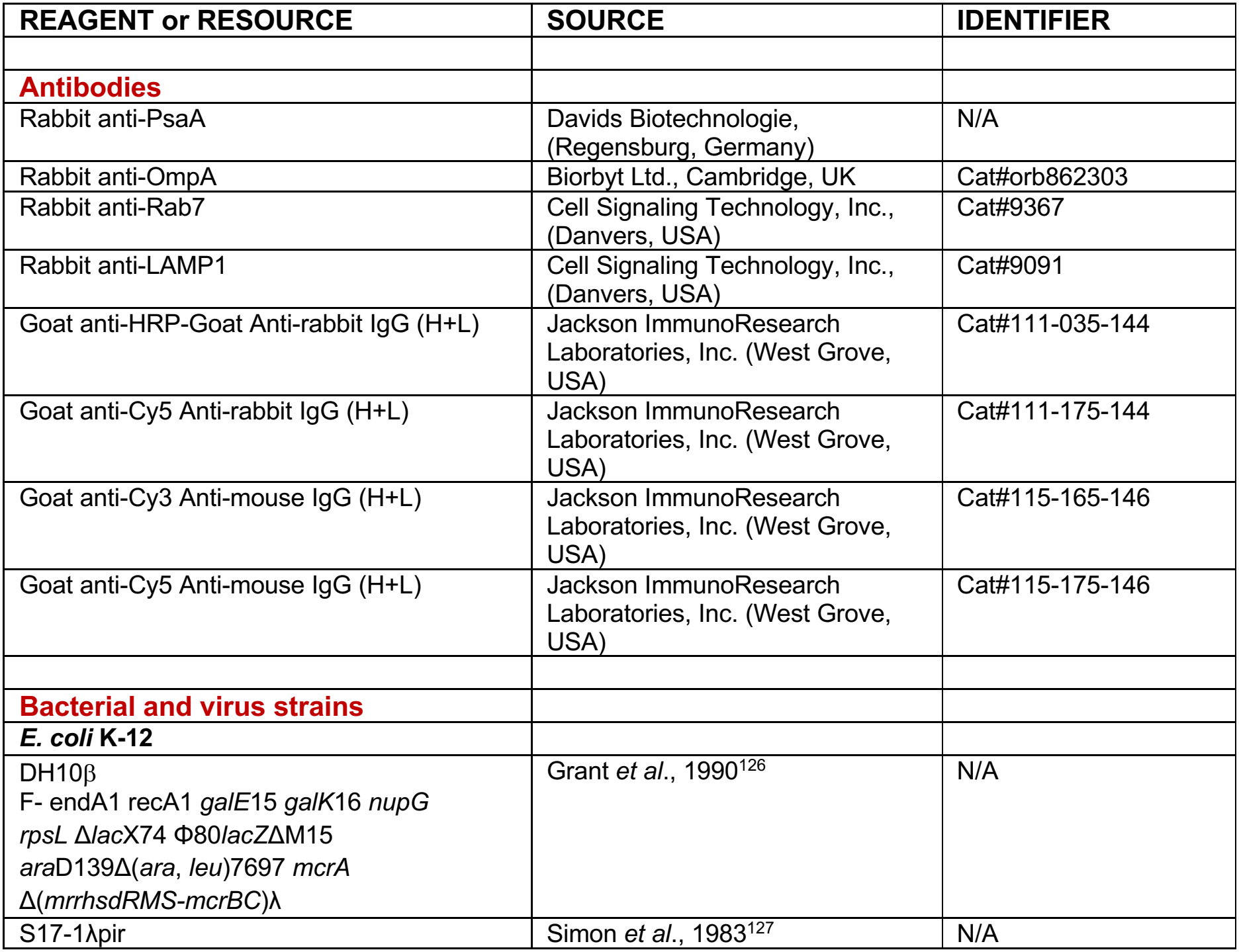
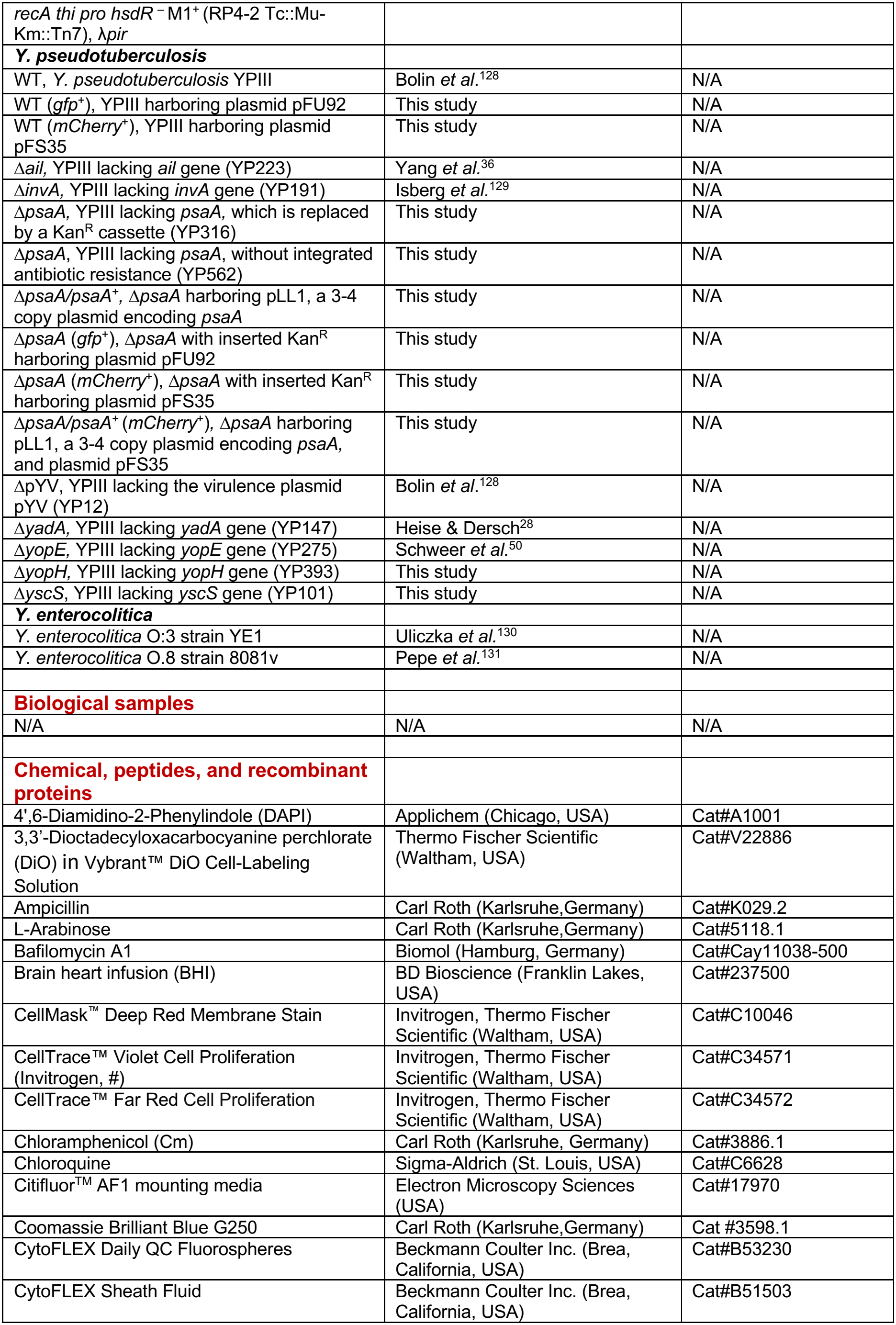
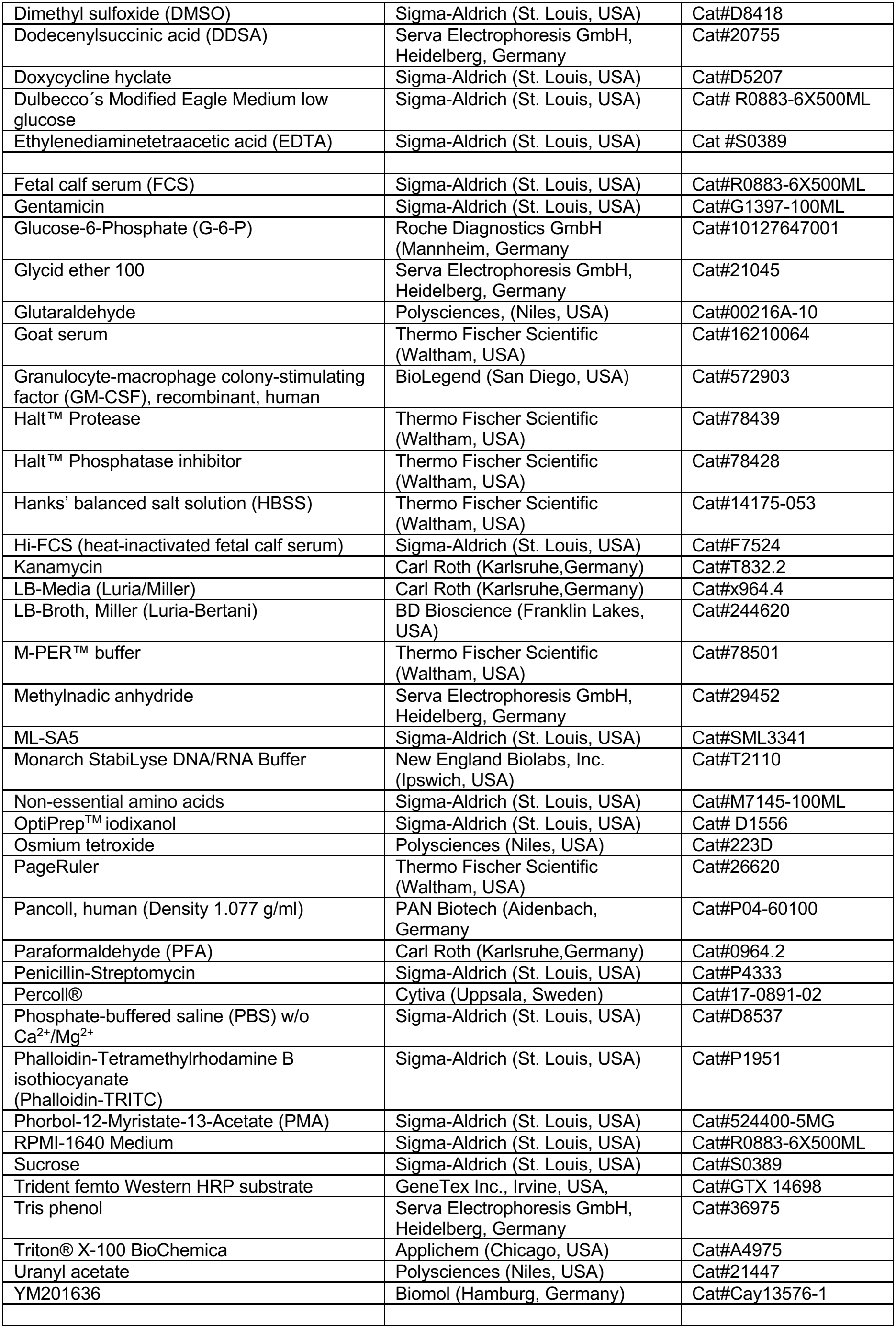
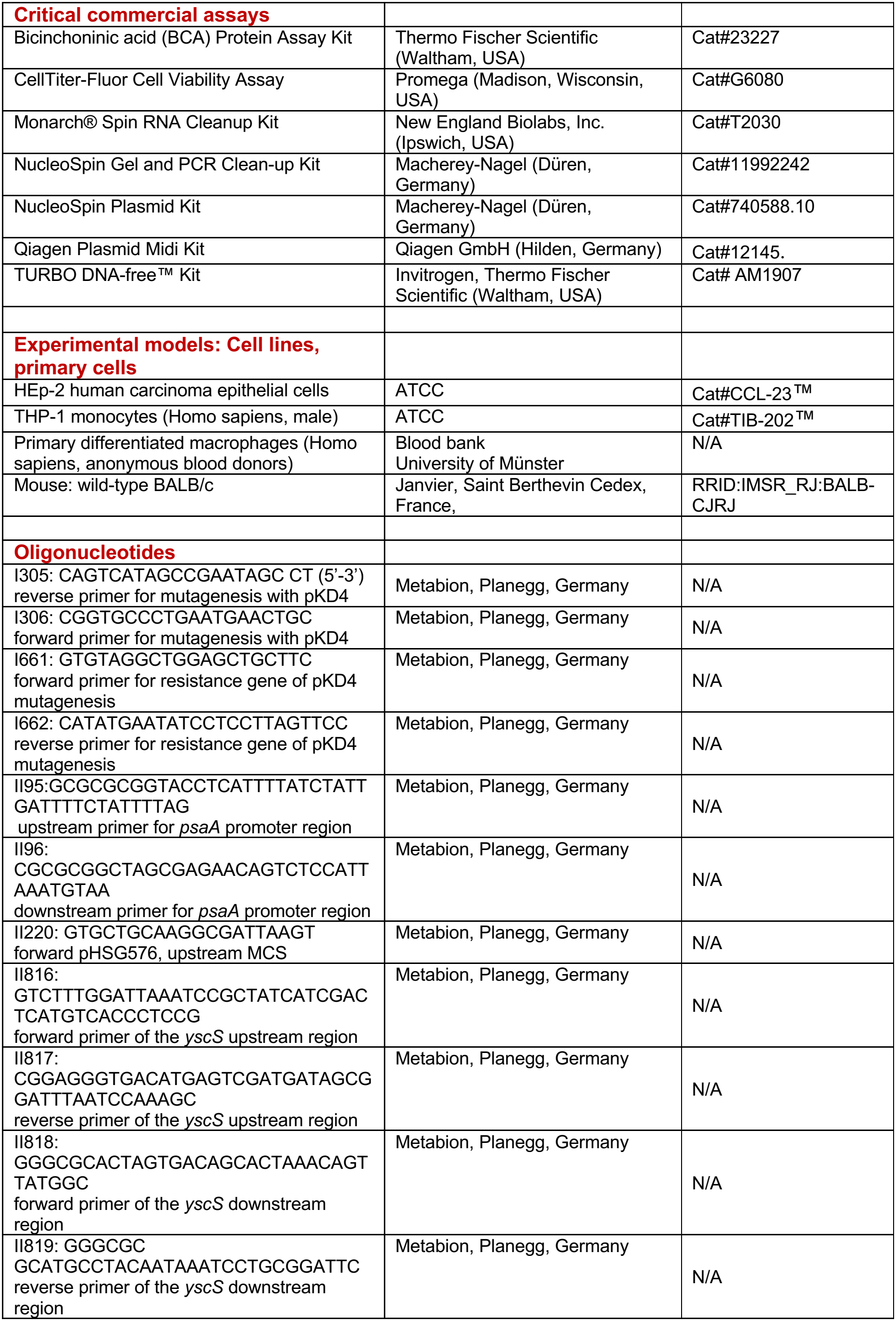
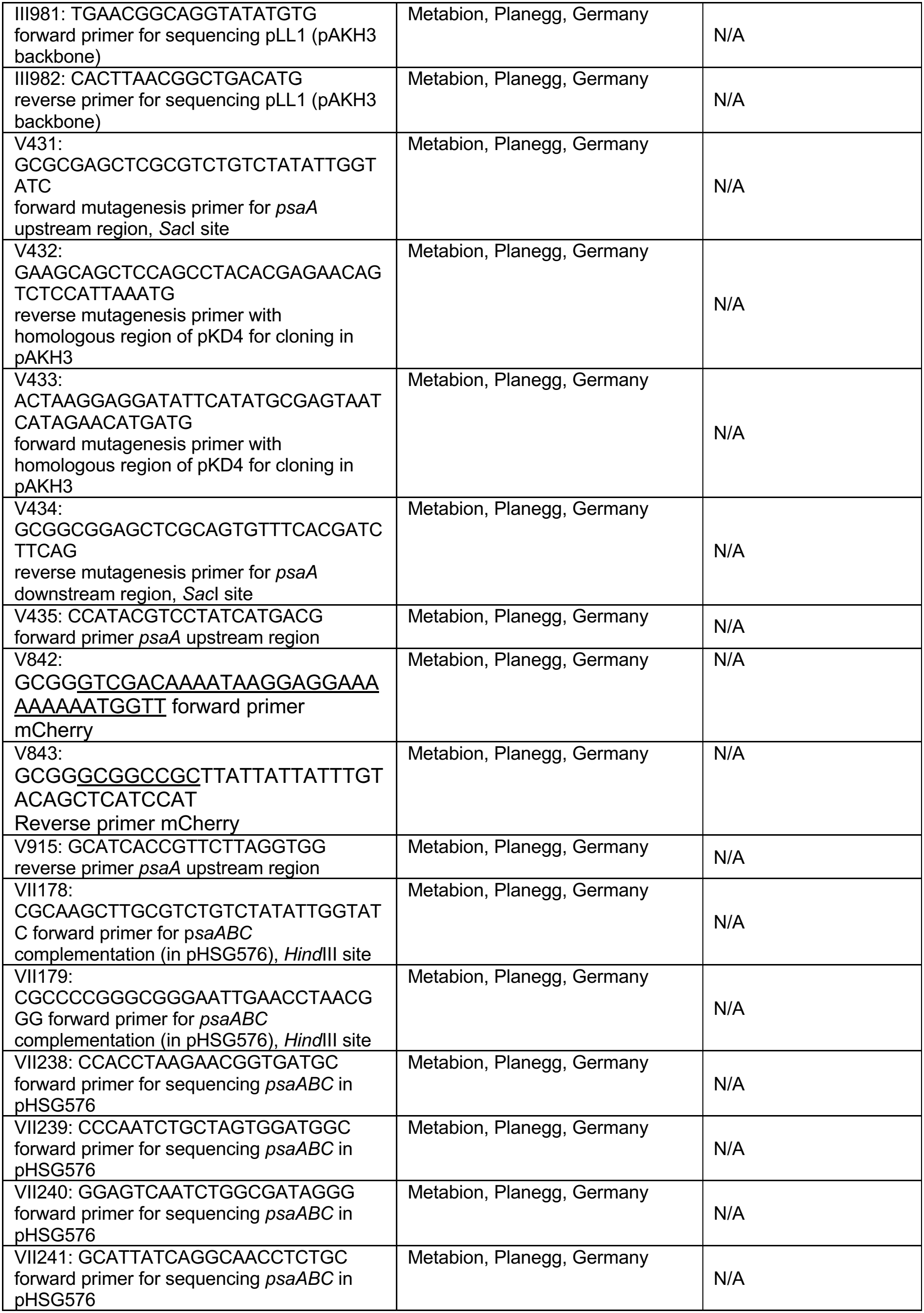
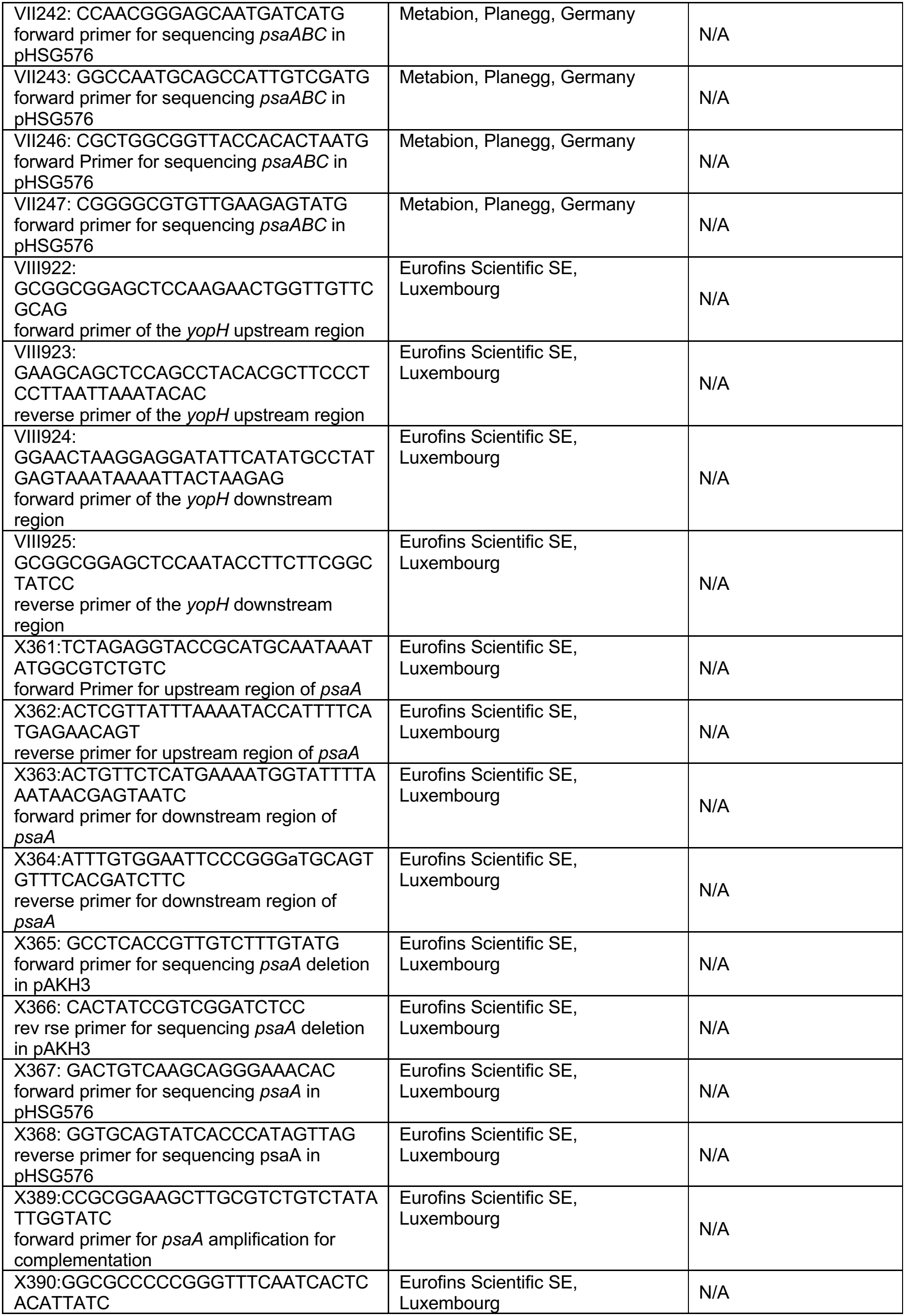
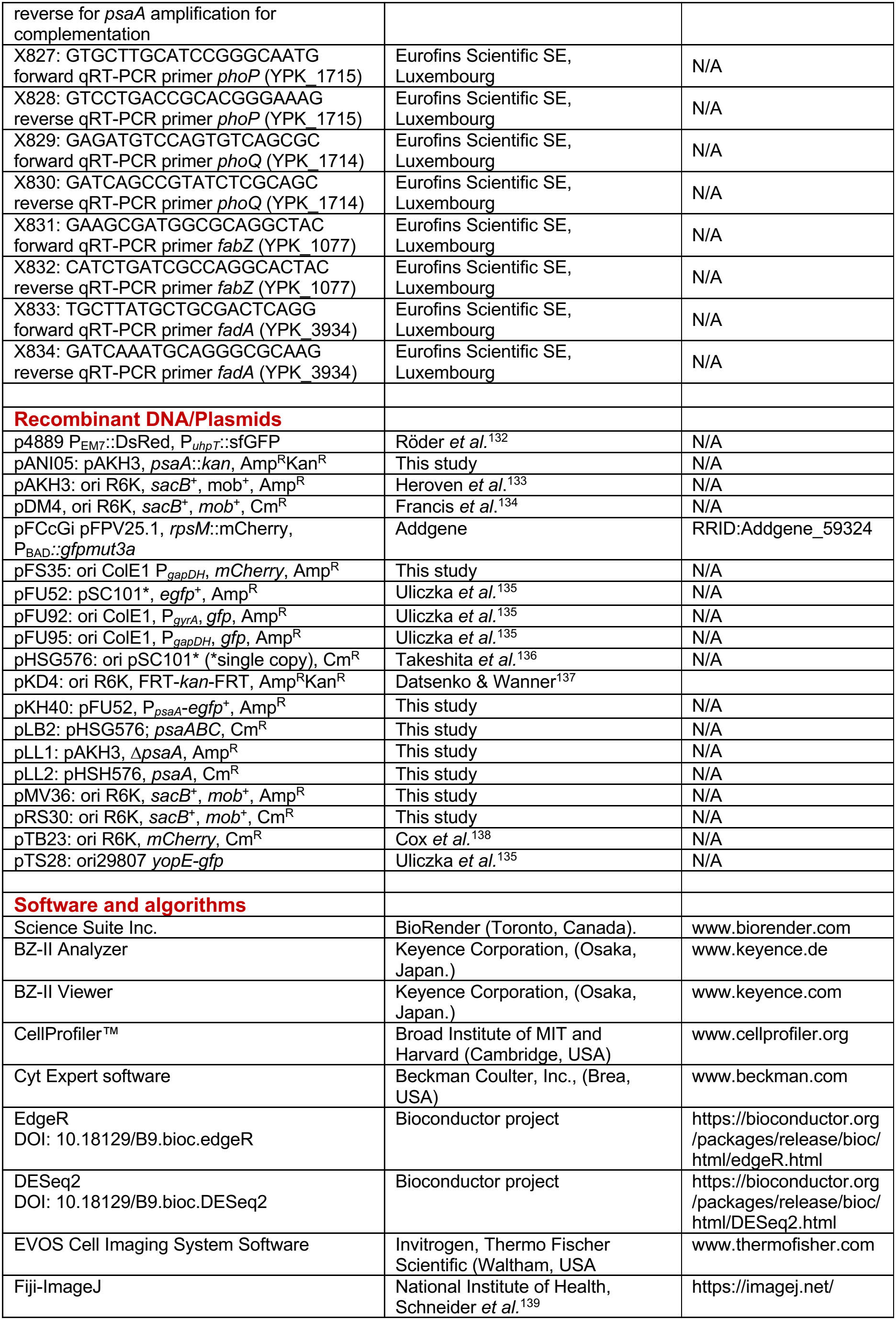
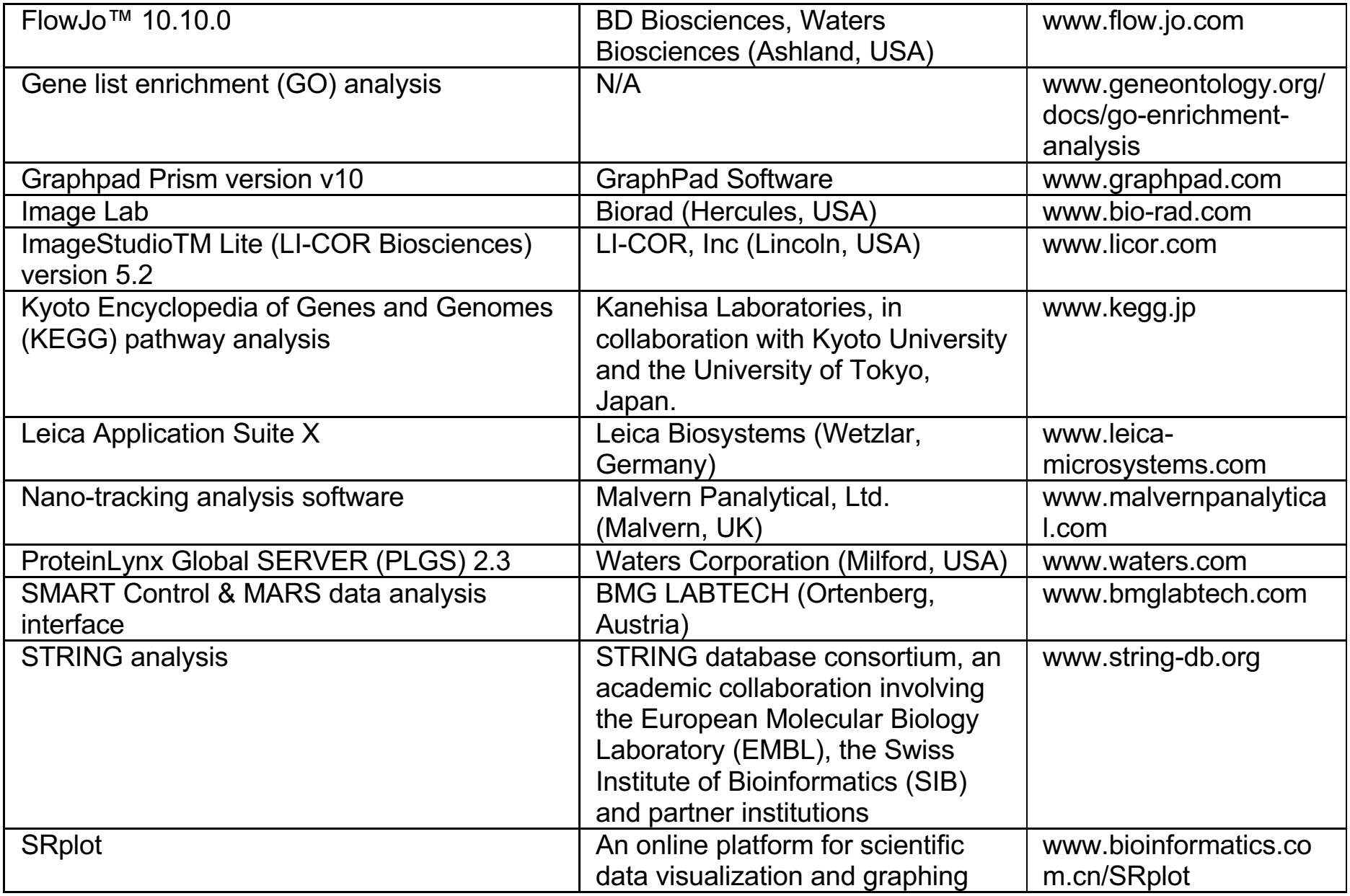

### EXPERIMENTAL MODEL AND STUDY PARTICIPANT DETAILS

#### Microbe strains and culture conditions

*E. coli* K-12 derivatives were used for cloning procedures. *Y. enterocolitica* O:3 strain YE1^130^ and

*Y. enterocolitica* strain O:8 8081v^131^ were analyzed together with *Y. pseudotuberculosis* strain YPIII^128^, whether *Yersinia*-triggered cell vacuolization is conserved. All *Y. pseudotuberculosis* strains used throughout this study are derivatives of the wild-type strain YPIII. All bacterial strains are listed in the Key Resources Table.

Overnight cultures of *E. coli* were routinely grown aerobically in a shaking incubator at 37°C in LB broth (Roth, #x964.4). Prior to infection, *Yersinia* strains were grown aerobically in a shaking incubator overnight at 25°C in LB broth (BD Biosciences, #244620) supplemented with 1 mM calcium chloride. If necessary, antibiotics were added at the following concentrations: ampicillin 100 µg ml^-1^ (Roth, #K029.2), chloramphenicol 50 µg ml^-1^ (Roth, #3886.1), and/or kanamycin 50 µg ml^-1^ (Roth, #T832.2). For the bacterial replication assay, bacterial strains carrying plasmid pFCcGi were grown overnight in LB broth supplemented with 0.2% L-arabinose (Roth, #5118.1). For OMV isolation, overnight cultures of the *Y. pseudotuberculosis* strains were grown in brain-heart infusion (BHI) medium (BD Biosciences, #237500). For infection, *Y. pseudotuberculosis* YPIII (WT) and its isogenic derivatives carrying a deleted *psaA* copy (Δ*psaA*) were used. In case the experiment included the strain Δ*psaA/psaA*^+^, harboring a complementing copy on a single/low-copy vector (pSC101* derivative pHSG576), the WT and the Δ*psaA* mutant also included the empty vector pHSG576.

#### Eukaryotic cells, culture conditions, and viability

HEp-2 human epithelial cells (ATCC, #CCL-23™) were cultured at 37°C with 5% CO_2_ in Dulbecco´s Modified Eagle Medium low glucose (Sigma-Aldrich, # D6046-500ML) containing 10% fetal calf serum (FCS, Sigma-Aldrich, #C8056-500ML) and 1% non-essential amino acid (Sigma-Aldrich, #M7145-100ML). Human monocytic THP-1 cells (ATCC, #TIB-202™) were cultured in RPMI 1640 medium (Sigma-Aldrich, #R0883-6X500ML) containing 10% heat-inactivated FCS. THP-1 cells were differentiated into human-like macrophages by priming with 25 ng/ml phorbol myristate acetate (PMA, Sigma-Aldrich, #524400-5MG) at a cell density of 2 x 10^5^ cells/ml for 2-3 days. Subsequently, cells were washed once with PBS without Ca^2+^/Mg^2+^ (Sigma-Aldrich, #D8537-500ML), then fresh cell medium without PMA was added, and cells were incubated for an additional 1-2 days before further experimentation.

Primary human monocytes were isolated from peripheral blood obtained from fresh platelet apheresis donations of anonymized healthy volunteers using leukocyte reduction filters as described elsewhere^140^. Blood donations were collected at the University Hospital Münster in accordance with institutional guidelines and national regulations. Written informed consent was obtained from all donors prior to donation. The donor material was fully anonymized, with no donor-related or donor-identifiable information retained. The blood samples were used exclusively to isolate human macrophages for *in vitro* experiments. Ethical approval was obtained from the “Ärztekammer Westfalen-Lippe“ (Az: 2021-544-f-A, Pathogenic mechanisms of enteropathogenic *Yersinia* spp.).

Briefly, the leukocyte reduction cone was cut, the blood was released, and the chambers were drained and flushed with sterile 1x Hanks’ balanced salt solution (HBSS) (Thermo Fischer Scientific, #14175-053) to recover residual cells. The blood-HBSS-mix was inverted 3-4 times, and carefully layered onto a Pancoll gradient (human Pancoll; density: 1,077g/ml, PAN Biotech, #P04-60100). After centrifugation at 600 × *g* for 35 min at room temperature (Swing-bucket rotor; brake off), peripheral blood mononuclear cells (PBMCs) were collected from the interface and subjected to several washes with HBSS. For further monocyte enrichment and lymphocyte depletion, the PBMCs were applied to a second density gradient using Percoll (Cytiva, #17-0891-02). After 60 min centrifugation at 540 x *g* (brake off), the upper monocyte-enriched layer was collected, washed with HBSS, and finally resuspended in RPMI 1640 medium (Sigma-Aldrich, #R0883-6X500ML) supplemented with 10% Hi-FCS (Sigma-Aldrich, #F7524) and 1% Penicillin-Streptomycin (Sigma-Aldrich, #P4333) to a cell density of 2 x 10^2^ cells/ml. Monocyte purity (at least 85%) was assessed by flow cytometry with a CytoFlex LX Flow Cytometer (Beckman Coulter, Brea, USA). After isolation, the monocytes were rested overnight in T-75 suspension culture flasks (Sarstedt AG & Co. KG, #83.3911.502) and used the next day for differentiation into macrophages. After isolation, the monocytes were either directly differentiated into macrophages or frozen in 10% DMSO (Sigma-Aldrich, Cat#D8418) in heat-inactivated FCS (FCS, Sigma-Aldrich, #C8056-500ML) in liquid nitrogen for later use. Primary human monocytes were differentiated into naive macrophages (M0) by culturing in RPMI 1640 medium (Sigma-Aldrich, #R0883-6X500ML) supplemented with 1% Penicillin-Streptomycin (Sigma-Aldrich, #P4333) and 10 ng/ml granulocyte-macrophage colony-stimulating factor (GM-CSF) (BioLegend, #572903) for seven days. On day three of differentiation, the medium was replaced with 50% differentiation medium. On day seven, the medium was replaced by RPMI 1640 medium (Sigma-Aldrich, #R0883-6X500ML) supplemented with 10% Hi-FCS (Sigma-Aldrich, #F7524), and the macrophages were used for infection experiments.

To determine infected cell viability, the CellTiter-Fluor™ cell viability assay Kit (Promega, #G6080) was used according to the manufacturer’s protocol. Briefly, cells were seeded in 96-well plates with 100 µl at a density of 1.25 x 10^5^ cells/ml for HEp-2 and 2 x 10^5^ cells/ml for THP-1. 30 min prior to the selected time point post-infection (p.i.), 100 μl of the CellTiter-Fluor™ reagent of the Kit containing the substrate glycyl-phenylalanyl-aminofluorocoumarin (GF-AFC) was added to each well and incubated for 30 min at 37°C. As a positive control, 1% Triton X-100 (Sigma-Aldrich, Cat#A4975) was added to the cells. Fluorescence was measured using the CLARIOstar Plus microplate reader (BMG Labtech) at an excitation wavelength of 390 nm and an emission detection wavelength of 505 nm. Cell viability was calculated relative to uninfected cells.

#### Animal models

BALB/cJRj mice (Janvier, RRID:IMSR_RJ:BALB-CJRJ) were bred and housed at the Helmholtz Center for Infection Research or at the University of Münster under specific pathogen-free conditions with free access to food and water. Eight- to ten-week-old mice were distributed into groups of five. No animals were excluded once assigned. Mice were allowed to acclimate to the new housing conditions for a week prior to the infection, and every effort was made to reduce suffering.

All experiments were performed in strict accordance with the German Recommendation of the Society for Laboratory Animal Science (GV-SOLAS) and the European Health Recommendations of the Federation of Laboratory Animal Science Associations. The animal protocols were approved by the “Niedersächsisches Landesamt für Verbraucherschutz und Lebensmittelsicherheit”: (33.9-42502-04-055/09, 33.9-42502-04-13/1166, 33.09-42502-04-12/0907) and the “Landesamt für Natur, Umwelt und Verbraucherschutz Nordrhein-Westfalen“ (81-02.04.2021.A386).

## METHOD DETAILS

### Strain and plasmid constructions

All DNA manipulations, restriction digestions, ligations, and transformations were performed using standard genetic and molecular techniques^141,142^. Plasmid DNA was isolated using NucleoSpin Plasmid Kit (Macherey-Nagel, #740588.10). DNA-modifying enzymes and restriction enzymes were purchased from Roche or New England Biolabs. Oligonucleotides used for PCR amplification and sequencing were purchased from Metabion (Planegg, Germany) or Eurofins (Luxembourg). PCRs were done in a 50 µl mix for 35 cycles using Q5 High-Fidelity DNA polymerase (New England Biolabs, #M0491L). Purification of PCR products was performed using the NucleoSpin Gel and PCR Clean-up Kit (Macherey-Nagel, #11992242). Microsynth AG (Balgach, Switzerland) sequenced all constructed plasmids. All primers used for plasmid generation and all plasmids are listed in the Key Resource Table.

Construction of the *psaA* deletion strains of *Y. pseudotuberculosis* was performed using homologous recombination techniques described previously^50^. Briefly, sequences flanking the deletion site were amplified from genomic DNA using standard overlap-extension PCR and ligated into the pAKH3 plasmid. The mutagenesis plasmid for the *psaA* deletion (pLL1), which harbors no antibiotic resistance, was constructed by three-step PCR, using primers X361 and X362 for the upstream region and the primers X363 and X364 for the downstream region. The third PCR fragment was performed with primers X361 and X364 using the upstream and downstream regions of *psaA* gene fragments as templates. The resulting fragment was inserted into the *Sph*I*/Xma*I sites of pAKH3.

The mutagenesis plasmid for deletion of *psaA* (pANI05) harboring a *kan*^R^ cassette was constructed in a three-step PCR. First, plasmid pKD4 served as the template to amplify the kanamycin resistance gene (*kan*^R^) using primers I661 and I662. Next, the *Yersinia* genomic DNA was used as a template to amplify the upstream region of *psaA* using primers V431 and V432, and the downstream region using primers V433 and V434. The third PCR fragment was amplified using primers V431 and V434, with the upstream and downstream regions of *psaA* and *kan*^R^ gene fragments as templates. The resulting fragment was inserted into the *Sac*I site of pAKH3.

The mutagenesis plasmids were integrated into the respective gene loci of *Y. pseudotuberculosis* by conjugation using the donor strain *E. coli* S17-1 λpir pANI05 or S17-1 λpir pLL1. Following conjugation, single bacteria were grown on LB agar plates containing kanamycin, and plasmid insertion was confirmed by PCR using primers V435/I305 and I306/V915.

The mutant was then grown on LB agar plates containing 10% sucrose (Sigma-Aldrich, #S0389) without antibiotic or kanamycin to select for the Δ*psaA* allele, in which the *psaA* gene was replaced by a kanamycin resistance cassette. Subsequently, the *psaA* mutants were confirmed by sequencing using primers I305, I306, V435, and V915. A plasmid encoding the *psaABC* genes for complementation was constructed by amplification of a DNA fragment including the native promoter using primers VII178 and VII179. The PCR product was cloned into plasmid pHSG576 (3-4 copies/cell), which was digested with *Hind*III and *Sma*I, to generate plasmid pLB2. A plasmid encoding the *psaA* gene for complementation was constructed by amplification of a DNA fragment including the native promoter using primers X389 and X390. The PCR product was cloned into plasmid pHSG576, which was digested with *Hind*III and *Sma*I, to generate plasmid pLL2. The *psaA* complementation plasmids were confirmed by sequencing using primers II220, VII238, VII239, VII240, VII241, VII242, VII243, VII246, and VII247.

The mutagenesis plasmid for *yscS* deletion (pRS30) was constructed by three-step PCR using primers II816 and II818 for the upstream region and primers II817 and II819 for the downstream region. The third PCR fragment was amplified with primers II818 and II819 using the upstream and downstream regions of the *yscS* gene fragments as templates. The resulting fragment was inserted into the *Spe*I*/Sph*I sites of pDM4. The mutagenesis plasmid for *yopH* deletion (pMV36) was constructed by three-step PCR using primers VIII922 and VIII923 for the upstream region and primers VIII924 and VIII925 for the downstream region. The third PCR fragment was amplified with primers VIII922 and VIII925 using the upstream and downstream regions of the *yopH* gene fragments as templates. The resulting fragment was inserted into the *Sac*I site of pAKH3. The mutagenesis plasmids pRS30 and pMV36 were integrated into the respective gene loci of *Y. pseudotuberculosis* by conjugation, and selection of the Δ*yscS* and Δ*yopH* mutants was performed as described above for the Δ*psaA* mutant.

A plasmid encoding constitutively expressed *mCherry* was constructed by amplifying a DNA fragment using primers V842 and V843 from plasmid pTB23. The PCR product was cloned into plasmid pFU95, which was digested with *Sal*I and *Not*I, to generate plasmid pFS35. A plasmid encoding the P_p*saA*_-*gfp* transcriptional reporter pKH40 was constructed by amplification of a DNA fragment using primers II95 and II96 from chromosomal DNA of WT. The PCR fragment was cloned into pFU52, cut with *Kpn*I/*Nhe*I.

#### Host cell infections, intracellular replication, vacuolar escape, and cell egress of Y. pseudotuberculosis

### Host cell infections

For *Y. pseudotuberculosis* infection, bacterial overnight cultures grown at 25°C in LB medium were washed with PBS, added to HEp-2 or THP-1 cells at a multiplicity of infection (MOI) of 30, and incubated at 37°C for 60 min. Notably, we did not centrifuge after this step to synchronize the infection, because we wanted to (i) simulate a natural, motility-driven infection, (ii) avoid damaging the fragile Psa fimbriae, and (iii) prevent artificial induction of the Ysc-T3SS-Yop system by immediate intimate cell contact following centrifugation. Subsequently, non-attached bacteria were removed by washing with PBS, and fresh medium containing 10-50 µg/ml gentamicin (Sigma-Aldrich, # G1397-100ML) was added to eliminate extracellular bacteria. For co-infections, the same number of bacteria with GFP and mCherry fluorescence was added to the host cells at a total MOI of 30.

To modulate certain cell processes, the following inhibitors and activators were added either 1 h before infection or treatment with *Yersinia* OMVs, or together with the medium containing gentamicin at 1 h p.i.: 100 nM Bafilomycin A1 (Biomol, #Cay11038-500); 1-5 μM ML-SA5 (Merck, #SML3341); 1 μM YM201636 (Biomol, #Cay13576-1), sucrose 200 mM (Sigma-Aldrich, # Cat#S0389), and 100 µM chloroquine (Sigma-Aldrich, #C6628).

### Intracellular replication

To assess and compare the intracellular replication of WT, the Δ*psaA*, and Δ*psaA/psaA*^+^ strains, HEp-2 cells and differentiated THP-1 macrophages were infected at an MOI of 30 with these strains carrying plasmid pFCcGi (Addgene plasmid #59324), encoding a *gfp* gene under an arabinose-inducible promoter, and an *mCherry* gene under a constitutive promoter. These bacteria were grown overnight in LB medium supplemented with 0.2% L-arabinose to induce *gfp* expression. As the bacteria replicate inside the host cell, the GFP signal is diluted, whereas mCherry remains expressed. At specific time points, replication of the strains within infected cells were analyzed by flow cytometry or fluorescence microscopy. For flow cytometry analysis, the infected cells were washed twice with PBS and lysed on ice with 1 ml 0.1% Triton X-100 (Applichem, #A4975) for 5 min to release intracellular bacteria. The suspension was centrifuged at 13,000 x *g* for 5 min at 4°C, washed, and resuspended in PBS. The bacterial replication rate was quantified by measuring the GFP fluorescence intensity using a CytoFLEX flow cytometer (Beckman Coulter, Brea, USA). The *Yersinia* populations were gated from cell debris by forward and side scatter properties. Then, GFP fluorescence dilution was analyzed by gating on the mCherry-positive bacterial population. Data were analyzed using FlowJo software (BD Biosciences). Fold replication values were calculated from the geometric means of GFP fluorescence as the ratio of replication at 16 h p.i. to replication at 1 h p.i. Representative gating is shown in Figure S8A. Additionally, infected cells with *Yersinia* carrying the pFCcGi reporter plasmid were visualized by fluorescence microscopy (BZ-9000, Keyence Corporation, Osaka, Japan) or confocal laser scanning microscopy using a Leica Stellaris 5 with a white laser and a 63x oil-immersion objective (Leica Microsystems, Wetzlar, Germany).

### Vacuolar escape

To assess and quantify bacterial escape from the vacuole into the host cell cytosol, WT, the Δ*psaA*, and Δ*psaA/psaA*^+^ strains harboring the reporter plasmid p4889, which encodes a constitutive *DsRed* reporter gene and a glucose-6-phosphate (G-6-P)-inducible sf*gfp* gene (P_EM7_::DsRed, P*_uhpT_*::sfGFP), were used to infect THP-1 macrophages at an MOI of 30. During infection, bacteria residing within intact vacuoles are expected to synthesize only the red fluorescent signal (DsRed^+^/GFP^-^), while bacteria that escape into the cytosol encounter G-6-P, activate the *uhpT* promoter, and induce GFP synthesis (DsRed^+^/GFP^+^). At specific time points p.i., cells were washed and detached from the wells with PBS containing 10 mM EDTA (Sigma-Aldrich, #S0389) for 15 minutes at 37°C. After detachment, the cells were centrifuged for 5 min at 300 x *g* and resuspended in PBS containing 5 µg/ml 4’,6-Diamidino-2-Phenylindole (DAPI) (Applichem, #A1001). The cell suspension was analyzed using the CytoFLEX flow cytometer (Beckman Coulter, Brea, USA), gated on single cells and DsRed-positive bacteria. From this population, GFP fluorescence intensity was used as an indicator of cytosolic bacteria. Data were analyzed using FlowJo software (BD Biosciences, Ashland, USA). Representative gating is shown in Figure S9A. Confocal microscopy was used to visualize and quantify individual bacteria that escaped from the vacuoles into the cytosol at different time points p.i. with bacteria harboring the reporter plasmid p4889 (described in *Live-cell imaging of bacterial host cell egress*). The GFP and DsRed fluorescence intensity and ratios of the images were determined using the image analysis software CellProfiler™ (Broad Institute of MIT/Harvard, Cambridge, USA). A representative segmentation and analysis strategy is shown in Figure S9B.

### Host cell egress

To determine host cell egress, host cells infected with the different *Yersinia* strains were incubated with 50 µg/ml gentamicin to ensure killing of all extracellular bacteria. At different time points p.i., cells were washed three times with PBS; fresh medium supplemented with a bacteriostatic concentration of 15 µg/ml doxycycline hyclate (Sigma-Aldrich, #D5207) was then added to suppress bacterial growth after host cell egress. The bacteriostatic doxycycline hyclate concentration was determined beforehand using a serial dilution series of the antibiotic, which was added to the *Yersinia* cultures, followed by plating on agar plates, and it was ensured that this bacteriostatic antibiotic concentration had no deleterious effect on host cells by testing their viability as described above. After addition of doxycycline hyclate, the infected host cells were incubated for an additional 4 h at 37°C. Subsequently, supernatant samples containing egress, non-replicating bacteria were collected, and CFUs were determined by plating on agar plates. To visualize bacterial egress and cell-associated bacterial transfer, live-cell imaging was also performed as described in *Live-cell imaging of bacterial egress in live-cell chamber*. Additionally, fixed samples of egressing bacteria were visualized as described in *Fluorescence and immunofluorescence microscopy*.

#### Mouse infection experiments

Mice were orally infected by bread-feeding as described,^80^ using food pellets containing equal amounts of 1 x 10^9^ CFUs of WT and Δ*psaA* bacteria. At 5 h and 3 d p.i. mice were euthanized. The small intestine, cecum, mesenteric lymph nodes (MLNs), spleen, and liver were collected. The small intestine and cecum were rinsed with ice-cold PBS to remove non-adherent bacteria. Organs were homogenized in PBS using a Polytron PT 2100 homogenizer (Kinematica, Malters, Switzerland) at 30,000 rpm for 30 s. Serial dilutions of the homogenates were plated on LB agar plates containing triclosan, and on LB agar plates with triclosan and kanamycin to distinguish WT and Δ*psaA* bacteria in coinfection experiments. CFUs were enumerated after 2 days to determine bacterial loads per organ. Competitive indices were calculated by normalizing the recovered WT-to-Δ*psaA* ratio to the corresponding inoculum ratio.

#### OMV preparation, fractionation and proteomic analysis

For OMV isolation, overnight cultures of the *Y. pseudotuberculosis* strains were grown in brain-heart infusion (BHI) medium (BD Biosciences, #237500) at 37°C. The overnight cultures were centrifuged at 8,000 x *g* for 15 min at 4°C (Eppendorf centrifuge 5010R, Hamburg, Germany) and the supernatant was sterile-filtered using a Steritop-GP 0.22 µm filter (Merck, Darmstadt). Subsequently, ultracentrifugation was performed at 188,000 x *g* for 2 h (Optima XN-80, Beckman Coulter Inc., Brea, USA). The pellet containing crude OMVs was resuspended in PBS and Halt™ Protease Inhibitor (Thermo Fisher Scientific, Waltham, USA).

To fractionate the bacterial supernatant, including OMVs, and identify the cell vacuolization factor, we first purified crude OMVs by density gradient centrifugation using OptiPrep^TM^ iodixanol (Sigma-Aldrich, #D1556). The crude OMVs (at least 1 mg of protein) were diluted in OptiPrep^TM^ (final concentration 45% vol/vol) and loaded to the bottom of an Ultra-Clear^TM^ tube (14 x 89 mm, Beckman, #344059). Subsequently, the Ultra-Clear^TM^ tube was filled from the bottom to the top with 2 ml layers of 40, 35, 30, 25, and 20% OptiPrep^TM^ solution. The OptiPrep^TM^ solution contained 10 mM HEPES buffer (Sigma, #H3375), 3 mM EDTA (Sigma-Aldrich, #S0389) and 250 mM sucrose (Sigma-Aldrich, #S0389) adjusted to pH 7.4. The samples were centrifuged at 288,000 x *g* for 19 h at 4°C in a SW 41Ti swing-bucket Rotor (Beckman Coulter Inc., Brea, USA, #331362). After ultracentrifugation, 1 ml fractions of each layer were collected, and the protein content was examined by Coomassie Brilliant Blue G250 (Roth, #3598.1) staining and immunoblot analysis. The concentrations of each sample were determined using the bicinchoninic acid (BCA) Protein Assay Kit (Thermo Fisher Scientific, #23227) according to the manufacturer´s instructions.

To identify the prominent 15 kDa protein detected in the WT-OMV-containing fractions, the corresponding OptiPrep density gradient fractions were subsequently separated by SDS-PAGE and stained with Coomassie Brilliant Blue G250 (Roth, #3598.1). The 15 kDa protein band was then excised from the Coomassie gel. The IZKF Core Unit Proteomics at the University of Münster identified the 15 kDa protein following tryptic in-gel digestion using liquid chromatography coupled to high-definition mass spectrometry (Synapt G2 Si, M-Class UPLC, Waters Corporation, Milford, USA) as described previously.^143^ The obtained data were analyzed using PLGS 2.3 (Waters Corporation, Milford, USA) with the UniProt database (NCBI, UniProt).

To determine cellular uptake of *Yersinia* OMVs, their phospholipid membranes were labeled with 3,3’-Dioctadecyloxacarbocyanine perchlorate (DiO) using Vybrant™ DiO Cell-Labeling Solution (Thermo Fischer Scientific, #V22886). When incubated with lipid membranes, the dye integrates into hydrophobic regions and exhibits green fluorescence (excitation 488 nm). 25 μl of the DiO Cell-Labeling Solution was added to 500 μl of the isolated OMVs (approx. 1 mg/ml) solution. The mixture was incubated for 30 minutes at 37°C in the dark to facilitate dye integration into the OMV membranes. The OMVs were washed three times with PBS using a centrifugal Amicon®-Ultra Centrifugal Filter with an exclusion size of 100 kDa (Merck, #UFC510024). The filter was spun down at 18,400 × *g* at 4°C for 10 min, and refilled with PBS three times after each run to remove unbound dye. The DiO-labeled OMVs were characterized and quantified by BCA, and 20 µg/ml was used to treat HEP-2 epithelial cells and THP-1 macrophages.

#### Gel electrophoresis and western blotting

For immunological detection of OMV proteins, fractions of purified OMVs were separated on 12% SDS-polyacrylamide gels^141^ alongside PageRuler, a pre-stained protein ladder (Thermo Fisher Scientific, #26620). The gels were either stained with Coomassie Brilliant Blue G250 (Roth, #3598.1) or the samples were transferred onto an Immobilon PVDF membrane (Sigma-Aldrich, #3010040001) via electroblotting and probed with the respective antibody as described^144^. For visualization of the proteins mentioned below, generated polyclonal rabbit antibodies directed against PsaA (Davids Biotechnology, Germany) (anti-PsaA 1:5,000), or purchased rabbit antibodies directed against OmpA (biorbyt, #orb422682) (anti-OmpA 1:10,000) were used. For PsaA antibody generation, the following 2 peptides were designed and used by Davids Biotechnology, Regensburg, Germany: Peptide #1: SKDVSGEVTVKQGNTFHVDFA Peptide #2: DDSPKDIKDHLYVKAGTVLK. For visualization, membranes were developed using Trident femto Western HRP substrate (GeneTex Inc., #GTX 14698) according to the manufacturer’s protocol, and images were acquired using the Odyssey^®^ FC Dual Mode Imaging System (LI-COR Biosciences, Lincoln, USA).

#### Bright-field, fluorescence, confocal and electron microscopy, live-cell imaging

### Bright-field microscopy

Bright-field microscopy was used to identify and visualize YCV or OMV-triggered vacuoles. HEp-2 cells were seeded at a density of 5 x 10^4^ per well for experiments the day after seeding, and 3 x 10^4^ per well for experiments 2 days after seeding; THP1 cells were seeded for both days at a density of 1 x 10^5^ per well in 24-well plates (Sarstedt, #83.3922). The HEp-2 and differentiated THP-1 cells were infected with *Yersinia* or *Yersinia* OMVs as described. The cells were visualized at various time points up to 24 h p.i. by brightfield microscopy on an EVOS XL Core microscope (Thermo Fisher Scientific, Waltham, USA). In general, a total of at least three fields of view per well/samples (samples n=3, biological replicates) were captured. Quantification of the number of vacuoles per cell was determined manually by visual inspection or performed using Fiji (ImageJ) software^139^.

### Live-cell imaging of OMV-treated and Yersinia-infected cells

To visualize GFP-, mCherry-, or DsRed-fluorescent bacteria or DiO-fluorescent *Yersinia*-OMVs in HEp-2 cells and THP-1 macrophages, cells were seeded in an 8-well µ-slide at a density of 1 x 10^5^ cells per well (THP-1) or 3.6 x 10^4^ cells per well for experiments the day after infection, 2 x 10^4^ cells per well for experiments 2 days after infection (HEp-2). After infection (described earlier), cells were visualized by either the BZ-X9000 epifluorescence microscope (Keyence Corporation, Osaka, Japan) with the 60x or the 100x objective or the Leica Stellaris 5 WLL (Leica Microsystems, Wetzlar, Germany) with the 63x oil-immersion objective. The percentage of vacuolated cells was determined manually by visual inspection.

### Live-cell imaging of bacterial egress in live-cell chamber

To visualize bacterial egress and cell-associated bacterial transfer, live-cell imaging by laser scanning confocal microscopy was performed. For this purpose, differentiated THP-1 cells were seeded into 4-well dishes (Greiner, #627870), grown to a density of approximately 1 x 10^5^ per well at 37°C and 5% CO_2,_ and were stained with CellMask^™^ Deep Red Membrane Stain (Thermo Fisher Scientific, #C10046) and CellTrace™ Violet Cell Proliferation (Thermo Fisher Scientific, # C34571) according to the manufacturer to label the membranes and the cytosol of the host cells. *Yersinia* strains harboring the reporter plasmid p4889 were used to infect THP-1 macrophages at an MOI of 30. 1 h p.i., the media in the wells were replaced with media supplemented with gentamicin (50 µg/ml) (Sigma-Aldrich, #G1397-100ML) to eliminate extracellular bacteria. After one additional hour, each well was washed three times with PBS to remove the antibiotic, and fresh media without antibiotic was added. Infected samples were imaged for 24 h in a live-cell chamber using the Leica Stellaris 5 WLL (Leica Microsystems, Wetzlar, Germany) with the 10x objective to avoid host cell damage observed during long-term live-cell imaging at higher magnifications. Images were taken every 8 min, capturing a 1.5 μm z-stack.

### Fluorescence and immunofluorescence microscopy

For fluorescence microscopy, HEp-2 cells were seeded on 12 mm coverslips (VWR, #ECN 631-1577) in 24-well plates (Sarstedt AG & Co. KG, #83.3922), at a density of 5 x 10^4^ per well the day after seeding, or 3 x 10^4^ per well for experiments 2 days after seeding, and for THP1 cells for both days at a density of 1 x 10^5^ per well. The cells were infected the next day with fluorescent *Yersinia* as described.

To visualize mCherry-fluorescent *Yersinia* within primary human macrophages at different time points of infection, the samples were washed and fixed with 4% paraformaldehyde (Roth, #0964.2) for 10 min at room temperature. After washing, the cell nuclei were stained with 4’,6-Diamidino-2-Phenylindole (DAPI) (5 μg/ml, Applichem, #A1001), and the cell membranes were stained with CellMask^™^ Deep Red Membrane Stain (Thermo Fisher Scientific, #C10046). After washing, the coverslips were mounted in Citifluor™ AF 1 mounting solution (Electron Microscopy Sciences, #17970) and visualized by confocal laser scanning microscopy using a Leica Stellaris 5 with a white laser and a 63x oil-immersion objective (Leica Microsystems, Wetzlar, Germany).

To analyze the colocalization of Rab7 and LAMP-1 with YCV, infected cells were washed at different time points after infection and fixed with 4% paraformaldehyde (Roth, #0964.2) for 10 min at room temperature. Subsequently, cells were washed, permeabilized with 0.1% Triton X-100 (Applichem, #A4975) in PBS for 1 min, and then washed and blocked with 10% goat serum (Gibco, #16210064) in PBS at room temperature for 1 h. To detect the localization of the cellular proteins Rab7 and LAMP-1 on YCVs, samples were incubated overnight at 4°C with the primary antibodies rabbit anti-Rab7 (1:100; Cell Signaling Technologies, #9367) or rabbit anti-LAMP1 (1:500, Cell Signaling technologies, #9091) diluted in 10% goat serum (Thermo Fisher Scientific, #16210064) in PBS, washed with PBS, and incubated with the fluorescent secondary antibody (1:200; Cy5 anti-rabbit, Jackson ImmunoResearch Laboratories Inc., #111-175-144) for 1 h in the dark at room temperature. The actin cytoskeleton and nuclei were stained with Phalloidin-TRITC (0.5 μg/ml, Sigma-Aldrich, #P1951) and 4’,6-Diamidino-2-Phenylindole (DAPI) (5 μg/ml, Applichem, #A1001), respectively. After washing, the coverslips were mounted in Citifluor™ AF 1 mounting solution (Electron Microscopy Sciences, #17970). Samples were visualized by confocal laser scanning microscopy using either a Leica Stellaris 5 with a white laser or an LSM900 Airyscan2 (Carl Zeiss AG, Oberkochen, Germany), both with a 63x oil-immersion objective (Leica Microsystems, Wetzlar, Germany). Images of confocal laser scanning microscopy were collected as a Z-stack with a 0.5 µm slice interval. In general, a total of at least three fields of view per sample (samples n=3, biological replicates) were captured using the DAPI (excitation 358 nm), GFP/DiO (excitation 488 nm), and DsRed/Cy3/mCherry/TRITC (excitation 561 nm), and Cy5 (excitation 650nm) channels.

To analyze bacteria egressing from host cells into the medium, cells were infected for 1 h, gentamicin (50 µg/ml) was added for 1 h, and the gentamicin was then replaced with fresh medium to monitor egressing bacteria. At different time points post-infection, cells were fixed as described above. Additionally, cells were treated with CellTrace™ Far Red Cell Proliferation (Thermo Fisher Scientific, # C34572) for 20 min after fixation. Samples were visualized with confocal laser scanning microscopy using a Leica Stellaris 8 (Leica Microsystems, Wetzlar, Germany).

### Electron microscopy

For electron microscopy, cells were seeded in 35-mm dishes (Nunc, #153066) at densities of 3.75 × 10⁴ cells per well (HEp-2 cells) or 9 × 10^4^ cells per well (THP-1 cells). Cells were subsequently infected with fluorescently labeled *Yersinia* or exposed to *Yersinia* OMVs as described above. At the indicated time points p.i., cells were fixed in 2% glutaraldehyde (Polysciences, #00216A-10) in PBS (pH 7.2) for 10 min at RT. The fixative was replaced with fresh solution, incubated for additional 2 h at RT, then stored at 4°C. Following fixation, samples were washed with PBS and post-fixed with 1% osmium tetroxide (Polysciences, #0223D) for 1 h. Subsequently, cells were washed with PBS, block-stained with uranyl acetate (Polysciences, #21447), dehydrated, and embedded in epoxy resin composed of glycid ether 100 (Serva, #21045), dodecenylsuccinic acid (DDSA; Serva, #20755), methylnadic anhydride (MNA; Serva, #29452), and Tris(dimethylaminomethyl)phenol (DMP-30; Serva, #36975). Ultrathin sections (70 nm) were prepared using an EM UC7 ultramicrotome (Leica Microsystems, Wetzlar, Germany) and collected on copper grids. Sections were subsequently counterstained with uranyl acetate (Polysciences, #21447) and lead citrate, as previously described.^145^ Samples were examined at an accelerating voltage of 80 kV using a Tecnai 12 transmission electron microscope (FEI/Thermo Fisher Scientific, Eindhoven, The Netherlands). Images of selected areas were acquired using a Veleta 2k × 2k CCD camera (Olympus Soft Imaging Solutions, now EMSIS GmbH, Münster, Germany).

#### RNA preparation, dual RNA Sequencing (RNA-seq), quantitative real-time PCR (qRT-PCR)

### RNA preparation

For dual RNA-Seq analysis, independent biological replicates (n=9) of THP-1 cells for each sample (uninfected, WT-, and Δ*psaA*-infected) and each time point (4 h, 16 h post-infection) were seeded and infected in 6-well plates as described. Cells were lysed at 4 h or 16 h p.i. with 1x Monarch StabiLyse DNA/RNA Buffer (New England Biolabs, #T2111L). The lysates were snap-frozen in liquid nitrogen. The RNA was isolated using a Monarch Spin RNA Isolation Kit (New England Biolabs, #T2110) according to the manufacturer’s instructions. To ensure high RNA purity, the elution was followed by a DNA digestion using TURBO DNA-free™ Kit (Invitrogen, # AM1907). After this step, RNA was purified using a Monarch® Spin RNA Cleanup Kit (New England Biolabs, #T2030) according to the manufacturer’s instructions. RNA purity and concentration were analyzed using the NanoDrop 2000 (Thermo Fisher Scientific, Waltham, USA) and a High Sensitivity RNA Screen Tape analysis (Agilent Technologies Deutschland GmbH, Waldbronn, Germany) by the Genomic Core Facility of the University of Münster.

### Dual RNA-seq analysis

Isolated RNA from three of the nine independent biological samples was pooled into one replicate for dual RNA-seq. Further processing of the total RNA, including library preparation, and RNA sequencing, was performed using the Illumina NovaSeq X Plus platform with 150 bp paired-end reads (PE150) by Novogene (Munich, Germany). Sequencing and data analysis were performed by Novogene (Novogene, Munich, Germany) using a sequencing depth of 50 million reads. The sequencing provider also performed bioinformatic analysis, including quality control, read mapping, gene expression quantification, and differential gene expression analysis. Two packages, edgeR and DESeq2, were used to determine changes in gene expression. Significantly differentially expressed genes (DEGs) were determined using log_2_FC and an adjusted p-value (p_adj_) < 0.05. To explore the biological relevance of significant DEGs, Gene Ontology (GO) enrichment analysis and Kyoto Encyclopedia of Genes and Genomes (KEGG) pathway analysis were performed using a significance cutoff of 0.05. Additionally, protein-protein interaction networks were constructed using STRING database data for differentially expressed genes.

### Quantitative Real-time PCR (qRT-PCR)

To determine transcript levels of different genes, we performed qRT-PCR using the Luna Universal One-Step RT-qPCR kit (New England Biolabs, #E3005) with the LightCycler 96 System (Roche Diagnostics GmbH, Mannheim, Germany) according to the manufacturer’s protocol. Relative transcript levels in *Yersinia* gene expression were normalized to *sopB*. Primers used for qRT-PCR are listed in the Key Resource Table.

## QUANTIFICATION AND STATISTICAL ANALYSIS

Data for quantification of all experiments were obtained from at least 3 independent biological replicates across all conditions/strains. Dual RNA-seq analysis was performed using RNA isolated from 9 independent biological replicates per condition. After RNA preparation, RNA from 3 replicates was pooled and used for sequencing as 1 replicate. Quantification of cell infections was performed across at least three replicates (and 3 technical replicates) by counting bacterial colony-forming units (CFU)/ml.

GraphPad Prism 10 (GraphPad Software, Inc., RRID: SCR_002798, ver.10.0) was used for all statistical analyses. All data are shown as means ± SD. Statistical significance was set at *P* < 0.05. An unpaired Student’s *t*-test was performed to compare two independent groups with normal distribution. One-way analysis of variance (ANOVA) was used to compare how one factor affects more than two groups. Two-way ANOVA or a mixed-effects analysis was used to analyze how two factors (e.g., strain background, time p.i.) affect a response variable. Mouse infections were performed in 15 mice from 3 independent cohorts, and statistical analyses were performed using Mann-Whitney U tests. For panels with statistical comparisons, we indicate: ns: p>0.05; * p≤0.05; ** p≤0.01; ***p≤0.001; and ****p≤0.0001.

---

**Figure. S1:** *Y. pseudotuberculosis* and its OMVs induce vacuolization of human epithelial cells and macrophages. (A) Representative images of human epithelial cells (HEp-2) infected with GFP-expressing WT, Δ*psaA,* or complemented Δ*psaA/psaA*^+^ bacteria from three independent experiments. Scale bar: 10 µm. (B) Representative images of human macrophages (THP-1) infected with GFP-expressing WT, Δ*psaA,* or complemented Δ*psaA/psaA*^+^ bacteria from three independent experiments. Scale bar: 20 µm (upper panel), 10 µm (lower panel). (C) Representative images of human epithelial cells (HEp-2) treated with WT-OMVs from three independent experiments. Scale bar: 100 µm. (D) Primary human macrophages were infected with mCherry-expressing WT, Δ*psaA,* or complemented Δ*psaA/psaA*^+^ bacteria; images were selected from 3 independent biological experiments at 24 h p.i. Nuclei were stained with DAPI (blue), and cell membranes were labeled with CellMask (green). Scale bar: 20 µm. (E) Representative images of human epithelial cells (HEp-2) infected with WT harboring a P*_psaA_*-*egfp* reporter fusion at 24 h p.i from 3 independent biological replicates. White arrows indicate 2 selected enlarged vacuoles (left, brightfield only) with strong eGFP-expressing WT bacteria. (right, overlay: brightfield + fluorescence). Scale bar: 100 µm.

**Figure. S2:** Ability of *Y. enterocolitica* and *Y. pseudotuberculosis* strains deficient in crucial virulence factors to induce vacuolization of human epithelial cells. (A) Representative images of human epithelial cells (HEp-2) infected with *Y. pseudotuberculosis* strain YPIII (WT), *Y. enterocolitica* O:3 strain YE11 (*Y. ent.* O:3), and *Y. enterocolitica* O:8 strain 8081 (*Y. ent.* O:8) to trigger formation of enlarged vacuoles 24 h p.i. Scale bar: 50 µm. (B) Representative images of human epithelial cells (HEp-2) infected with WT or mutants deficient in adhesion factors (Δ*psaA*, Δ*ail,* Δ*yadA*, Δ*invA*), parts of the Ysc-T3SS-Yop machinery (Δ*yopE*, Δ*yopH*, Δ*yscS*, ΔpYV), or the CNF_Y_ toxin (Δ*cnfY*) from three independent biological replicates at 24 h p.i. Scale bar: 50 µm. (C) Representative images of human epithelial cells (HEp-2) infected with GFP-expressing WT or mutants deficient in crucial adhesion factors Δ*ail,* Δ*yadA*, Δ*invA*), parts of the Ysc-T3SS-Yop machinery (Δ*yopE*, Δ*yscS*, ΔpYV), or the CNF_Y_ toxin from three independent biological replicates at 24 h p.i. Scale bar: 10 µm.

**Figure. S3:** PsaA-positive OMVs induce vacuolization of human epithelial cells and macrophages. (A) Representative images of isolated WT-OMVs (20 µg/ml) added to human epithelial cells (HEp-2) and human macrophages (THP-1) from three biological replicates show vacuolization after 4 and 24 h p.i. Scale bar: 100 µm. (B) Ion mass spectrum of the enriched 15 kDa protein from OptiPrep fraction F8-9 (upper panel); the amino acid sequence of the peptides, using the UniProt database, revealed the 15 kDa protein PsaA, a subunit of the Psa fimbriae (pH6 antigen). (C) Absence of the 15 kDa protein, identified in WT-OMVs, in isolated Δ*psaA*-OMVs (detected by OmpA) in OptiPrep density gradient fractions. (D) Identification of the Psa fimbriae subunit PsaA in isolated WT- and Δ*psaA/psaA*^+^-OMVs, but not in Δ*psaA*-OMVs. Representative images of human epithelial cells (HEp-2) treated with WT-, Δ*psaA*-, or Δ*psaA /psaA*^+^-OMVs for 4 h from three biological replicates. Supernatant before (SupB) and after (SupA) ultracentrifugation. Scale bar: 100 µm E) Increasing concentrations of isolated WT-OMVs were added to human epithelial cells (HEp-2). Vacuolated cells were detected by light microscopy (upper panel; 20 µg/ml WT-OMVs; scale bar: 20 µm) and quantified by counting (lower panel). Data represent the mean ± SD of three independent biological replicates. (F) Addition of DiO-labeled WT-OMVs resulted in fluorescent vacuolated macrophages. Scale bar: 20 µm (upper panel), 10 µm (lower panel).

**Figure. S4:** Psa-fimbriae triggered enlargement of YCVs and associated morphological changes. (A) Representative electron microscopy images of human epithelial cells (HEp-2) infected with WT, Δ*psaA*, or Δ*psaA /psaA*^+^ bacteria. Scale bar: 1 µm. (B) Formation of tubular structures, exocytotic vesicles, vacuolar membrane damage, and fimbrial-like structures identified in enlarged YCVs triggered by WT in human epithelial cells (HEp-2). Scale bar: 1 µm. (C) Secreted OMVs identified between the bacteria and the vacuolar membrane. Scale bar: 1 µm. (D) Added WT-OMVs induced vacuolar structures in human epithelial cells (HEp-2). Scale bar: 1 µm.

**Figure. S5:** Recruitment of Rab7 to the Psa fimbriae-triggered enlarged YCV. Representative images of human epithelial cells (HEp-2) infected with GFP-expressing WT, Δ*psaA*, or complemented Δ*psaA/psaA^+^* bacteria. Nuclei were stained with DAPI (blue), actin with TRITC-phalloidin (grey), and Rab7 was detected using a Cy5-conjugated antibody (red). The white box indicates the region of interest shown at higher magnification on the right. Images are representative of at least three independent biological replicates. Scale bar: 20 µm.

**Figure. S6:** Recruitment of LAMP1 to the Psa fimbriae-triggered enlarged YCV. Representative images of human epithelial cells (HEp-2) infected with GFP-expressing WT, Δ*psaA*, or complemented Δ*psaA/psaA^+^* bacteria. Nuclei were stained with DAPI (blue), actin with TRITC-phalloidin (grey), and LAMP1 was detected using a Cy5-conjugated antibody (red). The white box indicates the region of interest shown at higher magnification on the right. Images are representative of at least three independent biological replicates. Scale bar: 20 µm.

**Figure. S7:** Role of osmotic pressure and ion channel activities in the formation of Psa fimbriae-triggered enlarged YCVs. (A) Representative images of human epithelial cells (HEp-2) incubated with 0 or 200 mM sucrose and infected with mCherry-expressing WT for 24 h. Scale bar: 10 µM (left). YCV diameters were quantified by counting. Mean ± SD from 4 independent biological replicates is shown, with *p*-values determined using a Student’s *t*-test, p < 0.01 (**) (right). (B) Representative images of human epithelial cells (HEp-2) incubated with DMSO (control) or the v-ATPase inhibitor Bafilomycin A1 and infected with WT, incubated for 24 h from 3 independent biological replicates. Scale bar: 100 µm. (C) Representative images of human epithelial cells (HEp-2) incubated with H_2_O (control) or Chloroquine (CQ) and treated with WT-OMVs and incubated for 6 h p.i. Scale bar: 10 µM. (right) Means ± SD from 3 independent biological replicates are shown, with *p*-values determined using Two-way ANOVA with Sidak’s multiple-comparison test, p < 0.0001 (****) (right). (D) Representative images of human epithelial cells (HEp-2) incubated with DMSO (control) or the Ca^2+^ channel activator ML-SA5 and infected with WT and incubated for 24 h p.i. Scale bar: 100 µm. (E) Representative images of WT-infected human epithelial cells (HEp-2) treated with increasing concentrations of ML-SA5 (0.01–5 µM) or DMSO (control) and incubated for 24 h. Scale bar: 100 µm. Vacuolated cells were quantified by counting. Means ± SD from 3 independent biological replicates are shown, with *p*-values determined using Two-way ANOVA with Tukey’s multiple-comparison test, p < 0.0001 (****) (below). (F) Representative images of WT-OMVs-treated human epithelial cells (HEp-2) incubated with Ca^2+^ channel inhibitor MLSA5 for 24 h. Scale bar: 100 µm. Vacuolated cells were quantified by counting. Mean ± SD of 3 independent biological replicates is shown, with *p*-values determined using Two-way ANOVA with Tukey’s multiple-comparison test, p < 0.0001 (****) (below).

**Figure. S8:** Psa fimbriae promote intracellular replication. (A) Gating strategy used to quantify GFP dilution in *Yersinia* strains carrying pFCcGi as a proxy for intracellular bacterial replication. (B) Representative images of human macrophages (THP-1) infected with GFP-expressing WT, Δ*psaA,* or complemented Δ*psaA/psaA*^+^ harboring pFCcGi incubated for 1 h p.i. from 3 independent biological replicates; Scale bar: 20 µm. (C+D) Dilution of GFP-expressing WT, Δ*psaA,* or complemented Δ*psaA/psaA*^+^ harboring pFCcGi was determined by flow cytometry during growth in cell culture medium (C,D upper panel) or in parallel during infection of human HEp-2 epithelial cells (C, lower panel) or human macrophages (THP-1) (D, lower panel). Mean ± SD of 3 independent biological replicates is shown, with *p*-values determined using Two-way ANOVA with Tukey’s multiple-comparison test, p < 0.05 (*), p < 0.01 (**).

**Figure. S9:** Psa fimbriae enhances escape of *Yersinia* from the vacuole into the cytosol of macrophages. (A) Segmentation strategy applied to representative images of human macrophages (THP-1) infected with WT, Δ*psaA*, and complemented Δ*psaA/psaA^+^* bacteria harboring p4889 to quantify GFP and DsRed fluorescence in single bacteria associated with a macrophage. (B) Gating strategy applied to *Yersinia* strains carrying p4889 to analyze expression of the fluorescent proteins DsRed and GFP encoded by the plasmid. (C) Quantification of GFP-expressing WT, Δ*yscS*, ΔpYV, and Δ*cnfY* bacteria harboring p4889, which escaped the vacuole by fluorescence microscopy using CellProfiler^TM^. Mean ± SD of 3 independent biological replicates is shown, with *p*-values determined using Two-way ANOVA with Tukey’s multiple-comparisons test; p < 0.05 (*), p < 0.01 (**). (D) Representative images of human macrophages (THP-1) infected with WT, Δ*yscS*, ΔpYV, and Δ*cnfY* bacteria harboring p4889 and incubated for 16 h p.i. from 3 independent biological replicates; Scale bar: 20 µm. (E) Representative images of human epithelial cells (HEp-2) infected with WT, Δ*psaA*, and complemented Δ*psaA/psaA^+^* bacteria expressing a *yopE-gfp* reporter fusion and incubated for 4 h and 16 h p.i. from 3 independent biological replicates; Scale bar: 20 µm.

**Figure. S10:** Dual RNA-Seq analysis of *Yersinia*-infected human macrophages. (A) PCA plot representing the different sequencing samples: uninfected human macrophages (THP-1) at 4 and 16 h (Un 4h, Un 16h), WT-infected human macrophages (THP-1) at 4 and 16 h p.i. (WT 4h, WT 16h), and Δ*psaA*-infected human macrophages (THP-1) at 4 h and 16 h p.i. (Mut 4h, Mut 16h). (B) The graph represents the total number (all) and the number of down- and up-regulated bacterial genes (DEGs) that are significantly differentially expressed between WT and Δ*psaA* bacteria at the different time points p.i. (DESeq2, p value ≤ 0.05, log_2_FC ≥ 0). (C) The graph represents the total number (all) and the number of down- and up-regulated macrophage genes (DEGs) that are significantly differentially expressed between the uninfected, WT-infected, and Δ*psaA-*infected human macrophages (THP-1) at 4 h and 16 h p.i. The number of differentially expressed genes is given in the graph. (D) Relative expression of *Yersinia* genes *phoQ* and *fabZ,* given as fold-change relative to the WT-infected human macrophages (THP-1) at 4 h p.i. determined by qRT-PCR. Mean ± SD for 3 biological replicates, with *p*-values determined by Two-way ANOVA with Fisher’s LSD multiple-comparison test, p < 0.01 (**).

**Figure. S11:** Psa fimbriae modulate egress from host cells. (A) Upper panel: Schematic representation of the competition assay using WT (*gfp*^+^) and Δ*psaA* (*mCherry*^+^) or WT (*mCherry*^+^) and Δ*psaA* (*gfp*^+^) to infect human macrophages (THP-1). Lower panel: Quantification of the relative proportions of each strain among total bacteria from 3 independent experiments. Data are mean ± SD. (B) Upper panel: Schematic representation of the intracellular survival assay. Human macrophages (THP-1) were infected with WT, Δ*psaA*, or Δ*psaA*/*psaA*^+^ for 2, 16, or 24 h in the presence of gentamicin. Cells were lysed, and intracellular bacteria were enumerated by plating. Lower panel: Recovered intracellular bacteria at the indicated time points. Data represent the mean ± SD from 3 independent experiments. Statistical significance was determined by Two-way ANOVA with Tukey’s multiple-comparisons test, *p* < 0.05 (*). (C) Viability of infected human macrophages (THP-1) at 6 and 24 h p.i. Data represent the mean percentage of viable cells ± SD. Statistical significance was determined by Two-way ANOVA with Tukey’s multiple-comparisons test. (D) Upper panel: Representative image of the egress of WT or Δ*psaA* harboring p4889 monitored from infected human macrophages (THP-1) by live-cell imaging at about 16 h p.i., see also video S4A; lower panel: enlarged view of WT-infected macrophages at two different time points from the live-cell imaging video S4A. CellMask (plasma membrane), CellTrace (cytosol). Scale bar: 100 µm (E) The image sequence illustrates cell egress of mCherry-expressing WT, ΔpYV, Δ*yscS,* and Δ*psaA* bacteria from human macrophages (THP-1) starting 1.5 h up to approximately 28 h p.i. CellMask (grey), CellTrace (blue). The white box indicates the enlarged view shown on the right. White arrows indicate surface-bound bacterial aggregates. Scale bar: 100 µm.

