## Supplementary Figures S1-S11 for "A fimbria-promoted enlarged vacuolar niche enhances intracellular replication and modulates cell egress of *Yersinia*"

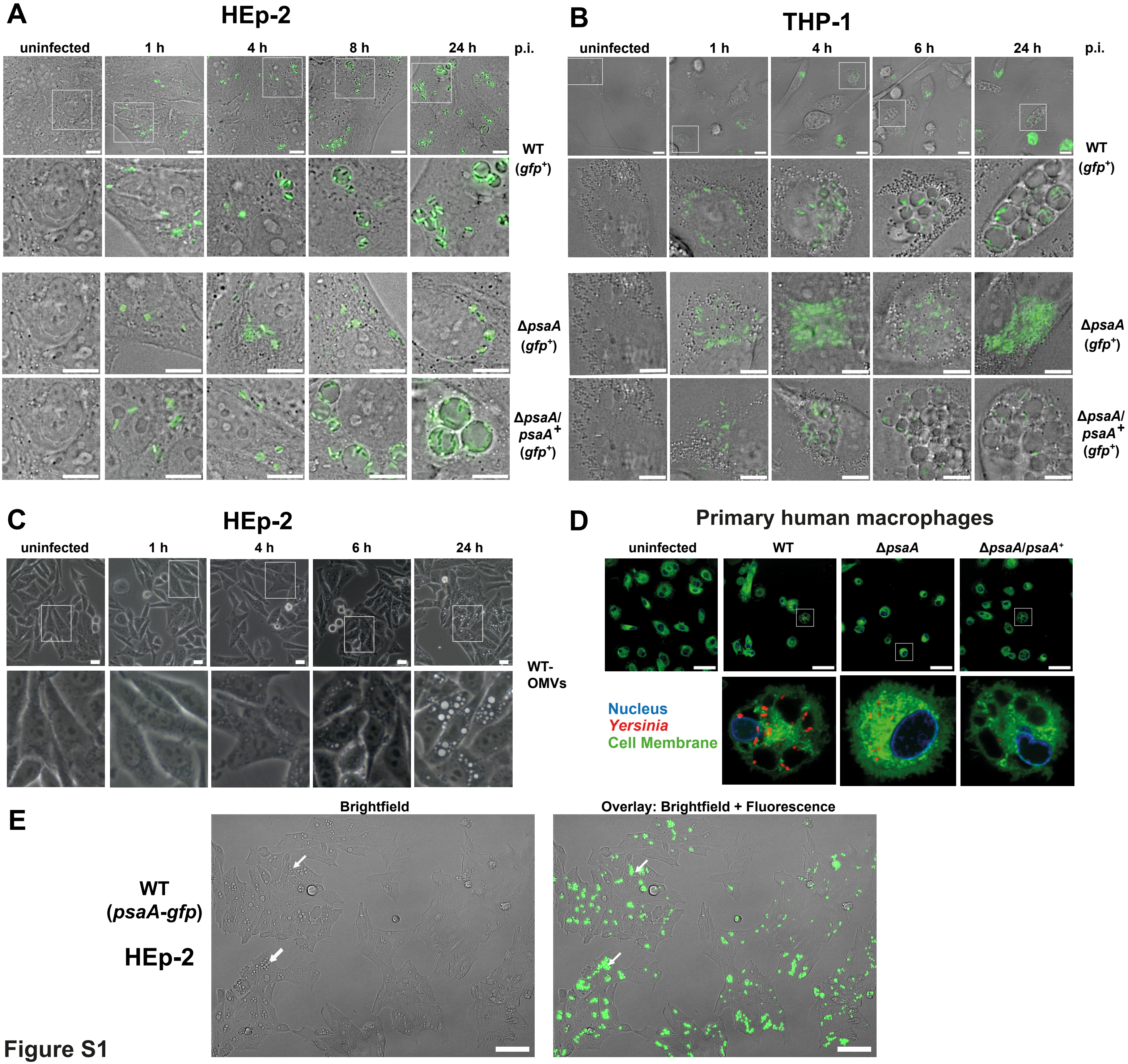

A
HEp-2
uninfected
1 h
4 h
8 h
24 h
p.i.
WT (*gfp*$^+$)
Δ*psaA* (*gfp*$^+$)
Δ*psaA*/*psaA*$^+$ (*gfp*$^+$)
B
THP-1
uninfected
1 h
4 h
6 h
24 h
p.i.
WT (*gfp*$^+$)
Δ*psaA* (*gfp*$^+$)
Δ*psaA*/*psaA*$^+$ (*gfp*$^+$)
C
HEp-2
uninfected
1 h
4 h
6 h
24 h
WT-OMVs
D
Primary human macrophages
uninfected
WT
Δ*psaA*
Δ*psaA*/*psaA*$^+$
Nucleus
*Yersinia*
Cell Membrane
E
Brightfield
Overlay: Brightfield + Fluorescence
WT (*psaA-gfp*)
HEp-2


**Figure S1**

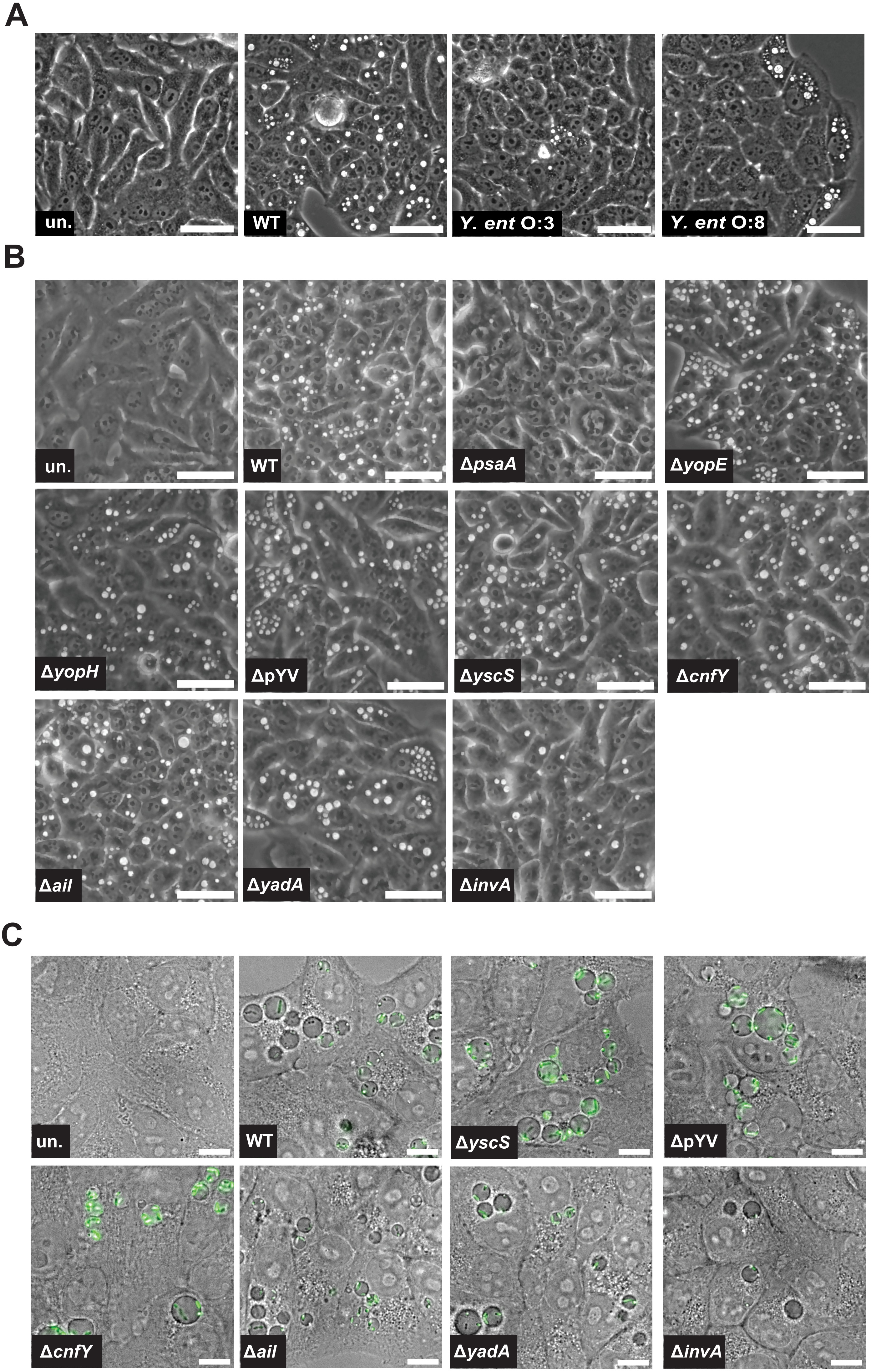


A
un.
WT
Y. ent O:3
Y. ent O:8
B
un.
WT
ΔpsaA
ΔyopE
ΔyopH
ΔpYV
ΔyscS
ΔcnfY
Δail
ΔyadA
ΔinvA
C
un.
WT
ΔyscS
ΔpYV
ΔcnfY
Δail
ΔyadA
ΔinvA


**Figure S2**

**A**

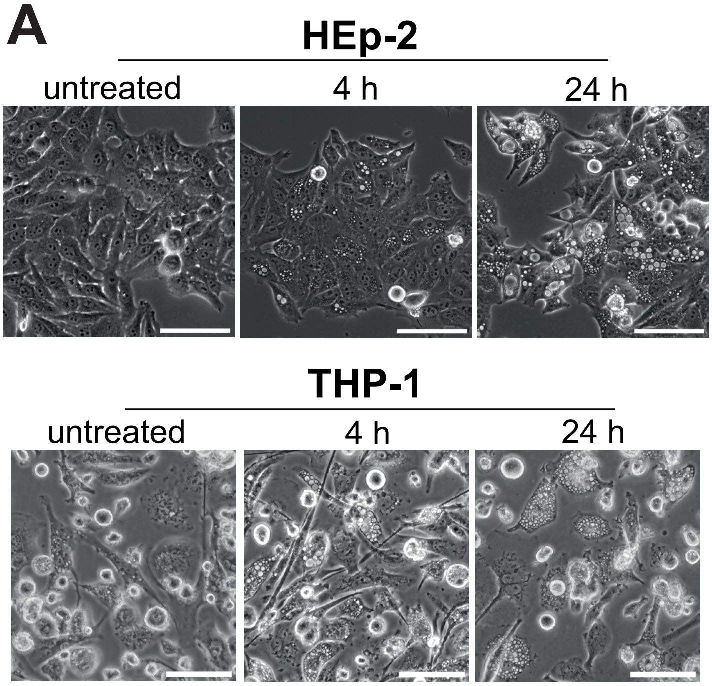


**B**

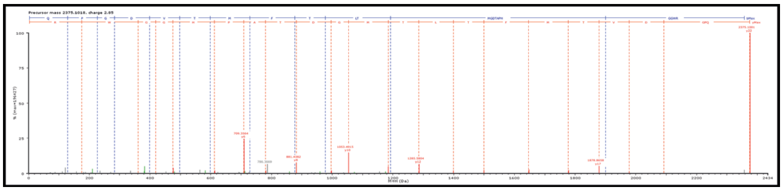


| Accession | Entry | Description | mW (Da) | pI (pH) | PLGS Score | Peptides | Theoretical Peptides | Coverage (%) | Precursor RMS Mass Error (ppm) |
|---|---|---|---|---|---|---|---|---|---|
| B1JS09 | PSAA_YERPY | pH 6 antigen OS=*Yersinia pseudotuberculosis* serotype O:3 | 17221 | 5,8359 | 20710,47 | 33 | 13 | 97,4684 | 3,8254 |

| Precursor MH+ (Da) | z | Peak mW | Peptide MH+ (Da) | MH+ Error (Da) | MH+ Error (ppm) | Score | Start | End | Sequence |
|---|---|---|---|---|---|---|---|---|---|
| 4506,114 | 4,59 | 4506,114 | 4506,103 | 0,0109 | 2,4103 | 9,6666 | 43 | 84 | (K)QGNTFHVDFAPNTGEIFAGKQPGDVTMFTLTMGDTAPHGGWR(L) |
| 4538,1045 | 4,76 | 4538,1045 | 4538,093 | 0,0116 | 2,5478 | 9,5441 | 43 | 84 | (K)QGNTFHVDFAPNTGEIFAGKQPGDVTMFTLTMGDTAPHGGWR(L) |
| 4522,106 | 4,6 | 4522,106 | 4522,0977 | 0,0079 | 1,738 | 9,3588 | 43 | 84 | (K)QGNTFHVDFAPNTGEIFAGKQPGDVTMFTLTMGDTAPHGGWR(L) |
| 4522,1064 | 4,43 | 4522,1064 | 4522,0977 | 0,0087 | 1,9278 | 9,3532 | 43 | 84 | (K)QGNTFHVDFAPNTGEIFAGKQPGDVTMFTLTMGDTAPHGGWR(L) |
| 2150,0398 | 2,9 | 2150,0398 | 2150,03 | 0,0097 | 4,5217 | 9,1999 | 43 | 62 | (K)QGNTFHVDFAPNTGEIFAGK(Q) |
| 2375,1018 | 2,85 | 2375,1018 | 2375,0908 | 0,011 | 4,6524 | 8,9461 | 63 | 84 | (K)QPGDVTMFTLTMGDTAPHGGWR(L) |

```
        10         20         30         40         50
MKMKCFAKNA LAVTTLMIAA CGMANASTVI NSKDVSGEVT VKQGNTFHVD
        60         70         80         90        100
FAPNTGEIFA GKQPGDVTMF TLTMGDTAPH GGWRLIPTGD SKGGYMISAD
       110        120        130        140        150
GDYVGLYSYM MSWVGIDNNW YINDDSPKDI KDHLYVKAGT VLKPTTYKFT

GRVEEYVF
```

**C**

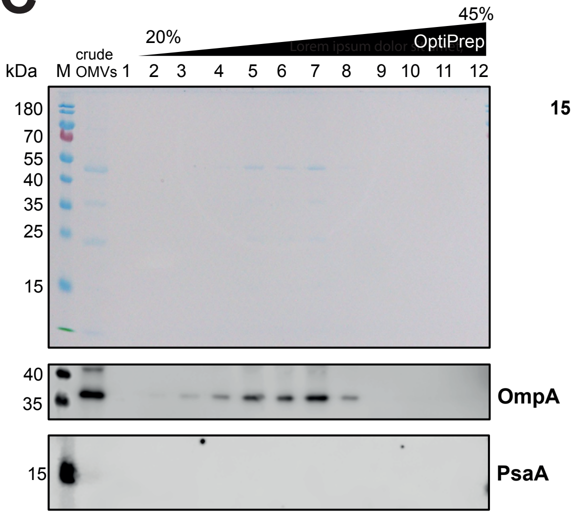


**D**

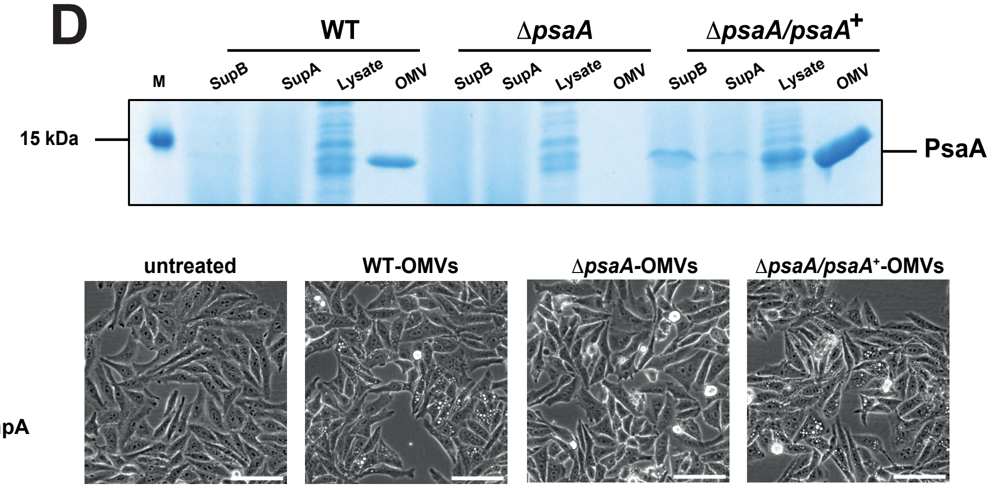


**E**

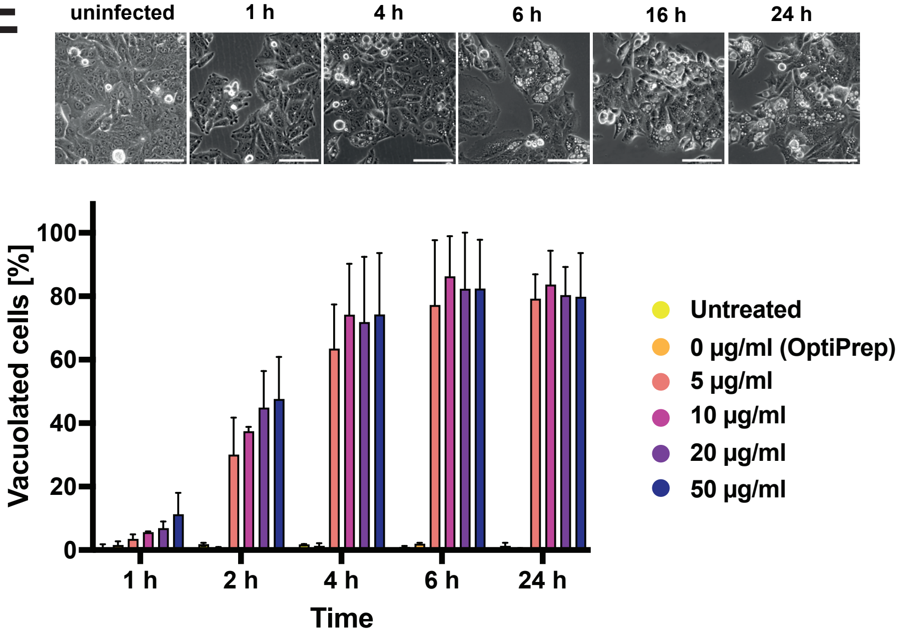


**F**

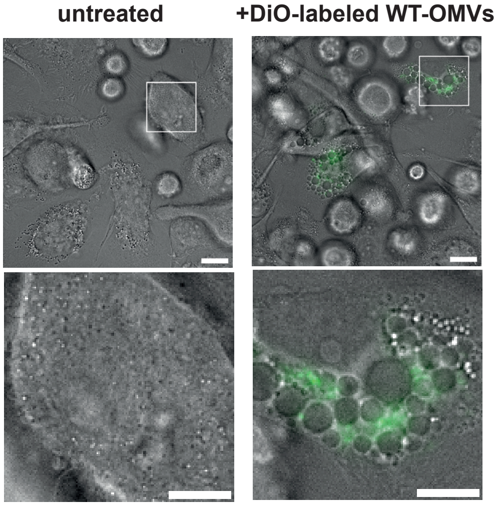


**Figure S3**

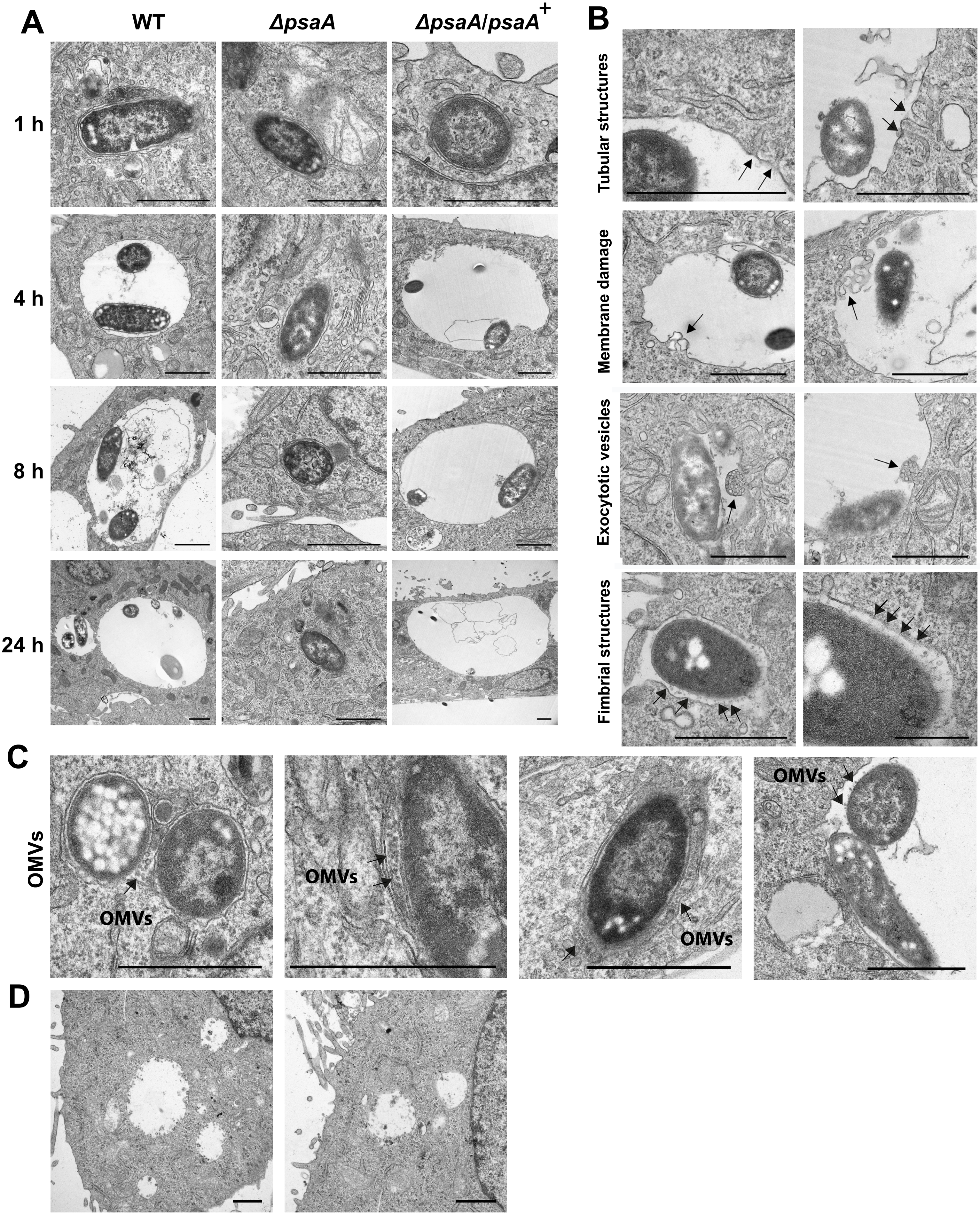


A
WT
ΔpsaA
ΔpsaA/psaA+
1 h
4 h
8 h
24 h
B
Tubular structures
Membrane damage
Exocytotic vesicles
Fimbrial structures
C
OMVs
OMVs
OMVs
OMVs
OMVs
D


Figure S4

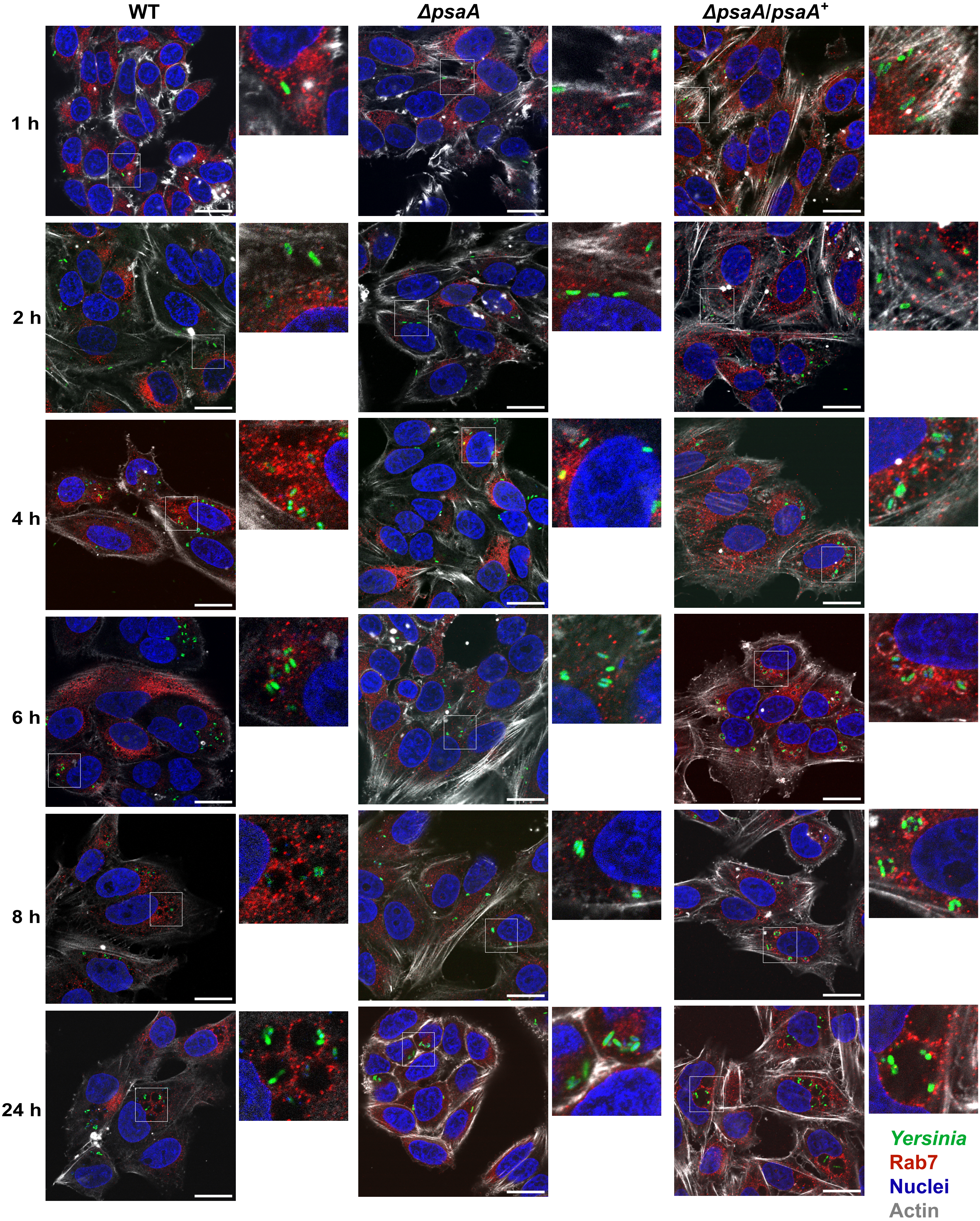

WT
*ΔpsaA*
*ΔpsaA*/*psaA*$^{+}$
1 h
2 h
4 h
6 h
8 h
24 h
*Yersinia*
Rab7
Nuclei
Actin


**Figure S5**

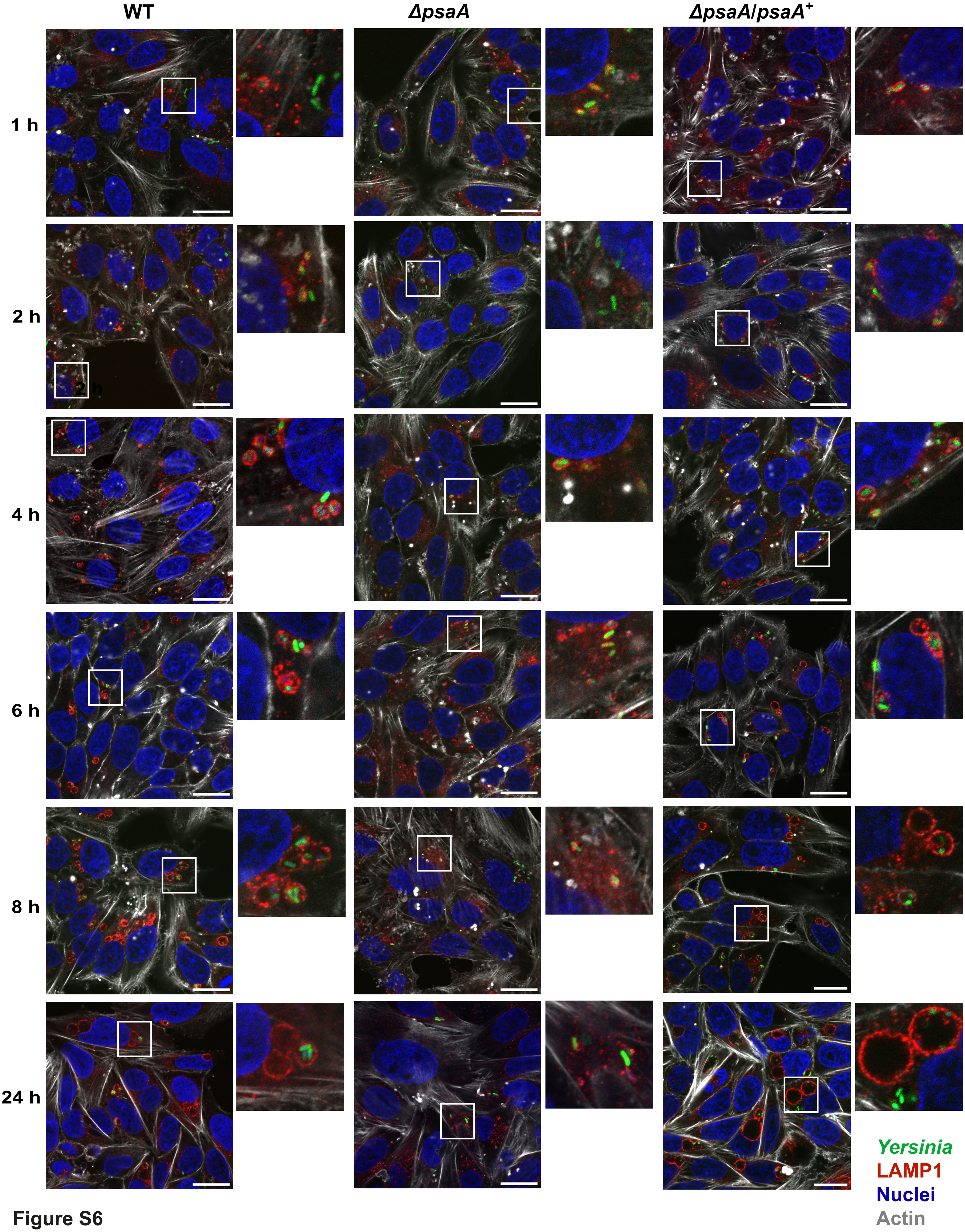

WT
*ΔpsaA*
*ΔpsaA*/*psaA*$^{+}$
1 h
2 h
2 h
4 h
6 h
8 h
24 h
*Yersinia*
LAMP1
Nuclei
Actin


Figure S6

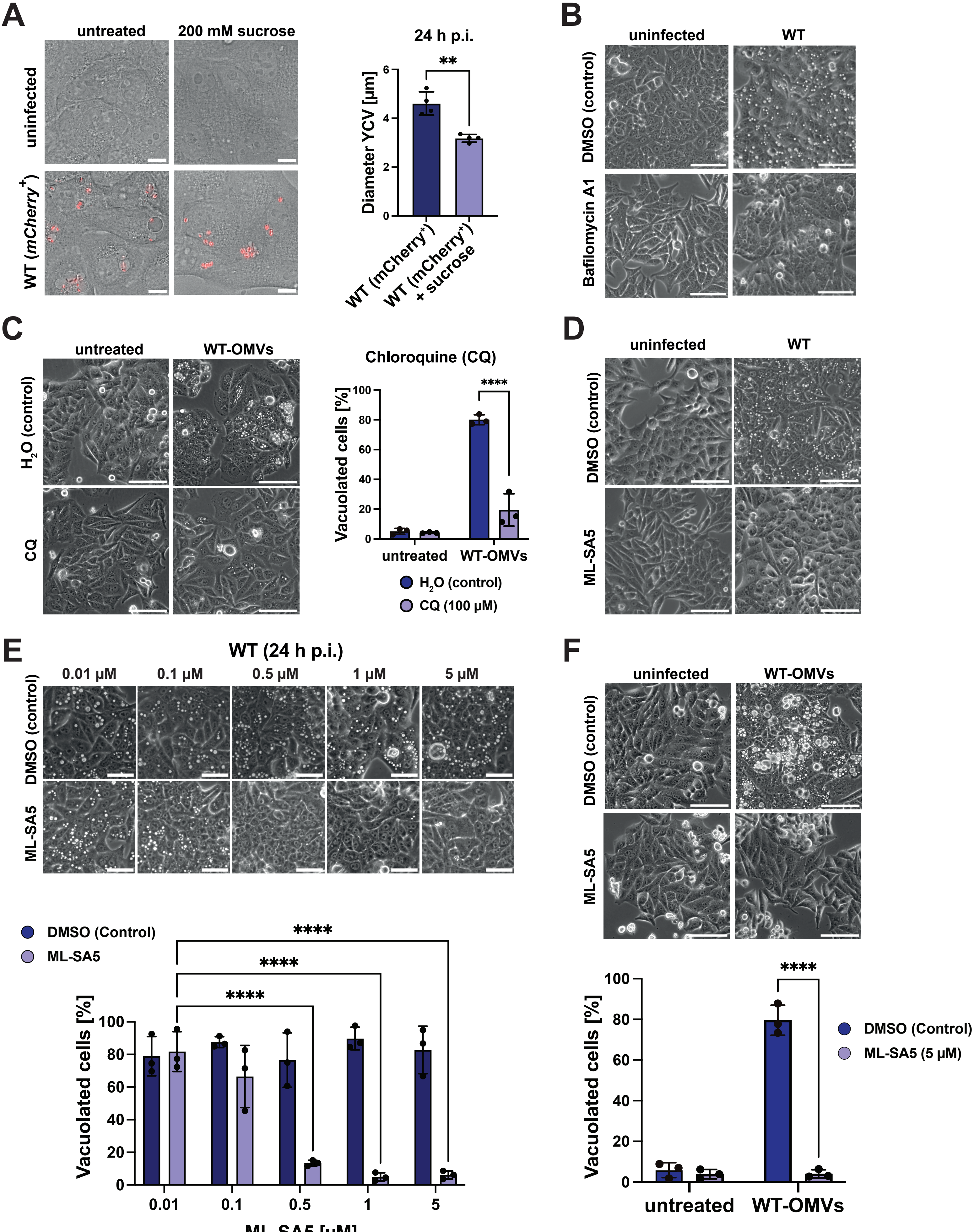

A
untreated
200 mM sucrose
uninfected
WT (*mCherry*$^+$)
24 h p.i.
**
Diameter YCV [µm]
0
2
4
6
WT (mCherry$^+$)
WT (mCherry$^+$) + sucrose
B
uninfected
WT
DMSO (control)
Bafilomycin A1
C
untreated
WT-OMVs
$H_2O$ (control)
CQ
Chloroquine (CQ)
****
Vacuolated cells [%]
0
20
40
60
80
100
untreated
WT-OMVs
$H_2O$ (control)
CQ (100 µM)
D
uninfected
WT
DMSO (control)
ML-SA5
E
WT (24 h p.i.)
0.01 µM
0.1 µM
0.5 µM
1 µM
5 µM
DMSO (control)
ML-SA5
DMSO (Control)
ML-SA5
****
****
****
Vacuolated cells [%]
0
20
40
60
80
100
0.01
0.1
0.5
1
5
ML-SA5 [µM]
F
uninfected
WT-OMVs
DMSO (control)
ML-SA5
****
Vacuolated cells [%]
0
20
40
60
80
100
untreated
WT-OMVs
DMSO (Control)
ML-SA5 (5 µM)


Figure S7

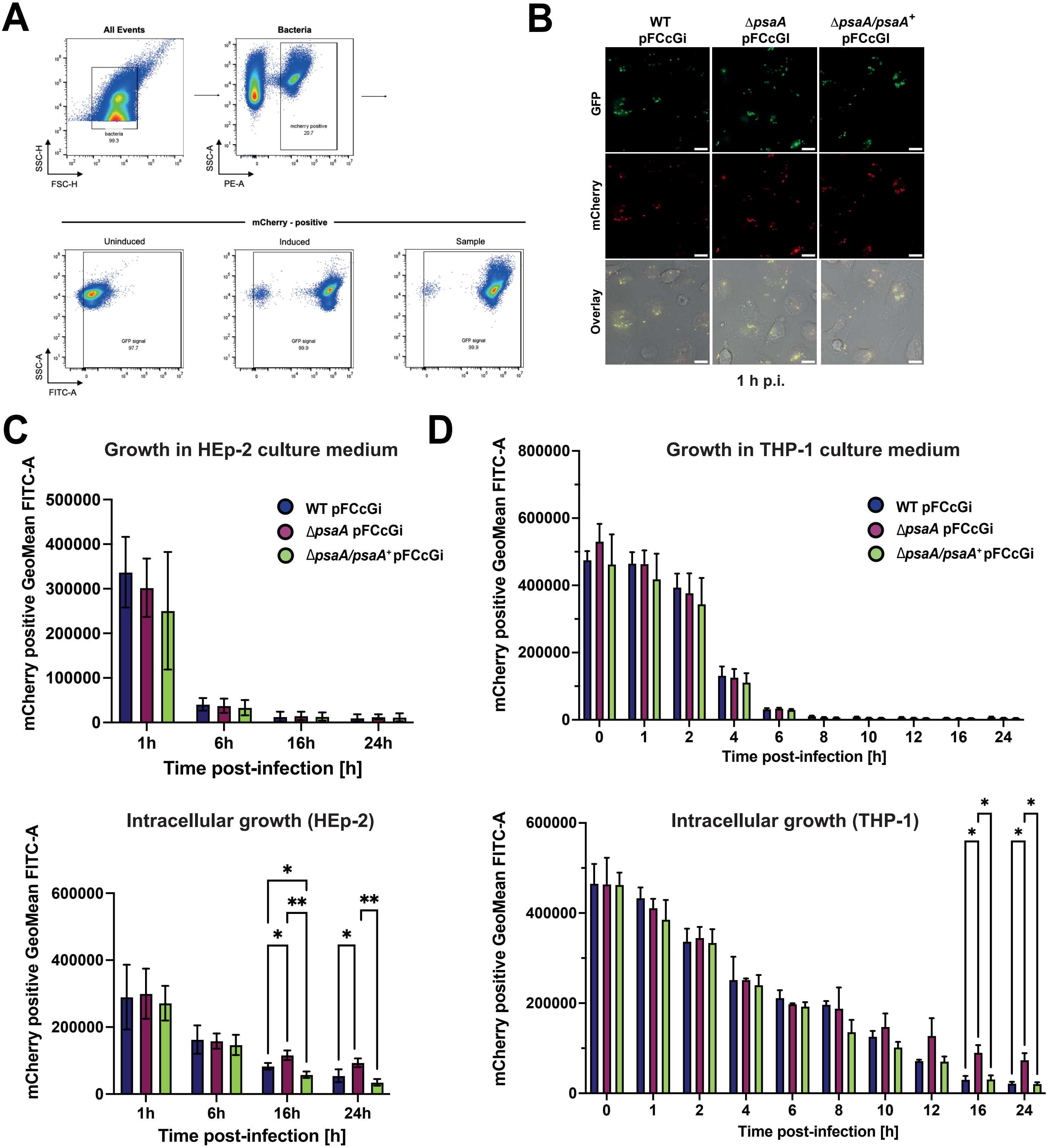


A
All Events
SSC-H
FSC-H
bacteria
99.3
Bacteria
SSC-A
PE-A
mcherry positive
20.7
mCherry - positive
Uninduced
GFP signal
97.7
Induced
GFP signal
99.9
Sample
GFP signal
99.9
SSC-A
FITC-A
B
WT pFCcGi
Δ*psaA* pFCcGI
Δ*psaA/psaA*$^+$ pFCcGI
GFP
mCherry
Overlay
1 h p.i.
C
Growth in HEp-2 culture medium
mCherry positive GeoMean FITC-A
500000
400000
300000
200000
100000
0
WT pFCcGi
Δ*psaA* pFCcGi
Δ*psaA/psaA*$^+$ pFCcGi
1h
6h
16h
24h
Time post-infection [h]
Intracellular growth (HEp-2)
mCherry positive GeoMean FITC-A
600000
400000
200000
0
*
**
*
*
**
1h
6h
16h
24h
Time post-infection [h]
D
Growth in THP-1 culture medium
mCherry positive GeoMean FITC-A
800000
600000
400000
200000
0
WT pFCcGi
Δ*psaA* pFCcGi
Δ*psaA/psaA*$^+$ pFCcGi
0
1
2
4
6
8
10
12
16
24
Time post-infection [h]
Intracellular growth (THP-1)
mCherry positive GeoMean FITC-A
600000
400000
200000
0
*
*
*
*
0
1
2
4
6
8
10
12
16
24
Time post-infection [h]


**Figure S8**

# A

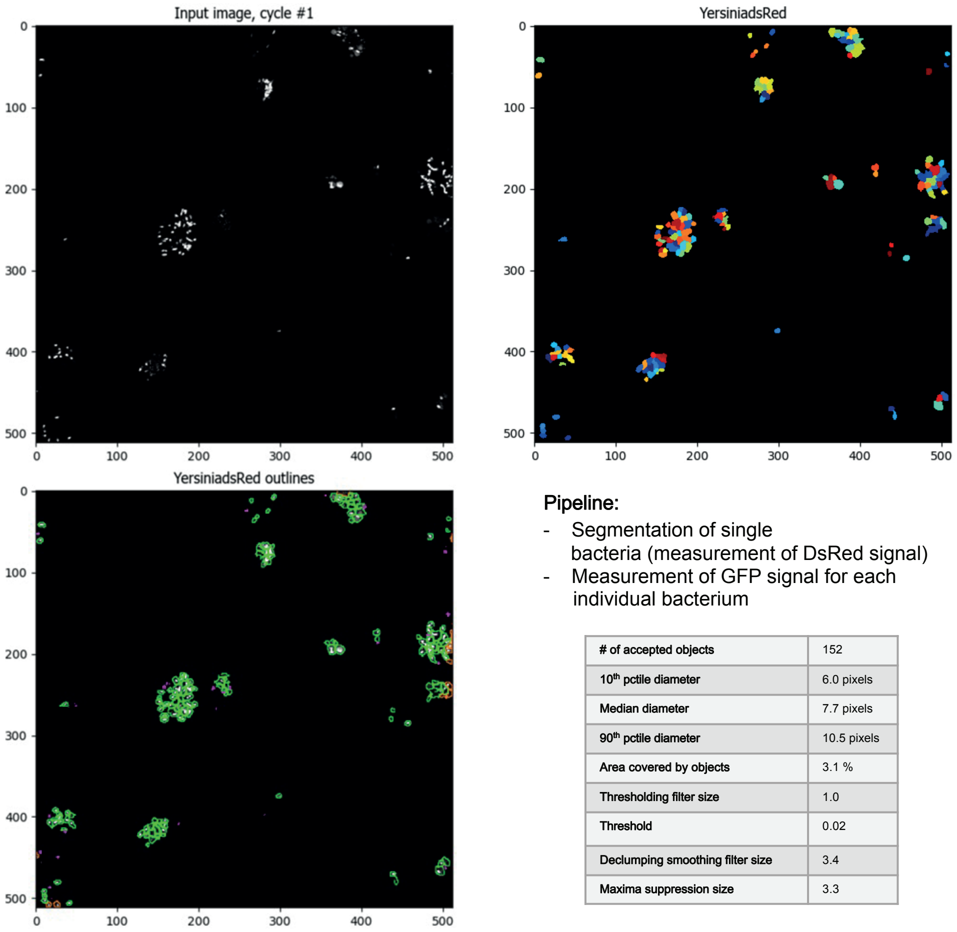


Pipeline:

- Segmentation of single bacteria (measurement of DsRed signal)
- Measurement of GFP signal for each individual bacterium

| | |
|---|---|
| **# of accepted objects** | 152 |
| **$10^{th}$ pctile diameter** | 6.0 pixels |
| **Median diameter** | 7.7 pixels |
| **$90^{th}$ pctile diameter** | 10.5 pixels |
| **Area covered by objects** | 3.1 % |
| **Thresholding filter size** | 1.0 |
| **Threshold** | 0.02 |
| **Declumping smoothing filter size** | 3.4 |
| **Maxima suppression size** | 3.3 |

# B

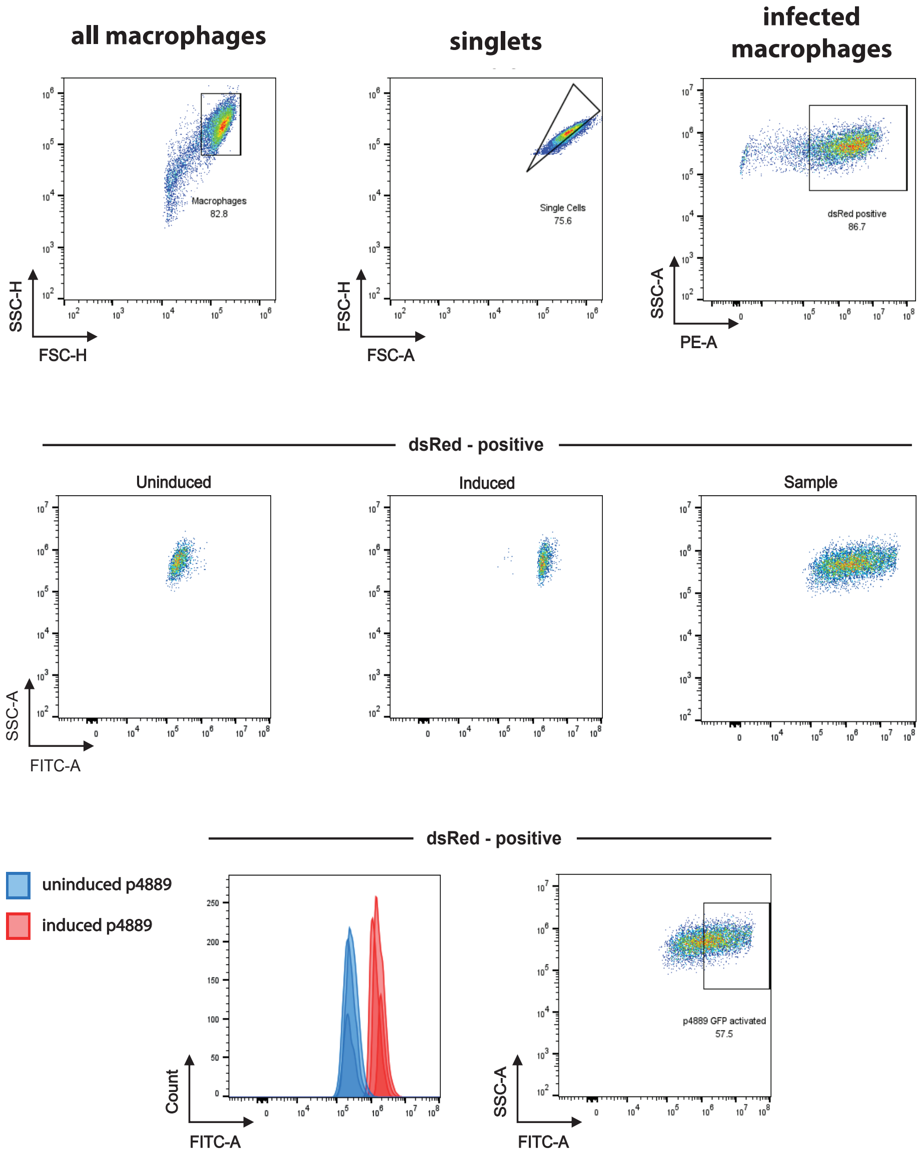


# C

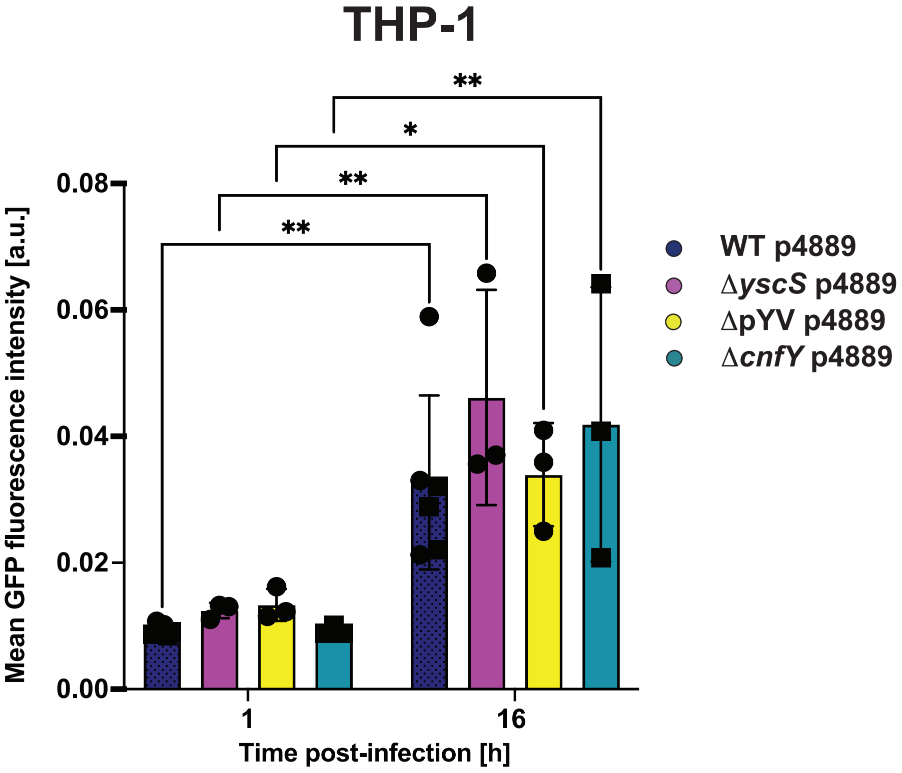


# D

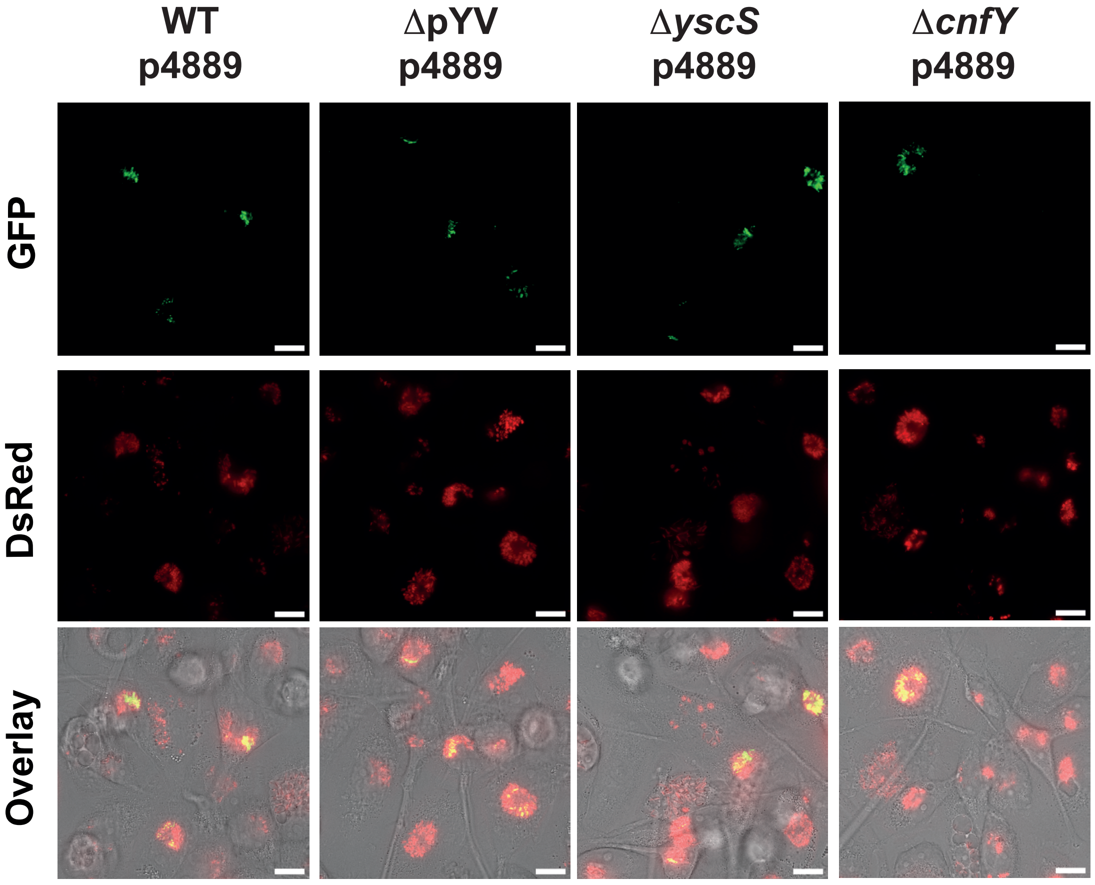


# E

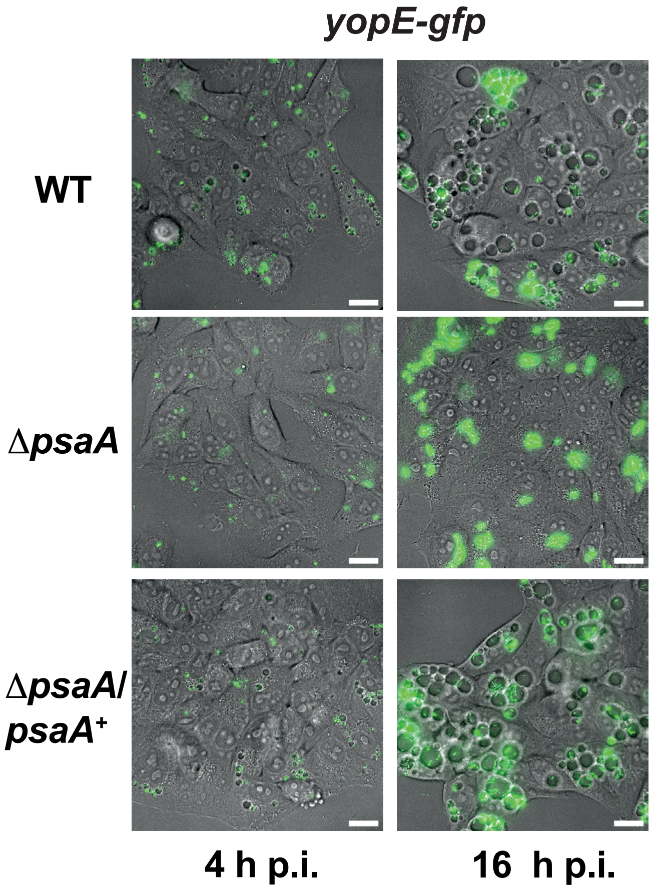


**Figure S9**

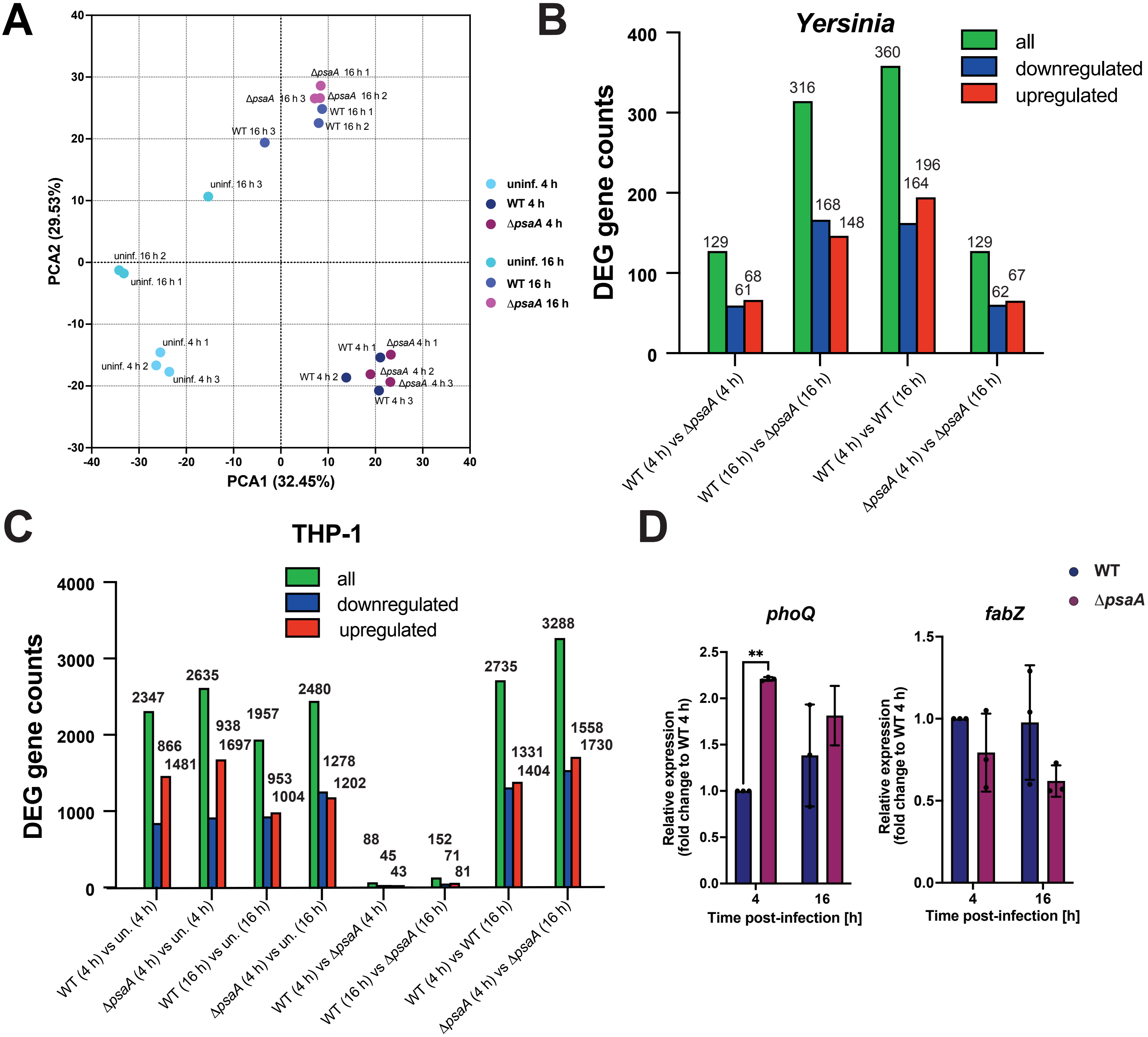

A
PCA2 (29.53%)
PCA1 (32.45%)
40
30
20
10
0
-10
-20
-30
-40
-30
-20
-10
0
10
20
30
40
Δ*psaA* 16 h 1
Δ*psaA* 16 h 2
Δ*psaA* 16 h 3
WT 16 h 1
WT 16 h 2
WT 16 h 3
uninf. 16 h 3
uninf. 16 h 2
uninf. 16 h 1
uninf. 4 h 1
uninf. 4 h 2
uninf. 4 h 3
WT 4 h 1
Δ*psaA* 4 h 1
WT 4 h 2
Δ*psaA* 4 h 2
Δ*psaA* 4 h 3
WT 4 h 3
uninf. 4 h
WT 4 h
Δ*psaA* 4 h
uninf. 16 h
WT 16 h
Δ*psaA* 16 h
B
*Yersinia*
all
downregulated
upregulated
DEG gene counts
400
300
200
100
0
129
61
68
316
168
148
360
164
196
129
62
67
WT (4 h) vs Δ*psaA* (4 h)
WT (16 h) vs Δ*psaA* (16 h)
WT (4 h) vs WT (16 h)
Δ*psaA* (4 h) vs Δ*psaA* (16 h)
C
THP-1
all
downregulated
upregulated
DEG gene counts
4000
3000
2000
1000
0
2347
866
1481
2635
938
1697
1957
953
1004
2480
1278
1202
88
45
43
152
71
81
2735
1331
1404
3288
1558
1730
WT (4 h) vs un. (4 h)
Δ*psaA* (4 h) vs un. (4 h)
WT (16 h) vs un. (16 h)
Δ*psaA* (4 h) vs un. (16 h)
WT (4 h) vs Δ*psaA* (4 h)
WT (16 h) vs Δ*psaA* (16 h)
WT (4 h) vs WT (16 h)
Δ*psaA* (4 h) vs Δ*psaA* (16 h)
D
WT
Δ*psaA*
*phoQ*
Relative expression (fold change to WT 4 h)
2.5
2.0
1.5
1.0
0.5
0.0
**
4
16
Time post-infection [h]
*fabZ*
Relative expression (fold change to WT 4 h)
1.5
1.0
0.5
0.0
4
16
Time post-infection [h]


**Figure S10**

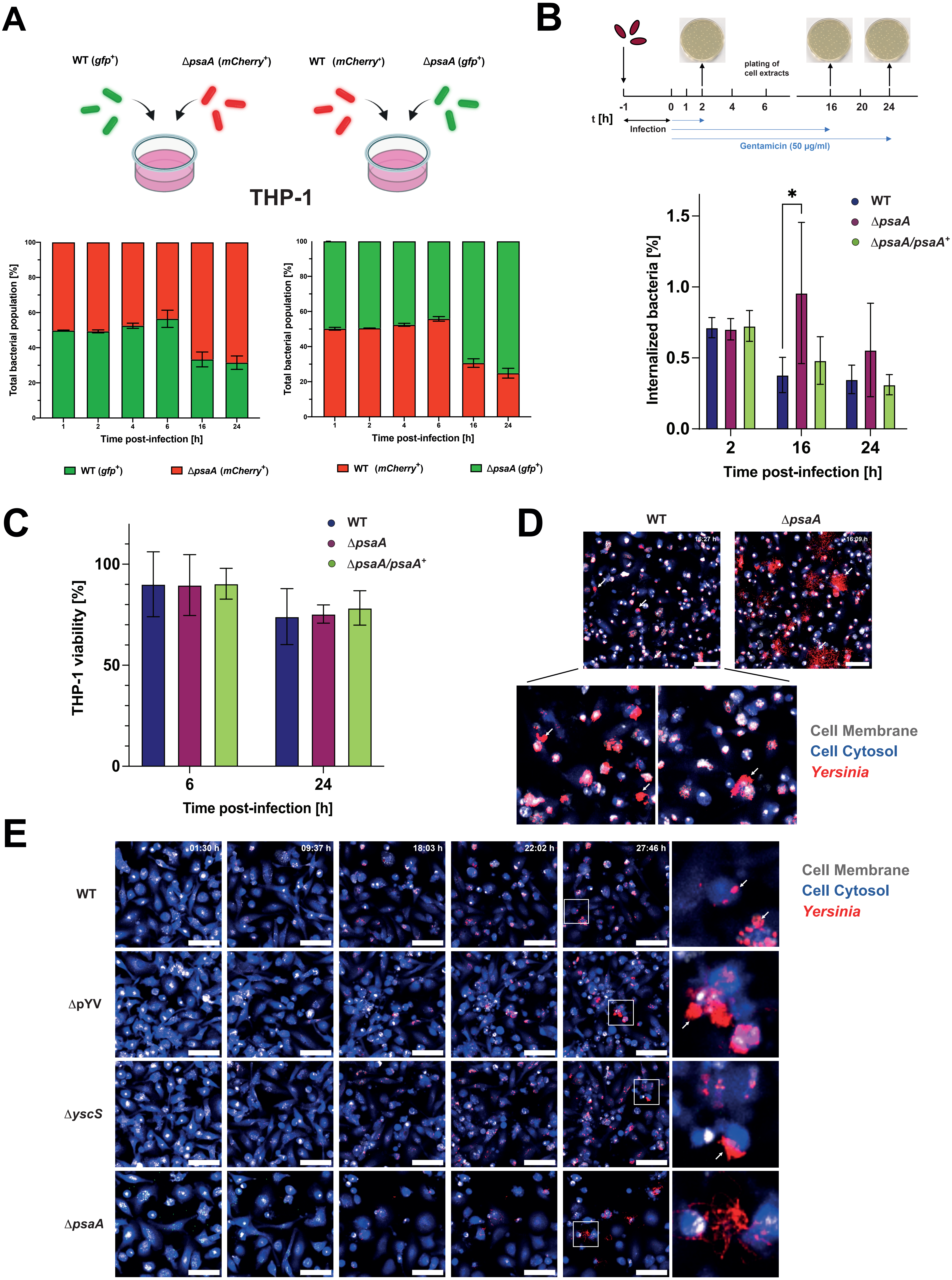

A
WT ($gfp^+$)
Δ*psaA* ($mCherry^+$)
WT ($mCherry^+$)
Δ*psaA* ($gfp^+$)
THP-1
Total bacterial population [%]
100
80
60
40
20
0
1 2 4 6 16 24
Time post-infection [h]
WT ($gfp^+$)
Δ*psaA* ($mCherry^+$)
Total bacterial population [%]
100
80
60
40
20
0
1 2 4 6 16 24
Time post-infection [h]
WT ($mCherry^+$)
Δ*psaA* ($gfp^+$)
B
plating of cell extracts
t [h]
-1 0 1 2 4 6 16 20 24
Infection
Gentamicin (50 µg/ml)
Internalized bacteria [%]
1.5
1.0
0.5
0.0
*
2 16 24
Time post-infection [h]
WT
Δ*psaA*
Δ*psaA*/$psaA^+$
C
THP-1 viability [%]
100
50
0
6 24
Time post-infection [h]
WT
Δ*psaA*
Δ*psaA*/$psaA^+$
D
WT
16:27 h
Δ*psaA*
16:09 h
Cell Membrane
Cell Cytosol
*Yersinia*
E
01:30 h
09:37 h
18:03 h
22:02 h
27:46 h
WT
ΔpYV
Δ*yscS*
Δ*psaA*
Cell Membrane
Cell Cytosol
*Yersinia*


**Figure S11**
